# INSIHGT+: a chemical toolbox for deep volumetric histochemistry with physics-driven design

**DOI:** 10.64898/2026.12.20.775584

**Authors:** Lichun Zhang, Ben Tin Yan Wong, Brian Pak Shing Pang, Chen Huang, Joshua Jing Xi Li, Hei Ming Lai

**Affiliations:** Illumos Limited, Hong Kong Science and Technology Park, Shatin, Hong Kong SAR, China; Department of Chemical Pathology, Faculty of Medicine, The Chinese University of Hong Kong, Shatin, Hong Kong SAR, China; Li Ka Shing Institute of Health Sciences, Faculty of Medicine, The Chinese University of Hong Kong, Shatin, Hong Kong SAR, China; Department of Pathology, LKS Faculty of Medicine, The University of Hong Kong, Pok Fu Lam, Hong Kong SAR, China

## Abstract

Non-destructive tissue optical sectioning requires deep, uniform molecular probe and light penetration within a reasonable timeframe while preserving tissue biomolecules. To address the challenges of working with three-dimensional (3D) biological samples non-destructively, we analyzed the physical framework underlying molecular and light transport phenomena, and derived a set of chemical and biochemical solutions with quantitative validation. These include fast, deep, uniform penetration staining of extremely densely expressed antigens, glycosylations, and nucleic acids; a strategy for same-species multiplexed 3D immunostaining using off-the-shelf primary antibodies; DNA- and RNA-preserving tissue decolorization; and a supramolecular active dehydration and deionization approach for robust human tissue clearing in challenging mucin-rich cases. Our study provides a rationally designed toolbox for reliable 3D histology applicable across organoids, whole animal organs, and human tissues, while easily adaptable to other protocols as modules to address specific challenging cases.

## Introduction

Modern biological research increasingly relies on large-scale, high-dimensional datasets to uncover hidden regularities in complex biological systems. Recent advances in tissue clearing and deep labeling have enabled unprecedented throughput in three-dimensional (3D) volumetric imaging of intact tissues^1–4^, while parallel developments in organoid and spheroid culture have broadened the scope of *in situ* perturbative studies^5,6^. Integrating *in vivo* and *in situ* imaging data within a unified 3D structural–molecular framework that is reproducible, high-throughput, and broadly accessible is therefore a central methodological goal for the field.

Tissue clearing replaces physical sectioning with optical sectioning, enabling non-destructive, time- and labor-efficient handling of many specimens in parallel. Whole-specimen imaging further offers an unbiased view of biological systems that 2D histology cannot provide^7^. The methodology has matured significantly over the past decade, with multiple methods developed to improve optical tissue clearing^8–12^ and deep staining^13^. Notably, most methods are modular, and it is common to combine different protocols to suit the requirements of specific tissue types, properties or project needs^2,14,15^. Thus, a more diverse toolbox will broaden the overall applicability of 3D tissue sample processing, especially by filling gaps where one method may fall short in certain scenarios. Ideally, these modules, designed to solve a specific problem, will not require specialized equipment to adopt and will remain highly compatible with existing ones. A chemical approach to tissues is especially appealing because it requires only purchasing reagents, with no upfront installation costs or complex transport logistics, and if necessary, protocols can be augmented by combining them with other physical methods, such as electrophoresis^16,17^ and tissue elastic deformation^18,19^.

We identified several scenarios where sample preparation for 3D histology is suboptimal, such as inadequate probe penetration, same-species multiplexing, excessively long incubation times, tissue biomolecule destruction during decolorization, and suboptimal tissue clearing for high-quality imaging. Guided by the physics of macromolecular^13^ and light transport^20,21,22^ in biological media, we designed a range of previously unreported chemical approaches to address these problems and present the findings to the community for reference, serving not only as an adaptable toolbox but also inspiring further directions in technology development.

We incorporate these new chemical tools into our recently reported INSIHGT method^23^ for in situ host-guest chemistry for three-dimensional histology. INSIHGT uses dodecahydro-*closo*-dodecaborate ([B_12_H_12_]^2-^) as a weakly coordinating superchaotrope to universally inhibit protein–protein interactions in complex tissue environments^23,24^, allowing antibodies to first distribute freely throughout the tissue matrix. After that, the tissue is incubated in a solution containing 2-hydroxypropyl-γ-cyclodextrin (2HPγCD), which specifically complexes [B_12_H_12_]^2-^ and reinstates system-wide antibody-antigen interactions, achieving deep, uniform immunostaining throughout the intact tissue volume (**Fig 1a-c**). The boron cluster-cyclodextrin chemistry of INSIHGT has been shown to be broadly compatible with diverse human and mouse tissue types and >300 off-the-shelf antibodies^24^. In this study, we introduce multiple additions to the protocol that specifically address the limitations of INSIHGT that are also commonly reported with other methods. Specifically, densely expressed antigens and targets still remain difficult to achieve millimeter- or even centimeter-scale penetration in reasonable timeframes, if at all. We also developed RNA- and DNA-preserving tissue decolorization strategies that efficiently clear highly pigmented tissues for intact 3D imaging, with compatibility with downstream molecular diagnostics. Finally, we devised a supramolecular approach to active tissue dehydration for more robust clearing in highly mucinous tissues that are known to be challenging in solvent-based tissue clearing (**Fig 1d**). Although we illustrate our development mostly with INSIHGT, the novel concepts presented can be adapted to other protocols. Our approach introduces new chemical paradigms for tissue clearing and offers a systematic, first-principles approach to engineering tissue clearing for scalable, broader applications.

**Figure 1.**
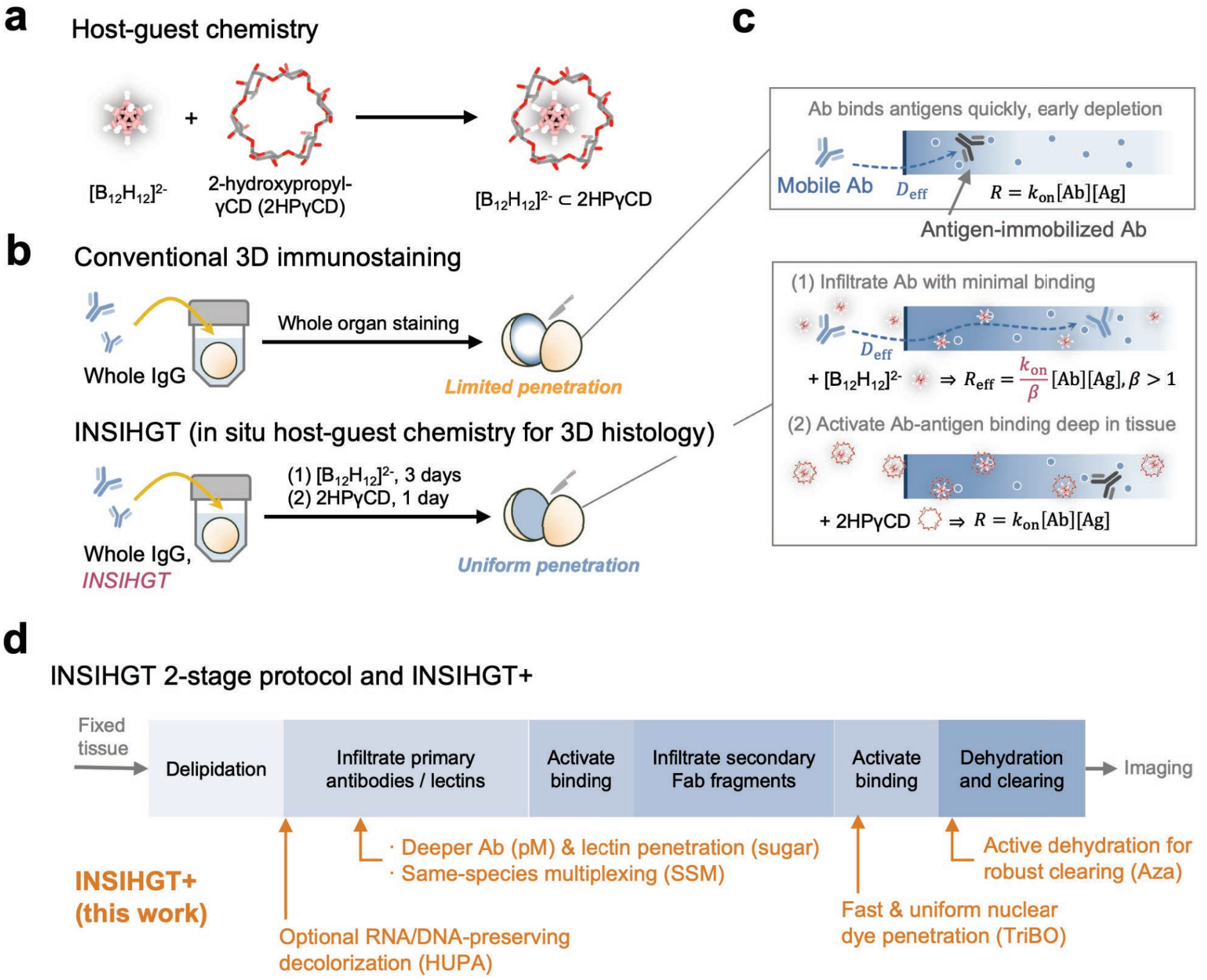
INSIHGT chemistry principle and INSIHGT+ modules overview. **a.** Principle of in situ host-guest chemistry for three-dimensional histology (INSIHGT). INSIHGT leverages the highly bioorthogonal host-guest complexation reaction between the [B_12_H_12_]^2-^ ion and 2HPγCD (upper reaction schematic). **b.** Conventional 3D immunostaining can produce a brightly stained rim because antibodies preferentially react with antigens near the tissue surface (upper schematic). INSIHGT leverages the weakly coordinating, superchaotropic properties of [B_12_H_12_]^2-^ to globally inhibit protein-protein interactions, thereby distributing antibodies uniformly throughout the tissue volume. Subsequently, adding 2HPγCD solution complexes [B_12_H_12_]^2-^, reinstating antibody-antigen interactions globally. **c**. Mechanistically, antibodies (Ab) with an effective diffusivity *D*_eff_ react with fixed antigens (Ag) with fast kinetics (large *k*_on_). The weakly coordinating superchaotrope significantly reduces antibody-antigen reaction kinetics (by a presumed factor β > 1), allowing antibodies to remain mobile and infiltrate deeper into the tissue before adding 2HPγCD, which complexes and negates the effects of [B_12_H_12_]^2-^ and reinstates global antibody-antigen binding. The *k*_off_ component has been omitted in this figure for clarity, for the full equation please see main text. **d**. Schematic of INSIHGT 2-stage protocol in relation to the new technological modules (named HUPA, pM, sugar, SSM, TriBO, and Aza, as explained subsequently) developed in this study. The result is a suite of methods named INSIHGT+[module]. All modules can be added optionally to address specific tissue preparation challenges.

## Results

### Antibody blocking enhances penetration depth and uniformity

Although INSIHGT performed well in providing 2-3x deeper penetration for most antibodies, in some cases, especially with densely expressed antigens, the penetration can remain extremely limited, independent of tissue size. This is described by the reaction-diffusion model^13,23,25^. The limits of INSIHGT in achieving further 3D immunostaining penetration point to the need for an orthogonal strategy to modulate antibody transport phenomena in tissue matrices.

Consider the diffusive transport of a probe molecule deep into the tissue in the absence of external force fields. The local concentration of the probe at any given time and space *c*(*x*,*t*) can be described by the diffusion model within a porous matrix,

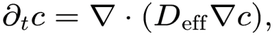

where the effective diffusivity *D*_eff_ = *αD*_sol_ with *α ≤* 1 accounts for the reduced diffusivity in tissue compared to that in free solution, *D*_sol_. The discount factor α has two components: limited porosity imposes spatial restrictions on diffusive transport paths, whereas the probe’s stickiness to non-saturable tissue components, due to multiple non-specific interactions, reduces the probe’s temporal availability as a mobile species. Hence, permeabilization efforts open more spatial channels for probe transport, while blocking agents, certain salts, and chaotropes open more temporal windows for probe transport.

In addition, in the presence of fixed, saturable binding targets (such as antigens for antibodies), we must account for the consumptive probe-target binding reaction, denoted by the term *R* = *k*_on_[probe][target] − *k*_off_[probe-target complex]. Combined, we obtain the diffusion-reaction model, written as

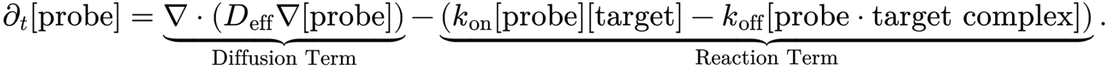

For immunostaining, measured antibody-antigen binding rate constants are on the scale of *k*_on_ ∼ 10^3^-10^6^ M^-1^ s^-1^ and *k*_off_ ∼ 10^-3^-10^-6^ s^-1^ ^26–28^, leading to rapid consumption of antibody concentration gradients. This is consistent with the observation that the antibody-antigen reaction is the dominant limiting factor for penetration in 3D immunostaining, as staining penetration does not scale with the square root of incubation time expected of a purely diffusive transport regime. Hence, previous approaches screened chemicals that globally reduce both specific and non-specific interactions, or add advective currents to accelerate directional probe motion. However, compatibility issues with selected antibodies can arise because unpredictable chemical interference can affect a given antibody-antigen binding mode, even if the chemical does not denature the antibodies.

To add an approach orthogonal to chemical additives, we propose using protein M from *Mycoplasma genitalium* (denoted as pM hereafter) to dynamically block the antibody (Ab) binding site, thereby reducing the antibody-antigen binding reaction rate (**Figure 2a, b**). pM is a microbially expressed defense protein that binds to antibody V_L_ domains, independent of the complementarity-determining region (CDR) sequence and the antibody κ-λ light chain subtype, and sterically blocks bound antibodies from binding antigens^29^. Hence, pM can broadly suppress antibody-antigen interactions. We cloned, expressed, and purified full-length pM for this work (**Supp Fig 1**). Because the resulting pM-IgG-Fab complex is too large, we used pM-blocked antibodies in a modified 2-stage immunostaining protocol (INSIHGT+pM).

**Figure 2.**
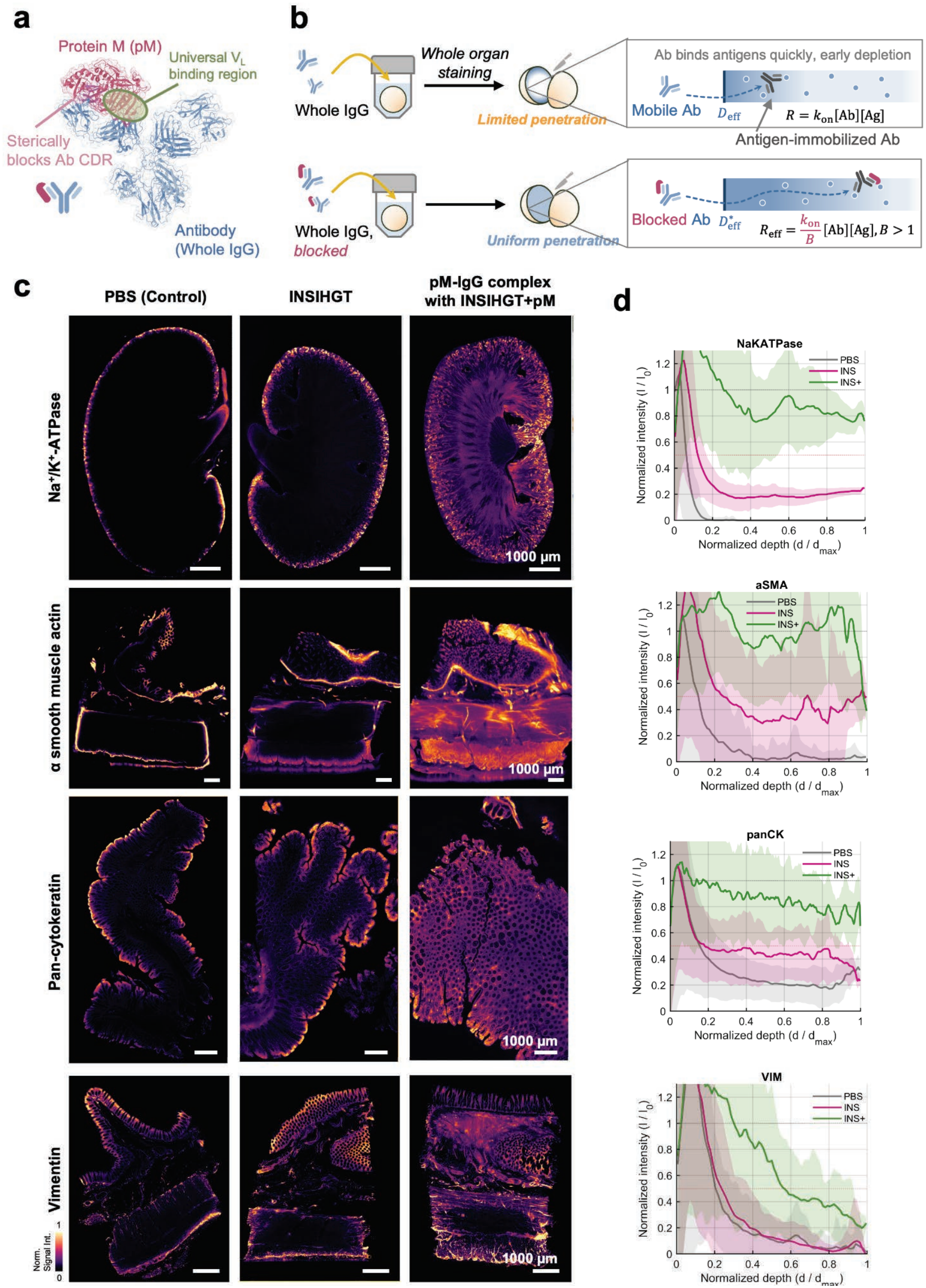
Protein M enhances off-the-shelf whole IgG antibody penetration. **a.** Protein M (magenta) binds to the conserved region of the V_L_ domain of most off-the-shelf whole-IgG primary antibodies, including those from rabbit, mouse, rat, goat, and human, and sterically shields the CDR and blocks antibody-antigen binding. Protein models built from Protein Data Bank entries 1IGY and 4NZT. **b**. pM-blocked primary antibodies have a reduced antigen-binding rate, enabling their deeper penetration. In a complex tissue matrix environment, the pM-antibody binding is likely dynamic and can dissociate and re-associate during antibody transport. The *k*_off_ component has been omitted in this figure for clarity, for the full equation please see main text. **c**. Light-sheet microscopy results of using INSIHGT+pM to immunostain whole mouse organs and 5 mm-thick human colon tissues. The middle z-sections with the greatest sectional area were shown for each case. The chosen antibodies were known to penetrate poorly in these tissue types due to their dense expression. Colorbar: look-up table (LUT) of color-coded voxel intensity values. **d**. Quantified normalized intensity profiles across 3D distance-transformed penetration depths from the nearest tissue surfaces, for the images shown in **c**. Control case (PBS) in grey; INSIHGT case (INS) in magenta; INSIHGT+pM case (INS+) in green. Solid lines: mean; shaded regions: S.D.

To test the method’s performance, we performed 3D immunostaining for densely expressed antigens on whole adult mouse organs or 5 mm-thick human colon tissues. Encouragingly, pM greatly increased penetration of troublesome antibodies targeting densely expressed antigens (**Figure 2c, d**, **Supp Fig 2**). These include the anti-Na^+^/K^+^-ATPase antibody in the whole adult mouse kidney, which is highly and ubiquitously expressed due to the intense metabolic activity of renal tubular cells. In human tissues, penetration enhancement was also dramatic, including the intermediate filament marker vimentin (VIM) and alpha-smooth muscle actin (ACTA2, also known as αSMA) in the human colon, which are highly expressed in the smooth muscle layers. Without INSIHGT+pM, only a slight rim of signal is visible in the smooth muscle layers of the human colon for VIM and ACTA2, with virtually no signal within the muscle layer, whereas INSIHGT+pM achieved nearly full penetration for αSMA and much improved penetration for VIM (**Figure 2c**). Without the use of INSIHGT, pM-antibody blocking also improved immunostaining penetration compared with the control (**Supp Fig 3**), whereas INSIHGT+pM provided the deepest immunostaining penetration. These results are consistent, as INSIHGT chemistry is orthogonal to biochemical blocking with pM and synergistic when used together.

### Same-species multiplexed 3D immunostaining

While 3D multi-round 28-plex imaging has previously been demonstrated with INSIHGT at relatively fast turnover^23^, it remains highly desirable to perform 3D indirect immunofluorescence in a single round using unconjugated primary antibodies raised from the same host species, especially with fragile samples such as organoids, which may not withstand the multi-round physical and chemical sample handling, and obviate the need for complicated cross-round registration. Single-round, same-species multiplexing (SSM) with unconjugated primary antibodies also retains the central advantages of indirect immunofluorescence: modularity, generality, broader spectral dye choices, and signal amplification.

We designed and experimentally tested 8 strategies, as detailed in **Methods**. In brief, 3 strategies involved pre-complexing primary antibodies from the same species with different fluorophore-labeled Fab fragments or nanobodies before mixing them into the one-pot staining solution. Similarly, another strategy involved pre-complexing primary antibodies with protein G and a photocrosslinking motif, which was covalently crosslinked to the antibody by UV light^30^. Finally, the remaining strategies utilized bivalent nanobody pairs that are either pre-formed (FlexAble kit protein)^31^, or crosslinked after binding the primary antibody using a chemically induced dimerization approach^32^ (**Supp Fig 4**), where nanobody-FKBP/FRB fusion proteins were used. We tested these designs using rabbit anti-Na^+^/K^+^-ATPase and rabbit anti-vimentin antibodies on colon tissues, which should show non-overlapping staining patterns of epithelial and mesenchymal cells, respectively, allowing straightforward quantification of same-species crosstalk. In each experiment, the rabbit primary antibodies were pre-complexed separately before mixing into the INSIHGT solution containing [B_12_H_12_]^2-^ for staining. Only the pre-formed FlexAble nanobody pair provided acceptably low crosstalk levels (**Figure 3a-c**, **Supp Fig 5**). We quantified pixel-level crosstalk between Na+/K+-ATPase staining (red) and vimentin staining (green) using pixel-intensity scatter-plot analysis and Pearson’s correlation coefficient (its absolute value, |*r*|) at a resolution of 0.125 µm per pixel. The FlexAble pre-complexation approach yielded |*r*| = 0.082, confirming little crosstalk between the two antibody stainings. In contrast, the Fab pre-complexation case had |*r*| = 0.799 (**Fig 3b-d**, **Supp Fig 5**).

**Figure 3.**
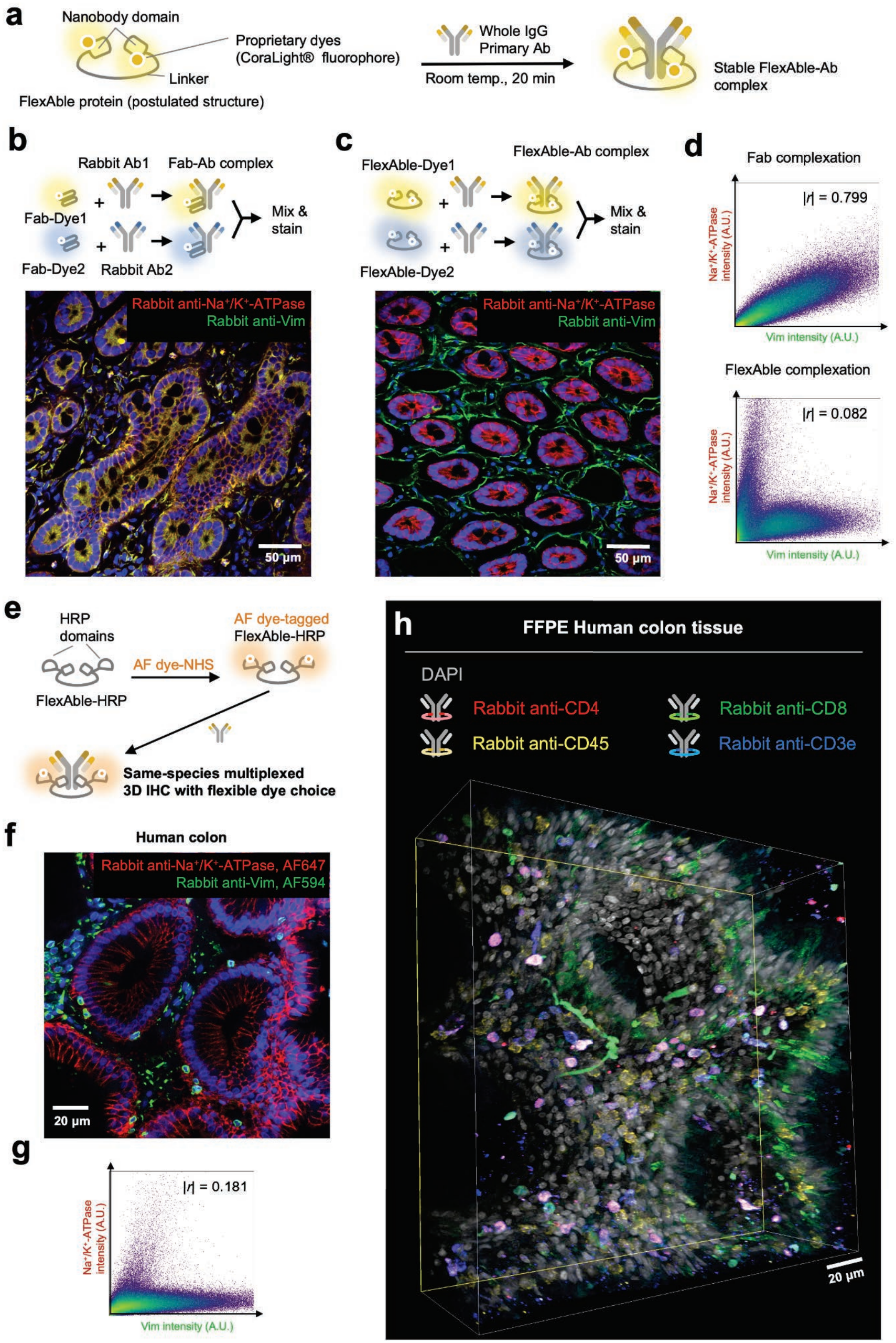
Same-species multiplexed 3D immunostaining. **a.** Schematic of using fluorophore-conjugated FlexAble protein to complex off-the-shelf whole-IgG primary antibodies, forming a stable complex that produced little detectable signal reassignment under the tested staining conditions, even in the superchaotropic INSIHGT buffer containing [B_12_H_12_]^2-^. Note that the FlexAble protein structure is only postulated as the design is proprietary. **b, c**. Comparing Fab-(**b**) versus FlexAble-complexed antibodies (**c**) in same-species multiplexed (SSM) 3D immunostaining under the INSIHGT condition, using mouse 1 mm-thick colon. Rabbit antibodies against Na^+^/K^+^-ATPase and Vimentin (Vim) were pre-complexed separately, pooled, and stained in a single step, as illustrated in the schematic. Blue: DAPI counterstain. **d**. Voxel intensity scatter plots of the two immunostaining signals at 0.125 µm per pixel. Upper: Fab-precomplexation; lower: FlexAble-precomplexation. **e**. Schematic of utilizing the FlexAble-HRP protein for custom fluorophore choices in INSIHGT+SSM, illustrated with an Alexa Fluor (AF) dye as an example. **f**. Human colon immunostained with custom-conjugated FlexAble-HRP proteins, where Alexa Fluor 647 (AF647) and Alexa Fluor 594 (AF594) were assigned to anti-Na^+^/K^+^-ATPase and anti-Vim antibodies, respectively. Blue: DAPI counterstain. **g**. Voxel intensity scatter plot of the two stained antibodies at 0.125 µm per pixel, using the custom-conjugated FlexAble-HRP precomplexation approach described in **e-f**. **h**. A 1 mm-thick FFPE human colon tissue retrieved and stained with 4 rabbit antibodies with INSIHGT+SSM, along with DAPI counterstain (in grey), using the approach described in **e-f**, imaging depth up to 70 µm and limited by the confocal 63x objective’s working distance.

Conveniently, pre-complexing off-the-shelf primary antibodies with the FlexAble protein required only a simple incubation at room temperature within 40 minutes and no other specialized reagents or equipment. The resulting complex produced almost no crosstalk between same-species primaries, even when co-applied in the staining buffer containing superchaotropic [B_12_H_12_]^2-^ (**Fig. 3c-d**). A downside is that the FlexAble proteins are pre-conjugated with proprietary dyes, making custom spectral choice and downstream chemical engineering difficult. As a workaround, we conjugated fluorophores to the non-fluorescent FlexAble-HRP fusion protein using N-hydroxysuccinimide (NHS) chemistry (**Fig. 3e**). The approach reproduced same-species multiplexed 3D immunostaining with minimal crosstalk (|*r*| = 0.181), as with the fluorophore-conjugated FlexAble kits (**Fig. 3f-g**).

To demonstrate the utility of INSIHGT+SSM, we processed a 1 mm^3^ FFPE human colon mucosa sample after REZCUE antigen retrieval, and stained it with a panel of rabbit antibodies against common CD antigens in INSIHGT+SSM, which enabled identification of immune cell subtypes despite the mixture containing four rabbit-derived primary antibodies (**Fig. 3h**). Since most commercially available primary antibodies are derived from rabbit or mouse, designing multiplexed immunostaining panels often requires procuring multiple antibodies and re-optimizing their staining conditions. Our approach to same-species 3D multiplexed immunostaining avoids multi-round labeling and registration, conjugating fluorophores^33^ or DNAs^34^ that require re-validation of antibody function, or the added complexity of sequential primary antibody staining with intermediary blocking using non-fluorophore-conjugated secondary antibodies, allowing reduced immunostaining times.

### Blocking sugar derivatives enhance lectin penetration

Complementing highly specific antibody labeling, lectins are proteins that bind specifically to a small range of glycosylations; they provide robust histochemical signals that highlight anatomical structures and major cell types regardless of molecular state or typing, such as blood vessels, immune cell populations, and organelles^35^. However, because lectins are usually multimeric and glycans are densely expressed in tissues, they typically penetrate poorly despite their smaller protein size. In the case of INSIHGT, although [B_12_H_12_]^2-^ effectively reduces inter-macromolecular interactions, recent studies indicate it is far less effective at disrupting protein–neutral small-molecule interactions.

Guided by the diffusion–reaction framework, we screened blocking sugars for co-incubation with lectins. We identified the specific sugar or its derivatives for each tested lectin that significantly enhances its penetration (**Figure 4a-b**). Interestingly, the optimal blocking sugars identified in our volumetric lectin histochemistry experiments did not always match the inhibitory or eluting sugars reported in the literature or specified by vendors. Similar to the case for pM, we modified the INSIHGT protocol by adding 1-2 mM of the blocking sugar alongside fluorophore-conjugated lectins into the INSIHGT [B_12_H_12_]^2-^-containing staining buffer (**Figure 4b**, **c, Supp Fig 6**). Quantitative analysis confirmed that this INSIHGT+sugar approach significantly improved lectin staining penetration depth and uniformity (**Figure 4d**, **Supp Fig 6**). In all cases, the penetration was near-ideal as indicated by the Gini coefficient (**Supp Fig 6**). Lectin penetration was also enhanced when only the blocking sugar was added, while omitting [B_12_H_12_]^2-^ (**Supp Fig 7**), indicating a synergistic effect between the blocking sugar and INSIHGT [B_12_H_12_]^2-^/γCD chemistry.

**Figure 4.**
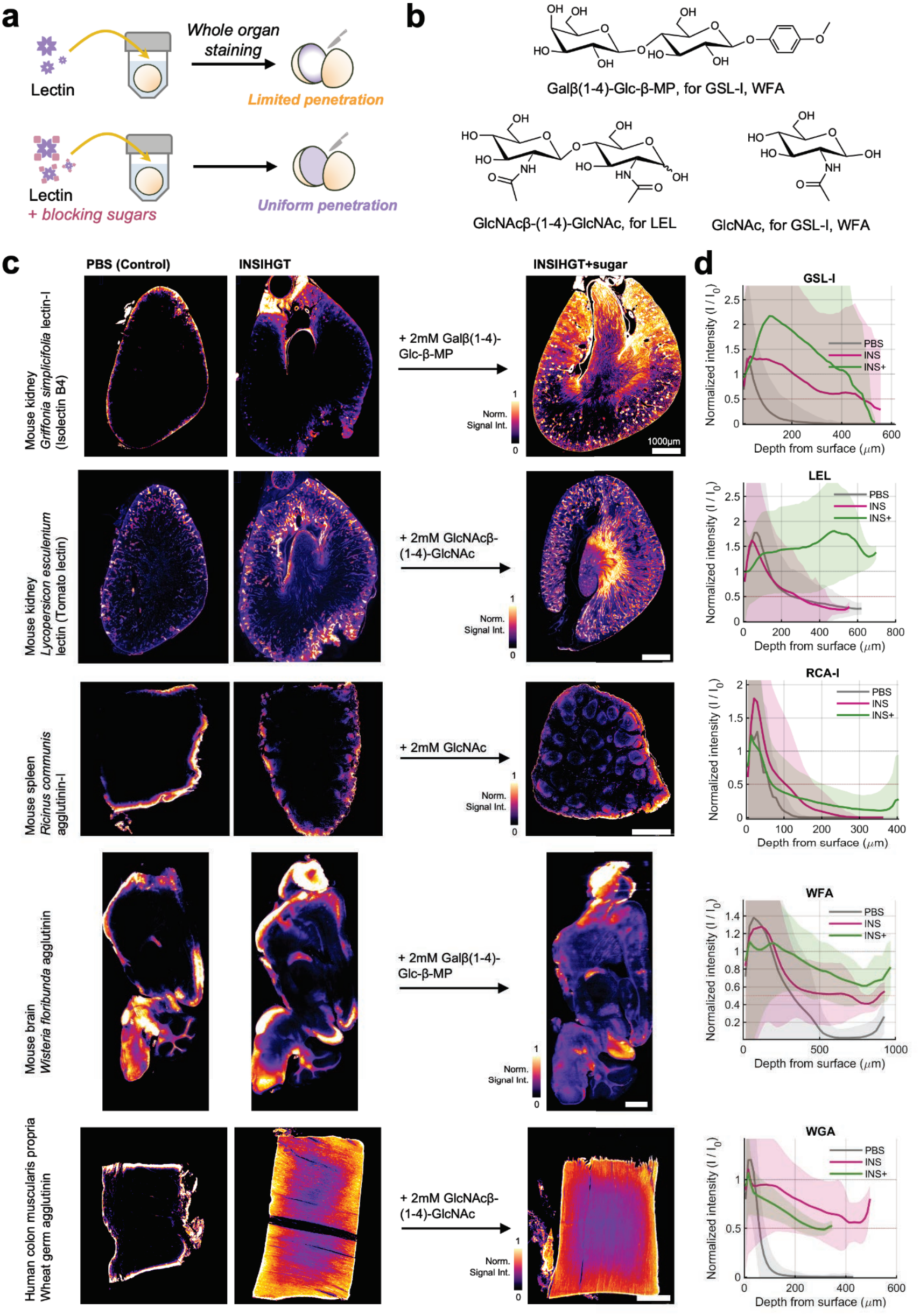
Inhibitory sugar derivatives enhance lectin penetration. **a.** Schematic of using inhibitory sugar derivatives to enhance lectin penetration. Lectins avidly bind tissue glycosylations and hence preferentially stain near-surface targets. Adding blocking sugar derivatives reduces the binding rate and hence facilitates deep, uniform penetration. **b**. Structure of sugar derivatives useful for enhancing the penetration of specified lectins. **c**. Light-sheet microscopy results of using INSIHGT+sugar in 3D lectin histochemistry, applied to >2 mm-thick mouse and human colon tissues. The middle z-sections with the greatest sectional area were shown for each case to exemplify any non-uniform penetration. Colorbars: look-up table (LUT) of color-coded voxel intensity values. **d**. Quantified normalized intensity profiles across 3D distance-transformed penetration depths from the nearest tissue surfaces, for the images shown in **c**. Control case (PBS) in grey; INSIHGT case (INS) in magenta; INSIHGT+sugar case (INS+) in green. Solid lines: mean; shaded regions: S.D.

Importantly, we observed that blocking sugars can interact with the fluorophore conjugated to the lectin. For tomato lectin, only the Cy3 and Cy5 derivatives (cyanine dyes) provided low-background staining; xanthene-based dyes, including Alexa Fluor 594 and Alexa Fluor 488, as well as boron–dipyrromethene dyes such as BODIPY-TR, produced high background staining with poor penetration regardless of whether INSIHGT’s [B_12_H_12_]^2-^/γCD chemistry was applied. PEGylated side-arm fluorophores such as AQuora® fluorescein did not rescue this incompatibility, suggesting that the sugar perturbs lectin binding specificity in a dye-dependent manner (**Supp Fig 7**). We did not observe this analogous dye-dependent effect for other lectin–sugar combinations tested in this study. Consequently, it is essential to strategize fluorophore assignment and validate lectin–sugar–tissue compatibility during experimental planning.

### Chaotropic ion-cargo pairing for rapid, deep nuclear dye penetration

We next address limited nuclear stain penetration. Deep penetration of propidium iodide has previously been achieved with a high-salt buffer containing denaturants, as described in the CUBIC HistoVision method^25^. However, the method takes 7 days of incubation to achieve depth-invariant nuclear labeling, regardless of co-incubation with antibodies. In the original INSIHGT protocol, the nuclear dye is co-incubated with antibodies for 3 days but is supramolecularly pre-complexed with sulfobutylether-β-cyclodextrin (SBEβCD) to enhance penetration and prevent precipitation with [B_12_H_12_]^2-^; however, it yields low staining signal intensity^23^. A more recent study further improved nucleic acid penetration by combining SBEβCD complexation with a DMSO co-solvent mixture; however, the nuclear staining must be performed separately from protein-based probes, adding significant protocol time and complexity^36^. Other methods utilizing stochastic electrotransport can be performed within a day but require custom equipment^17^.

We reasoned that SBEβCD-nuclear dye complexes were too stable, due to strong multi-charge electrostatic interactions and the dye being complexed internally within the size-matched cavity of the cyclodextrin (**Fig 5a-b**). Inspired by recent work showing that superchaotropic ions can enhance the penetration of small molecules across hydrophobic environments^37^, we hypothesized that certain boron clusters could co-aggregate with nuclear dyes to form an exterior complex. Such “external” complex design allows dyes to dissociate more readily yet still suppress reaction with tissue nucleic acids (**Fig 5b**).

**Figure 5.**
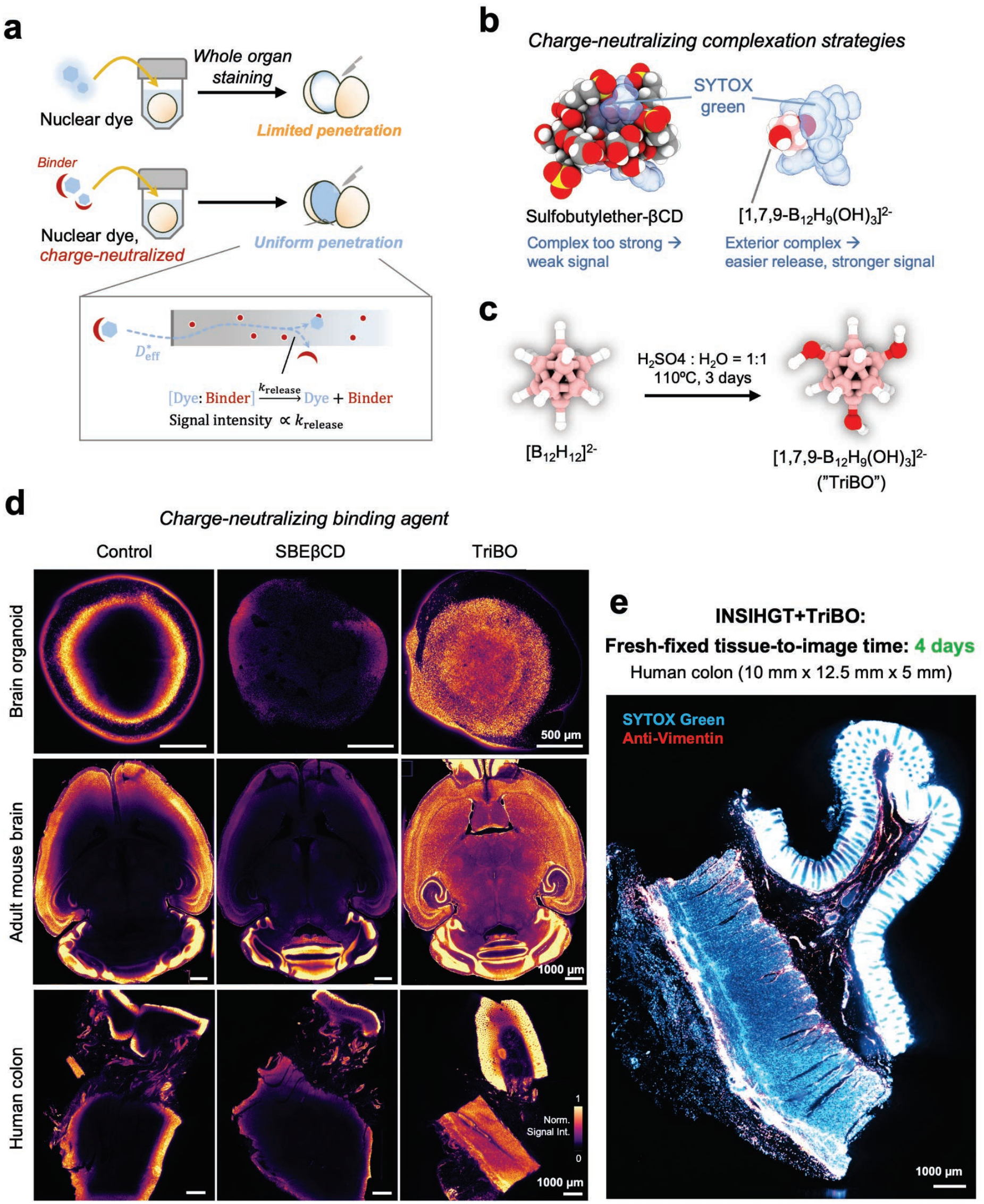
Trihydroxylated *closo*-dodecaborate enhances nuclear stain penetration. **a.** Schematic of factors limiting nuclear stain penetration. Nuclear stains are typically polycationic, leading to multiple nonspecific electrostatic interactions with negatively charged tissue proteins, lowering effective diffusivity (*D*_eff_). A charge-complementing complexation strategy can reduce overall charge density and thus enhance overall effective diffusivity (*D*_eff_*), even with a higher overall molecular weight. However, the staining signal intensity is now affected by the dye-release kinetics (*k*_release_). **b**. Molecular rendering of proposed interaction schematic, comparing two charge-complementing strategies for the nuclear stain SYTOX green (in cyan transparent rendering). Previous work using sulfobutylether-β-cyclodextrin to encapsulate nuclear dyes within the interior βCD cavity has led to slow release kinetics and weak staining (left). Using hydroxylated boron clusters (such as [1,7,9-B_12_H_9_(OH)_3_]^2-^) with π-interaction and hydrogen-bonding properties enables a proposed “exterior” mode of charge-complementing complexation, leading to faster release kinetics and stronger staining. **c**. Synthesis of [1,7,9-B_12_H_9_(OH)_3_]^2-^ (abbreviated as TriBO in the main text). **d**. Light-sheet microscopy results using INSIHGT+TriBO for 3D nuclear staining with SYTOX orange, with different charge-complementing complexation strategies, applied to organoids, whole adult mouse brains, and 5 mm-thick human colon tissues. The middle z-sections with the greatest sectional area were shown for each case to exemplify any non-uniform penetration. Colorbars: look-up table (LUT) of color-coded voxel intensity values. **e**. INSIHGT+TriBO enables ultrafast, combined antibody and nuclear 3D staining of large tissues, as illustrated with a 10 mm x 12.5 mm x 5 mm piece of human colon tissue.

We observed that most nuclear dyes precipitated when mixed with [B_12_H_12_]^2-^, which indicates a strong non-covalent interaction that can be leveraged for exterior complexation. We synthesized mono-, di-, and tri-hydroxylated dodecaborates^38–40^ and evaluated their effects on nuclear dye penetration (**Figure 5c**, **Supp Fig 8**). Among these, the sodium salt of 1,7,9-trihydroxylated dodecaborate ([B_12_H_9_(OH)_3_]^2-^, abbreviated as TriBO hereafter) substantially enhanced nuclear dye penetration and signal intensity (**Supp Fig 9a**). We replaced PBS with 0.5M Tris-HCl at pH 7.0 as the buffer system to increase Na_2_[B_12_H_9_(OH)_3_] solubility, and applied the TriBO-dye complex in the 1-day INSIHGT post-incubation step containing 2-hydroxypropyl-γ-cyclodextrin (2HPγCD) (**Fig. 1d**). The improvement in penetration and signal intensity is visually apparent across multiple scales, from organoids to whole mouse brain and human tissues, with no obvious uneven penetration of the nuclear staining (**Fig 5d**).

Overall, the resulting INSIHGT+TriBO strategy produced centimeter-scale uniform penetration, with a 2–3-fold increase in signal intensity compared to INSIHGT. INSIHGT+TriBO provides a single protocol for 3D immunostaining and nuclear staining without added protocol duration, with a total fixed tissue-to-imaging-ready time of 4 days (**Fig 5e**). If 3D immunostaining is not required, the nuclear staining protocol can be as short as 24 hours for 1 cm × 1 cm × 8 mm human tissues, with a staining time of 12 hours (**Supp Fig 9b, Supp Video 1**). Notably, some dyes are incompatible with this method, as reported in **Supp Table 1**.

### RNA- and DNA-preserving tissue decolorisation

Human tissue clearing is hindered by tissue chromophores and autofluorescence, arising from endogenous pigments such as retained blood and from prolonged fixation. Researchers have developed multiple techniques to address these issues, including aminoalcohols^41–43^, hydrogen peroxide^44–47^, detergents^43,48^, photobleaching^45^, copper sulfate^49^, and Sudan Black B^50–53^. However, it remains difficult to preserve RNAs and DNAs while achieving rapid, adequate tissue decolorization and quenching autofluorescence, which is important for clinical samples if downstream molecular assays are to be applied to the same tissue.

Because different solvent environments can favour one chemical reaction over the other, we chose to perform tissue decolorization in methanol as it promotes nucleic acid precipitation and compaction, making it less susceptible to chemical attack. We then screened chemicals known to be efficient in tissue decolorization, including *N*,*N*,*N*’,*N*’-tetrakis(2-hydroxypropyl)ethylenediamine (also known as Quadrol), CHAPS, hydrogen peroxide, sodium borohydride, and imidazole derivatives, for their ability to preserve RNA *in vitro* (**Supp Fig 10a**). We found only the hydrogen peroxide–urea complex (HU) in methanol, inspired by Kevin Bigott *et al*. (personal communications), (**Fig 6a**), best preserved RNAs while achieving adequate tissue decolorization (**Supp Fig 10a**). However, the tissue decolorization was too slow, requiring one week for adequate human tissue decolorization even when incubated at 37 °C (**Fig 6b**). Alternatively, white LED light photo-bleaching^19,54,55^ at 4 °C achieved rapid tissue decolorization overnight but caused complete degradation of tissue RNAs (**Supp Fig 10b**). This is not surprising, as most LEDs are constructed with a 450 nm-emitting InGaN backbone with downconverting phosphors to generate other colors, where the intended or unintended 450 nm leak-through likely photosensitizes porphyrins and flavins to generate reactive oxygen species, which is responsible for indirect tissue decolorization but also nucleic acid damage.

**Figure 6.**
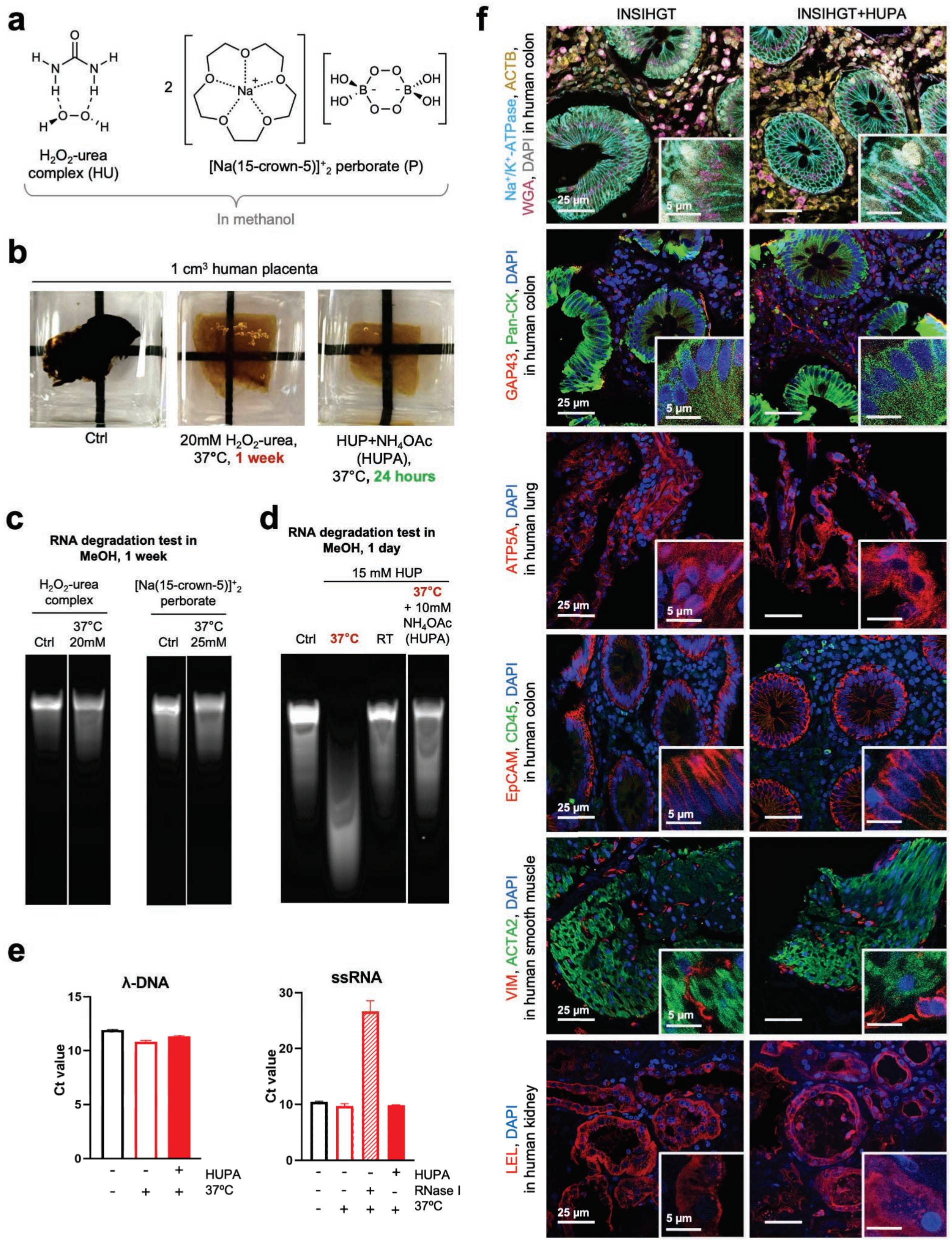
Nucleic acid-preserving tissue decolorization. **a.** Molecular structures of the H_2_O_2_-urea complex (denoted as HU) and [Na(15-crown-5)]^+^_2_ perborate (denoted as P), the two main decolorization reagents utilized in this study. **b.** Efficiency of different tissue decolorization strategies. 1 cm^3^ human placenta cubes incubated in methanol only (Ctrl), 15 mM HU at 37 °C for 1 week, and an equal molar mixture of 15 mM HUP-NH_4_OAc (termed HUPA) at 37°C for 24 hours. Placenta cubes were decolorized and then cleared in BABB for photography. **c.** ssRNA (from MS2 phage genome) in methanol was stable in methanol when treated separately with 15 mM HU or 25 mM P for up to 1 week at 37 °C *in vitro*. **d.** Necessity of adding ammonium acetate (NH_4_OAc) in tissue decolorization. An equimolar mix of 15 mM HU and P (HUP) degraded RNA at 37 °C after 1 day, but not at room temperature (RT). Adding 10 mM NH_4_OAc mitigates RNA damage under the same treatment conditions. This final formulation is turned HUPA. **e.** Real-time (RT)-PCR analyses showed no changes in amplifiable DNA and RNA copies after HUPA treatment at 37°C for 1 day, compared with the control incubated at room temperature (37°C - and HUPA -) and at 37°C (37°C - and HUPA +). A degraded control was provided for RNA after RNase I digestion. **f**. Assessment of epitope preservation after INSIHGT+HUPA tissue decolorization by 3D immunostaining and high-resolution imaging. Various paired human tissues were treated without or with HUPA and stained using the INSIHGT method. Insets: magnified views of the displayed images.

We thus screened alternative fast oxidizing agents to combine with HU for human tissue bleaching. The oxidizing agent must be efficient at tissue decolorization while preserving RNAs, the most delicate biomolecule. We found sodium perborate decolorized tissue efficiently (**Supp Fig 10a, Supp Fig 11a-c**) in methanol, facilitated by adding the phase-transfer catalyst 15-crown-5 (**Fig 6a**, **Supp Fig 11a**). The methanolic [Na(15-crown-5)]^+^ perborate also did not damage RNA even after 1 week at 37 °C (**Supp Fig 11c**). When mixing HU and perborate (P) in 1:1 ratio and at 15 mM concentration (termed HUP), 1 cm-thick human tissues can be decolorized in 24 hours at 37 °C (**Fig 6b**). However, the combined oxidizing agents rapidly degraded RNAs as well (**Supp Fig 11d**). We postulated that 15-crown-5 removed the cations needed for nucleic acid compaction in methanol. Hence, we supplemented the solution with ammonium ions (as ammonium acetate) to restore the charge-neutralizing conditions for nucleic acid compaction, translating into a meaningful reduction in nucleic acid damage (**Fig 6d**, **Supp Fig 11d**), even after incubating at 37 °C for 1 week. The resulting formulation HUPA (<u>H</u>ydrogen peroxide–<u>U</u>rea complex with [Na·15-crown-5]⁺ <u>P</u>erborate plus <u>A</u>mmonium acetate) achieves effective tissue decolorisation and autofluorescence quenching within 24 hours at 37 °C (**Fig 6b**). Meanwhile, the same formulation did not damage nucleic acids even *in vitro,* as confirmed with qPCR for DNA and RT-qPCR for RNA with minimal change in the cycle threshold (Ct) values (**Fig 6e**). Finally, to verify epitopes remain detectable in INSIHGT+HUPA, we compared 3D immunostaining quality in paired tissues with and without HUPA decolorisation. We observed no detectable changes in staining patterns or signal intensities across 9 tested antibodies and 2 tested lectins (**Fig 6f**).

### Active supramolecular dehydration for solvent-based tissue clearing

Beyond decolorisation, sample clarity in terms of minimizing the wavefront error of transmitted light remains the cornerstone of tissue clearing. Because translating 3D histology to the clinic requires robust, reproducible clearing of human tissues, we focused on organic solvent-based clearing for its general robustness, speed, and efficacy across tissue types. Among these, the BABB method proved the most robust for human tissues in our hands. Adequate clearing requires optical homogeneity on a length scale much smaller than the imaging wavelength, which suppresses Mie scattering. Strong forward Mie scattering otherwise distorts the wavefront and degrades information content, manifesting as an achromatic white haze characteristic of poorly cleared tissue. Because organic solvents are used as the final refractive-index-matching medium, the remaining refractive-index fluctuations typically arise from tissue compartments with locally *lower* refractive indices. Viable strategies therefore either disrupt these compartments or promote homogeneous infiltration of refractive-index-raising chemicals. While many studies focus on disrupting these compartments, this approach carries risks of tissue damage that may be unacceptable for clinical applications, so we pursued the latter strategy.

In human tissues, we found most poorly cleared regions consistently contained large amounts of mucus, including the salivary glands, human colonic mucosa, and human gastric lining. We reasoned that the key challenge lies in the extreme hydrophilicity of mucus constituents—namely mucins, which are large, densely glycosylated, and heavily sulfated proteins specialized for water retention (**Fig 7a**). These domains are likely inadequately dehydrated, producing local regions on the order of several hundred nanometres that remain enriched in water and cations (mostly Na^+^), making hydrophobic clearing agents such as BABB thermodynamically unfavorable to infiltrate homogeneously.

**Figure 7.**
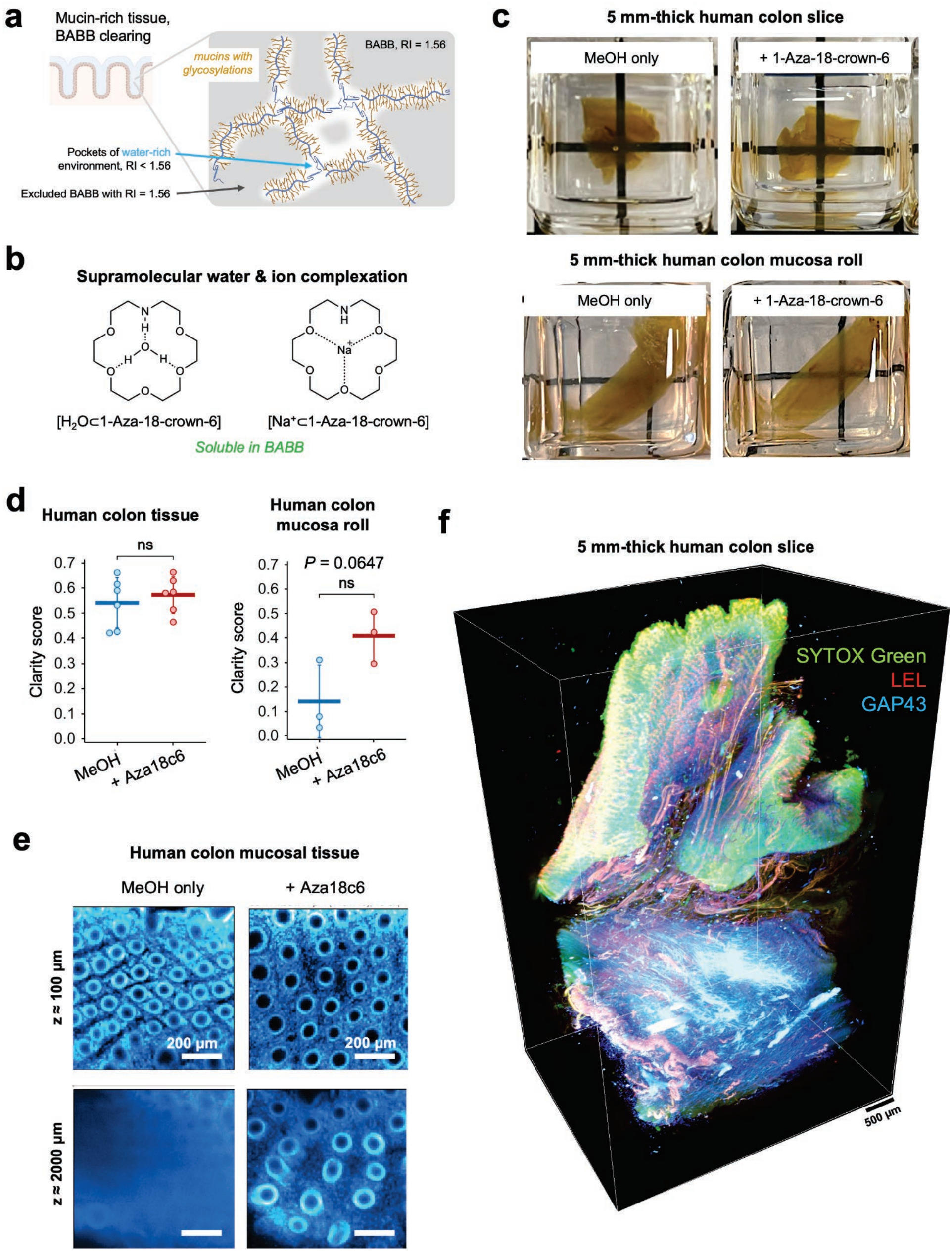
Supramolecular water- and ion-complexation for robust clearing of challenging tissues. **a.** Schematic of how mucins impact solvent-based tissue clearing. Mucin-rich tissues contain highly glycosylated and sulfated proteins that avidly retain water and ions. The resulting pockets of water- and ion-rich regions were unfavorable for organic solvents (e.g., BABB) to mix with, thus reducing refractive index homogenization. **b**. 1-Aza-18-crown-6 (Aza) serves as a dual complexing agent for water and sodium ions. The resulting complexes are soluble in BABB, facilitating global tissue BABB infiltration and refractive index homogenization. **c**. 5 mm-thick human colon tissues dehydrated with methanol only (control) versus methanol with added 10 mM Aza. Upper row: multilayer human colon slice; lower row: an artificial roll of human colon mucosa to exemplify the unique difficulty in clearing this tissue layer. **d**. Quantified tissue clarity in the context of human colon tissue slice and human colon mucosa roll, for the photographs as displayed in **c**. Individual data were shown as dots and overall results as mean ± S.D. Significance testing and *P*-value: Two-sample, two-tailed unpaired Student’s *t*-test. **e.** Light-sheet microscopy images of human colon mucosa stained with SYTOX green using INSIHGT+TriBO and cleared with and without added Aza during methanol dehydration. Imaging quality differed noticeably at greater depths. **f**. Light-sheet microscopy image of a 5 mm-thick human colon processed with INSIHGT+sugar+TriBO+Aza and stained with SYTOX green (green), tomato lectin (LEL, red), and anti-GAP43 antibody (blue, highlights nerves).

Previous reports on active dehydration using acidified 2,2-dimethoxypropane (DMP/H^+^)^56^ or trimethyl borate (TMB)^57^ ensured global tissue dehydration by reactive consumption of water molecules. Inspired by these approaches, we asked whether active dehydration and deionization can help ensure optical homogeneity in mucin-rich regions during solvent-based clearing. To this end, we designed a supramolecular water-^58–61^ and ion-^62,63^ complexing agent, 1-aza-18-crown-6 (abbreviated as Aza), for active dehydration and deionization in methanol (**Fig 7b**), where residual water and ions can be made soluble in BABB and hence facilitate optical homogenization. Hence, Aza raises the tolerance for incomplete tissue dehydration and deionization by solubilizing them into the organic phase (**Fig 7b**). We quantified the macroscopic clarity of tissues (for details please see **Methods**) dehydrated with DMP/H^+^, TMB, and Aza/MeOH, and found adding Aza during methanol dehydration led to more robust tissue clearing (**Supp Fig 12a-b**) in human tissues. The addition of Aza in methanol during dehydration is most beneficial for clearing challenging mucus-rich human tissues (**Fig 7c-d**). For example, in 5 mm-thick rolls of human colon mucosa, Aza/MeOH provided visually apparent clearing enhancement (*N* = 3, *P* = 0.0647), even with the same duration of tissue dehydration (**Fig 7c**, lower row, and **Fig 7d**, right). Meanwhile, in most human tissues, extensive methanol dehydration followed by BABB alone led to sufficient tissue clearing and adding Aza provided little benefit. For microscopic imaging, INSIHGT+Aza led to meaningful and quantifiable improvements when imaging at depths, reducing aberrations for green-to-red-emitting fluorophores in mucus-rich regions, including the human colon mucosa and tongue salivary glands (**Fig 7e**, **Supp Fig 13**). The strategy also slightly enhanced other solvent-based clearing methods’ performance such as DBE and ECi (**Supp Fig 12c**), although the final tissue clarity depended mostly on the final refractive-index homogenizing medium, where BABB performed best. We show that INSIHGT+Aza is compatible with other upstream antibody, lectin and nuclear staining protocols by imaging a 5 mm-thick human tissue stained for GAP43 (a nerve marker), *Lycopersicon esculentum* lectin (LEL), and SYTOX green (**Fig 7f**).

### Application of INSIHGT+ to organoids and human tissues

Together, these developments led us to INSIHGT+, where modules can be added flexibly to address specific challenges with tissue sample preparation for scalable 3D imaging. INSIHGT+ toolbox is broadly applicable to a wide range of tissues, from organoids, animal whole organs to human archival tissues retrieved from FFPE. We applied INSIHGT+SSM+TriBO to a 2 mm-diameter human iPSC-derived brain organoid fixed in 4% PFA and stored at room temperature for two years in PBS (**Fig 8a-d**, **Supp Video 2**). INSIHGT+TriBO helped ensure both uniformly deep nuclear staining intensity even in this small specimen, underscoring the need for reaction-barrier engineering to deliver probes uniformly across sample scales. Meanwhile, INSIHGT+SSM ensured deep antibody penetration while obviating the need for cyclical immunostaining, which will be challenging for such fragile specimens.

**Figure 8.**
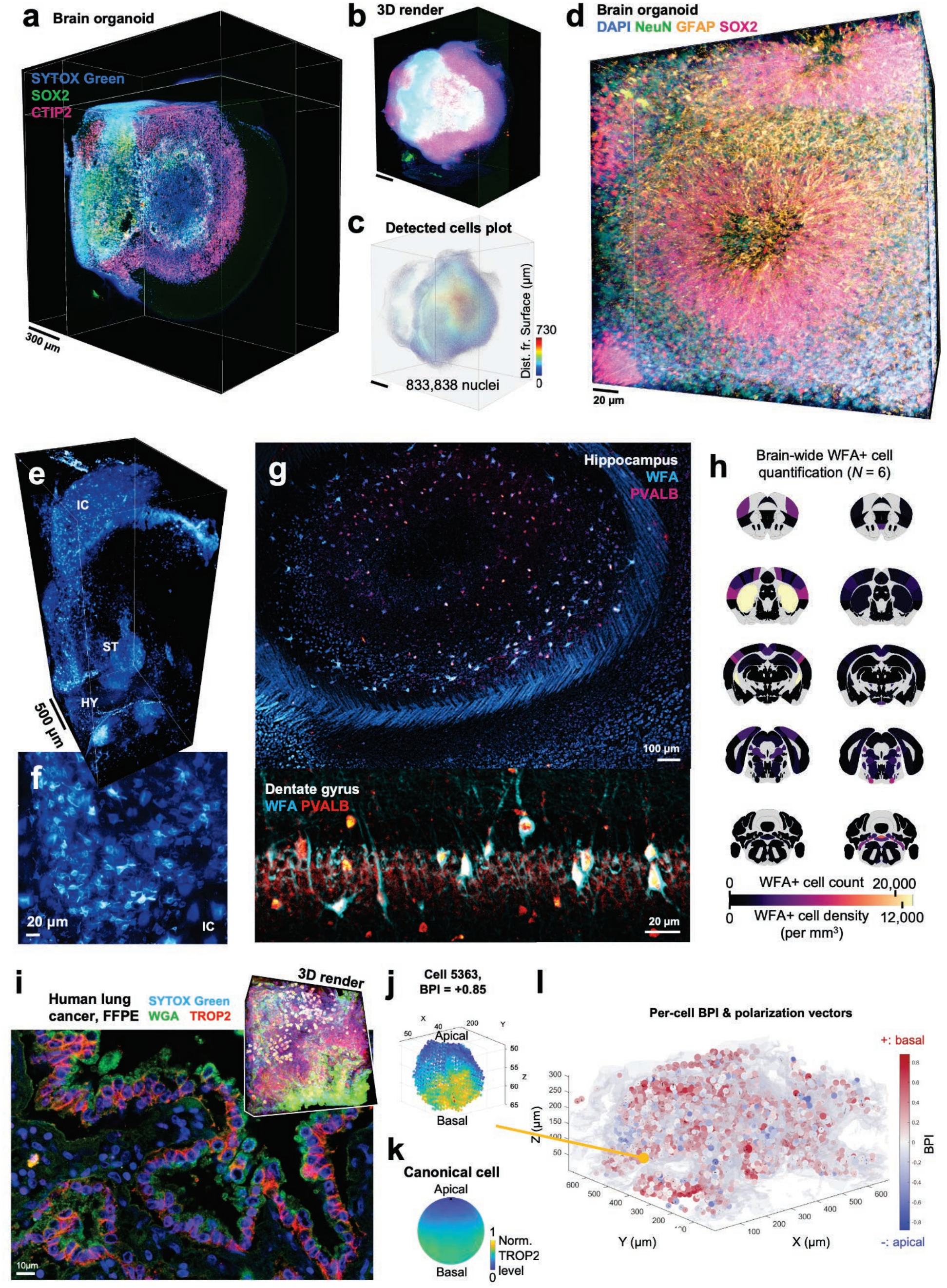
Example applications for INSIHGT+. **a.** An approximately 2 mm-diameter brain organoid stained with INSIHGT+SSM+TriBO using rabbit antibodies against SOX2 and CTIP2, plus SYTOX green for nuclei, imaged with light-sheet microscopy and rendered with multi-orthogonal cross sections. **b**. 3D rendering of the organoid shown in **a.** Scale bar: 300 µm. **c**. Quantification of nuclei made possible by deep, uniform penetration of SYTOX green staining aided by INSIHGT+TriBO. Color bar: distance from nearest organoid tissue surface; scale bar: 300 µm. **d.** Enlarged view of a separate ∼2 mm-diameter brain organoid stained with DAPI with INSIHGT+SSM+TriBO, with triplex 3D immunofluorescence labeling of NeuN, GFAP, and SOX2. **e**. A 3D volume excerpt of a whole mouse brain WFA lectin staining using the INSIHGT+sugar protocol and imaged with light-sheet microscopy. IC: inferior colliculus; ST: subthalamic nucleus; HY: hypothalamus. **f**. Zoomed-in region in the inferior colliculus showing detailed morphologies of the inferior collicular perineuronal nets. **g**. Light-sheet microscopy image of an INSHGT+sugar-processed whole mouse brain with simultaneous WFA and anti-PVALB staining, showing the hippocampal region. The lower image shows a zoomed-in view of the dentate gyrus, where only a subpopulation of neurons shows bright WFA+ perineuronal nets. **h**. Allen Mouse Brain Atlas montage showing quantified cell counts and cell density (per mm^3^) with WFA+ lectin staining of their perineuronal nets, across 6 whole adult mouse brains. The deep staining provided by INSIHGT+sugar allows reliable deep WFA staining throughout the whole brain at scale. **i**. Human lung cancer biopsy retrieved from FFPE and processed with INSIHGT+sugar+TriBO+Aza and imaged with confocal microscopy. Deep antibody, lectin, and nuclear stain penetration enables single-cell segmentation and polarized protein expression analysis. The inset shows the 3D rendering of the whole image volume. **j**. A typical segmented lung cancer cell with quantified TROP2 expression relative to the tissue stroma and adjacent neighborhood cells, exemplifying basolateral polarized expression with a basal polarization index (BPI) of +0.85 (see **Methods** for details). Color: normalized TROP2 expression level from 0 (blue) to 1 (yellow) **k.** A canonical cell by aligning and averaging all 3,619 segmented cells along their apicobasal axis (defined in relation to the tissue stroma, see **Methods).** Colorbar: normalized TROP2 level. **l**. 3D scattered plot of all segmented cells colored by their basal polarization index (BPI), with basolateral and apical polarized TROP2 expression colored red and blue, respectively. The segmented tissue stroma was also rendered as a translucent grey surface. The spatial location of the example cell shown in **j** is also indicated (yellow pointer).

In addition, the possibility of achieving whole organ glycosylation imaging with INSIHGT+ enables new opportunities to visualize cellular and tissue morphologies. For example, the perineuronal net (PNNs) is known to play a crucial role in neuronal function, and one of the best markers is *Wisteria floribunda* agglutinin (WFA)^64,65^. A remarkable recent study used serial sectioning to profile brainwide WFA staining across 7 mice, providing the first atlas on PNN distribution with labour-intensive data acquisition^66^. We systematically investigated competitive carbohydrate-assisted lectin transport and applied the resulting strategy to intact adult mouse brains for volumetric mapping of WFA-reactive perineuronal structures. The rich experience-^67^ and developmental stage-^68–70^dependent PNNs dynamics calls for a scalable method for studying brainwide PNNs. INSIHGT+sugar enables whole brain perineuronal net imaging (**Fig 8e-f**, **Supp Fig 14**), alongside immunostaining for simultaneous analysis of neuronal-extracellular matrix interrelationships (**Fig 8g**). The method is easily scalable with the use of multi-well cell culture plates, where we applied INSIHGT+sugar for 6 whole adult mouse brains for WFA staining, complete with Allen Mouse Brain Atlas registration and quantifying WFA+ cell counts in a brain-wide manner (**Fig 8h**, **Supp Fig 15**). Similarly, we performed whole adult mouse kidney staining of *Griffonia simplicifolia* lectin-I (GSL-I), a reliable marker for endothelial cells, yielded uniform staining and reliable quantification of renal glomeruli (**Supp Fig 16**).

Another strength of INSIHGT+ is its ability to enable high-contrast membrane imaging for single-cell morphology-molecular correlative analyses in fixed tissues, with ensured uniform penetration of probes for quantification. We applied INSIHGT+ to an FFPE human lung cancer tissue processed via REZCUE^71^, but instead with one-step staining of membrane-staining lectin (WGA), nuclei (SYTOX green), and an actionable membrane marker with polarized expression (TROP2) using INSIHGT+sugar (**Fig 8i**, **Supp Fig 17a**). High-resolution confocal microscopy enabled fine-visualization of subcellular structures and polarized TROP2 localization. In our experience, even with limited working distance of high-power objectives the penetration of membrane visualization markers such as WGA remains weak due to penetration issues. The improved membrane labeling reduced the contribution of incomplete probe penetration to depth-dependent signal loss, although optical aberrations arising from refractive-index mismatch remained apparent during high-NA imaging.

We leveraged this dataset for in-depth analysis of polarized TROP2 expression. We segmented 3,619 cells to analyze their protein expression patterns, and segmented the tissue stroma to define the apicobasal coordinate *t* ∈ [0, 1] for each cell by solving the Laplace equation ∇^2^*t* = 0 with Dirichlet conditions *t* = 0 on the basal (stromal-facing) boundary (**Supp Fig 17b**). In keeping with manual observations, we found TROP2 expression was predominantly basolateral-biased. By defining a basal polarization index (BPI) from -1 (apical polarized), to 0 (non-polarized intensity), and then to 1 (basal polarized, see **Methods**) (**Fig 8i-k**), we obtained the population mean as +0.161 (95% CI +0.151 to + 0.171), which is above zero and the WGA localization serving as the control (median marker +0.172 vs control -0.197).

To show that the volumetric treatment is necessary, we repeated the full pipeline on ten randomly chosen optical sections by substituting the 3D stromal surface with the 2D stromal perimeter and the spherical membrane shell with a planar annulus. We obtained 2,466 single-slice measurements across 2,143 of the 3D-analyzed cells. The 2D pooled BPI mean fell to +0.109 (95% CI +0.092 to +0.127) from +0.161 for 3D. This is consistent with a planar cut that sampled only an arbitrary great-circle of the membrane, and a perimeter-derived reference that may not coincide with the true basal direction. 2D sampling also increased the overall BPI variance by 1.97-fold (SD 0.427 vs 0.304 in 3D) and has a reduced basolateral cellular fraction of 74.8% (3D: 90.8%) among the polarized cells (**Supp Fig 18a**).

Interestingly, by surveying enough cells, the fraction of cells showing apical and basolateral TROP2 expression was 85% concordant between 3D vs 2D analysis (**Supp Fig 18b**). However, the accuracy of classification at the single-cell level was very discordant. 52% of the cells found to have polarized TROP2 expression were reclassified as non-polarized in 2D, and the Spearman ρ was only 0.42 between 3D vs 2D analysis (**Supp Fig 18c**). Therefore, 3D vs 2D analysis largely agreed on the cell population statistics of expression polarization, at the individual cell level the concordance was very poor. This implies that 2D slices can only be useful for polarized cell counting but not spatial distribution analysis, as a 2D-confined analysis will misclassify a cell’s polarity 52% of the time. Indeed, for a given cell analyzed on different slices, the polarization indices can be markedly different with a median SD of 0.164 (**Supp Fig 18d**). This shows that slice positioning alone can move a cell across the classification boundary or reverse the sign of polarized expression independent of any biology, confirming the fundamental flaw in analyzing protein expression polarity in 2D slices.

## Discussion

In this study, we present a range of tissue-processing chemistries that enable robust, reliable sample processing, achieve deep probe penetration, and provide reliable tissue clearing with minimized tissue biomolecule damage. These include the use of protein M (pM) and specific sugar derivatives to ensure centimeter-scale or organ-wide labeling of challenging antigens and glycosylations, a same-species multiplex method directly applicable to off-the-shelf, non-fluorophore-conjugated primary antibodies, the use of a novel boron cluster derivative to achieve centimeter-scale nuclear labeling in less than 24 hours, a DNA- and RNA-preserving tissue decolorization method, and a water-complexing agent for active, robust tissue dehydration in challenging human samples.

Because tissue-clearing protocols are highly modular and many new methods are developed by recombining and refining tissue-processing chemistry to suit specific needs, the modules introduced here can likely be combined with other chemistry. The pure use of chemistry also facilitates protocol automation, where simple sequential dispensing and siphoning of liquids can be implemented in a low-cost device. We illustrated the application of these tools in the INSIHGT protocol, as the addition of [B_12_H_12_]^2-^/2HPγCD host-guest chemistry provides reliable deep staining without specialized equipment. **Supplementary Table 4** lists the modules used to produce all images shown in this article.

Several limitations remain regarding 3D imaging of human and mouse tissues. Although in principle the INSIHGT+ toolbox may apply to other sample types, these have yet to be extensively verified experimentally in future studies. In any experiment, specific antibody-dye-tissue-type combinations will still need to be optimized individually, as with section-based IHC. Furthermore, this study focused on improving sample-processing reliability and speed, but equally important are developing optical systems to minimize aberration and balance imaging speed, resolution, and field of view, as well as data-processing and handling software for accessible analysis of large datasets.

## Materials and methods

### Light-sheet fluorescence microscopy and confocal microscopy

LSFM was performed on a custom-built hybrid benchtop-mainframe mesoSPIM^72,73^ equipped with a zoom body and five lasers as previously described 54. Confocal microscopy was performed using a Confocal.NL NL5+ microscope with a 30× UPLSAPO30XS silicone oil-immersion objective (NA 1.05) with 405, 488, 561 and 640 nm lasers, and a Leica Stellaris 8 confocal microscope with the objectives HC PL APO 10x / 0.40 CS2, HC PL APO 20x / 0.75 CS2, HC PL APO 40x / 1.30 Oil CS2 and HC PL APO 63x / 1.40 OIL CS2 and a white-light laser.

### Chemicals and reagents

Sodium dodecahydro-closo-dodecaborate was purchased from Katchem (Cat. no. 257) and used without further purification. 2-Hydroxypropyl-γ-cyclodextrin was obtained from Cyclolab (Cat. no. 38), Cyclodextrin Shop (Cat. no. CDexG-075), or Sigma Aldrich (Cat. no. 779229). Fluorophore-conjugated secondary antibody Fab fragments were purchased from Jackson ImmunoResearch. The primary antibodies used are listed in the table below.

### Primary antibodies

| **Vendor** | **Catalog Number** | **Species** | **Protein** |
|---|---|---|---|
| Abcam | ab86734 | Ms | Pan-CK |
| Abcam | ab104224 | Ms | NeuN |
| Abclonal | A11683 | Rb | Na<sup>+</sup>/K<sup>+</sup>-ATPase |
| Abclonal | A19607 | Rb | Vimentin |
| Abclonal | A19018 | Rb | CD4 |
| Abclonal | A2115 | Rb | CD45 |
| Abclonal | A22219 | Rb | CD8A |
| Abclonal | A19017 | Rb | CD3e |
| Abclonal | A11217 | Rb | ATP5A1 |
| Abclonal | A20483 | Rb | CTIP2 |
| Abclonal | A20824 | Rb | TROP2 |
| Invitrogen | 13-0300 | Rt | GFAP |
| Abclonal | A19058 | Rb | GFAP |
| Miltenyi Biotec | 130-128-743 | Hu | EpCAM |
| Novus Bio | NB300-143 | Rb | GAP-43 |
| Progen | 690001 | Ms | ACTA2/αSMA |
| SYSY | 347 003 | Rb | SOX2 |
| Sigma | A5316 | Ms | ACTB |
| Invitrogen | PA1-933 | Rb | PVALB |
| DSHB | 12C6c | Ms | Flag tag |
| Jackson ImmunoResearch | 300-005-240 | Rb | His tag |

### Human and mouse tissues

All experimental procedures were approved by the Animal Research Ethics Committee of the Chinese University of Hong Kong (CUHK) and were performed in accordance with the Guide for the Care and Use of Laboratory Animals. Adult male C57BL/6 mice were utilized. These mice were housed in a temperature-controlled environment (22-23 °C) at <70% relative humidity with a 12-hour light-dark cycle and unrestricted access to a standard mouse diet and water in the Laboratory Animal Service Center of CUHK. Tissues were perfusion-formaldehyde-fixed and collected by post-mortem dissection. The research was approved by the CUHK ethics committee (AEEC number 20-287-MIS).

Human tissue samples were obtained from expired clinical blocks slated for disposal. These materials were cleared for discard due to inventory surpluses, extended archival duration, or the demise of the source patients. Ethics approvals were obtained prior to the study from the Joint Chinese University of Hong Kong-New Territories East Cluster Clinical Research Ethics Committee (approval number 2023.407), the Research Ethics Committee (Kowloon Central / Kowloon East) (approval number KC/KE-23-0146/ER-2), and the University of Hong Kong / Hospital Authority Hong Kong West Cluster Institutional Review Board (approval number UW 24-291).

The fixed human neuronal organoids were a kind gift from Ms Maggie Wong, Max Planck Institute for Psycholinguistics, Nijmegen, The Netherlands. The 4% paraformaldehyde-fixed organoids were stored in PBS at room temperature for 2 years before being gifted to the authors.

### Protein M cloning, expression and purification

The Protein M coding sequence was gene-synthesized and subcloned between the NdeI and XhoI sites of pET22b (a recombinant construct encoding a His-tagged Protein M). The DNA and protein sequences were provided in **Supp Table 2.** The plasmid was transformed into E. coli BL21(DE3), and transformants were plated on LB agar with 30 µg/mL ampicillin, incubated overnight at 37°C (plates upside down). For pilot expression, single colonies were inoculated into 4 mL LB + 30 µg/mL ampicillin and grown at 37°C to OD600 = 0.6–0.8, then induced with IPTG to 0.5 mM. Cultures were incubated at 20°C for 16 h followed by 37°C for 4 h (no-IPTG culture processed in parallel). Cell expression/solubility were checked by SDS-PAGE. For preparative expression, selected high-expressing clones were transferred into 2 L LB + 30 µg/mL ampicillin and grown in shake flasks; cells were harvested by centrifugation at 6000 rpm for 20 min at 4°C. Pellets were resuspended in lysis buffer (50 mM Tris, 300 mM NaCl, 0.1% Triton X-100, pH 8.0) and disrupted by ultrasonic homogenization, then centrifuged for 30 min at 12,000 rpm, 4°C. The supernatant was incubated at 80°C for 30 min and centrifuged again for 30 min at 12,000 rpm, 4°C; the clarified lysate was applied to a 5 mL Ni-NTA column equilibrated with binding buffer (50 mM Tris, 300 mM NaCl, pH 8.0). The column was washed twice with 2 column volumes of wash buffer (50 mM Tris, 300 mM NaCl, 20/50 mM imidazole, pH 8.0) and eluted with 1 column volume of elution buffer (50 mM Tris, 300 mM NaCl, 500 mM imidazole, pH 8.0). Target-containing wash fractions (identified by SDS-PAGE of washing fractions) were pooled, dialyzed into storage buffer (50 mM Tris, 300 mM NaCl, pH 8.0), concentrated, filter-sterilized, dispensed as 1 mL/vial (0.7 mg/mL; total 1.4 mg), lyophilized, and stored at −80°C; final samples were analyzed by SDS-PAGE and Western blot.

### Primary antibody blocking with pM

The amount of primary antibody was predetermined according to the INSIHGT+ staining instructions. The required amount of protein M (pM) was calculated based on the molar quantity of the primary antibody, with pM-to-antibody molar ratios ranging from 1:1 to 10:1, as optimized experimentally. To promote homogeneous formation of primary antibody–pM complexes, the primary antibody was initially mixed with 2× INSIHGT buffer A, with the buffer volume adjusted to achieve a final concentration of 1× in the antibody–pM mixture. INSIHGT buffer A temporarily inhibited antibody–pM binding during the initial mixing step. Subsequently, the calculated amount of pM was added to the antibody-containing solution and gently mixed to ensure uniform distribution. After adding pM, 1× INSIHGT buffer B was added at twice the volume of the initially added 2× INSIHGT buffer A to reverse the inhibitory effect and initiate antibody–pM complex formation. The mixture was gently mixed and incubated at room temperature for 20 min to facilitate complex formation. The resulting primary antibody–pM complexes were subsequently used for INSIHGT+ staining.

### Antibody and Lectin penetration analysis

After 3D immunostaining of intact tissue volumes, we imaged the whole tissue with light-sheet fluorescence microscopy, taking care to capture the tissue edges. We then segmented the tissue volume contour and performed a Euclidean distance transformation on every voxel within the tissue to the nearest tissue surface. The images were adjusted using linear contrast stretching (no non-linear or spatially varying intensity transformation). We used the same imaging parameters and intensity μthresholds for each lectin group for fair comparison. We then compared the corresponding distance transformation map with the contrast-adjusted images to generate the intensity-over-depth plots. To isolate the shape of the depth-dependent signal profile, invariant to global brightness differences, we computed the signal-weighted cumulative distribution function of fluorescence intensity across the penetration distance by

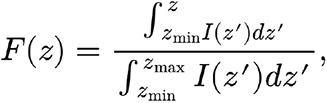

which is monotonic non-decreasing from 0 to 1 across the penetration distance z.

### Anti-rabbit nanobody (TP897) cloning, expression, and purification

pTP955, containing the 3× cysteine version of the nanobody TP897, was a gift from Dirk Görlich (Addgene plasmid # 104164; n2t.net:104164; RRID:Addgene_104164). Protein expression and purification were carried out as described previously, with fluorophore labeling using maleimides immediately after protein purification. The fluorophore-conjugated nanobodies were stored at 4 °C for up to 6 months.

### General protocol for conjugating fluorophores to proteins using NHS ester chemistry

NHS ester fluorescent dyes were dissolved in anhydrous DMSO to prepare 10 mM stock solutions, protected from light and moisture. For long-term storage, the dye stocks were aliquoted into tightly sealed tubes, additionally wrapped with Parafilm, and stored at -20°C in the dark. Before use, dye stocks were equilibrated to room temperature for approximately 15 min before opening to minimize moisture absorption and subsequent hydrolysis. The antibody or other protein solutions were concentrated to 2-5 mg/mL using Amicon® Ultra centrifugal filter devices (Millipore). The high protein concentration was critical for conjugation efficiency. The pH of the concentrated protein solutions was adjusted to pH 8.0-8.5 using sodium bicarbonate to a final concentration of 100 mM. NHS ester dyes were subsequently added at dye-to-protein molar ratios of 5:1 to 10:1, with the optimal ratio determined experimentally. The reaction mixtures were gently mixed and incubated overnight at 4°C in the dark. Following conjugation, unreacted fluorescent dyes were removed by washing 2 to 3 times with PBS using the same centrifugal filter devices at 10,000 × g for 5-10 min per wash, until the filtrates became visibly colorless. The retained conjugates were adjusted to approximately 1 mg/mL with PBS and recovered by inverting the filter devices into clean collection tubes and centrifuging at 12,000 × g for 5 min. The recovered fluorescently labeled antibodies or proteins were stored at 4°C, protected from light until further use, and are stable for at least a year.

### FKBP-Nb-Nb-FRB and Nb-FKBP proteins cloning, expression, and purification

Sequences of both proteins were provided in **Supp Table 2.** The FKBP-Nb-Nb-FRB coding sequence (His-tagged) was gene-synthesized and cloned into an IPTG-inducible expression plasmid (pET22b(+)) and transformed into E. coli Rosetta(DE3); after heat shock at 42 °C, transformants were plated on LB agar containing 50 µg/mL ampicillin and 34 µg/mL chloramphenicol and incubated at 37 °C. For expression screening, single colonies were grown in the same selective LB medium at 37 °C to OD600 = 0.6, induced with IPTG to 0.5 mM, and cultured either at 20 °C overnight or at 37 °C for 6 h (no-IPTG culture as negative control). Cells were collected by centrifugation at 4000 rpm for 10 min, resuspended in buffer A (1×PBS, pH 7.4), and lysed by ultrasonication; lysates were centrifuged and the supernatant and pellet fractions analyzed, with pellets resuspended in buffer B (8 M urea, 50 mM Tris-HCl, 300 mM NaCl, pH 8.0). For preparative expression, cultures (LB with the same antibiotics) were induced at OD600 = 0.6 with 0.5 mM IPTG, grown at 20 °C overnight, and then harvested. For purification, cell pellets were resuspended in buffer C (50 mM Tris, 300 mM NaCl, 0.1% Triton X-100, pH 8.0), sonicated, and clarified by centrifugation; the supernatant was applied to a Ni-NTA column equilibrated with binding buffer (50 mM Tris, 300 mM NaCl, pH 8.0), loaded and collected flow-through, then washed with binding buffer and with washing buffer (50 mM Tris, 300 mM NaCl, 20/50 mM imidazole, pH 8.0) and eluted with elution buffer (50 mM Tris, 300 mM NaCl, 500 mM imidazole, pH 8.0). Fractions were examined by 12% SDS-PAGE (5% stacking) and identity was verified by Western blot using mouse anti-His primary and goat anti-mouse secondary antibodies with TMB detection. Pooled elution fractions were dialyzed into storage buffer (50 mM Tris, 300 mM NaCl, pH 8.0), concentrated, filter-sterilized, aliquoted (1 mL/tube), and stored at −80 °C; total yield was 1.74 mg (0.87 mg/mL, 2 mL).

Nb-FKBP (His-tagged fusion) was gene-synthesized and cloned into an IPTG-inducible pET-22b(+) expression vector between NdeI and XhoI sites and transformed into *E. coli* Rosetta(DE3) cells. After 42 °C heat shock, transformants were plated on LB agar containing 50 µg/mL ampicillin and 34 µg/mL chloramphenicol and incubated at 37 °C. For expression screening, single colonies were grown in selective LB at 37 °C to OD600 = 0.6, induced with IPTG to 0.5 mM, and incubated either at 20 °C overnight or at 37 °C for 6 h (no IPTG as a negative control). Cells were harvested at 4000 rpm for 10 min, resuspended in buffer A (1× PBS, pH 7.4), and lysed by ultrasonication; lysates were centrifuged, and soluble and insoluble fractions were analyzed by SDS-PAGE (pellets were resolubilized in buffer B: 8 M urea, 50 mM Tris-HCl, 300 mM NaCl, pH 8.0). For preparative expression, induced cultures (0.5 mM IPTG; 20 °C overnight) were harvested and pellets resuspended in buffer C (50 mM Tris, 300 mM NaCl, 0.1% Triton X-100, pH 8.0), sonicated, and clarified. The supernatant was purified on Ni-NTA resin: equilibrated with binding buffer (50 mM Tris, 300 mM NaCl, pH 8.0), loaded (collecting flow-through), washed with binding buffer, washed with washing buffer (50 mM Tris, 300 mM NaCl, 20/50 mM imidazole, pH 8.0), and eluted with elution buffer (50 mM Tris, 300 mM NaCl, 500 mM imidazole, pH 8.0). Elution fractions were assessed by SDS-PAGE (12% resolving/5% stacking) and Western blot (mouse anti–His primary; goat anti-mouse secondary; TMB detection). Purified protein was dialyzed into storage buffer (50 mM Tris, 300 mM NaCl, pH 8.0), concentrated, filter-sterilized, aliquoted (1 mL/tube), and stored at −80 °C; final yield was 1.0 mg (1.0 mg/mL), purity >90%.

### Same-species multiplex staining experiments

#### General protocol

We used 2 mm × 5 mm × 5 mm fresh formalin-fixed human or mouse colon tissues (depending on availability) for experiments. Rabbit anti-Na^+^/K^+^-ATPase (Abclonal) and rabbit anti-VIM (Abclonal) were used for staining and crosstalk testing, with Na^+^/K^+^-ATPase and VIM assigned to Alexa Fluor 647 (or similar) and Alexa Fluor 594 (or similar), respectively. Following the INSIHGT method, the tissue was delipidated and pre-incubated in 1× INSIHGT buffer A solution (0.25 M Na_2_B_12_H_12_ in 1x PBS) and then stained in 200 µl staining solution containing 10 µg/ml each of primary antibody-secondary protein complexes and 5 µM DAPI / SBEβCD complex. Staining proceeded at room temperature (20–25 °C) for 3 days, then was incubated in 1× INSIHGT buffer B, washed with PBS, cleared with BABB, and imaged. The following text details primary antibody-secondary protein complex preparation. In general, 2 µl of each primary antibody (stock concentration adjusted to 1mg/ml) was mixed with 2 µl of each secondary protein (stock concentration adjusted to 1mg/ml) in 20 µl PBS. The incubation was allowed to proceed at room temperature for 20 minutes, after which 1 µl of rabbit non-specific IgGs (Invitrogen, 10500C, pre-diluted to 1 mg/ml) was added as quenchers, and the reaction was incubated for another 20 minutes. The two pre-complexed antibodies were then mixed, bringing the total volume to 42 µl. Then, 2× INSIHGT buffer A stock (100 µl) and PBS (58 µl) were added to constitute the final staining solution.

#### Fab precomplexation

Fc-specific Goat anti-Rabbit Fab fragments were used (AlexaFluor 647-labeled Fab: Jackson ImmunoResearch, cat no. 111-607-008; AlexaFluor 594-labeled Fab: Jackson ImmunoResearch, cat no. 111-587-008).

#### Nb (TP897) precomplexation

In-house produced AlexaFluor 647- and AlexaFluor 594-conjugated anti-rabbit nanobodies (TP897, 3x cysteine variant) were used.

#### Commercial Nb precomplexation

Camelid single-domain antibodies (sdAbs) FluoTag x4 (NanoTag Biotechnologies cat no. N2404-AF568-S and N2404-AF647-S) were used.

#### AlphaThera protein G precomplexation with photocrosslinking and epitope detection

AlphaThera oYo-Link® His12 Tag and oYo-Link® Flag Tag (DYKDDDDK) were used to complex the rabbit primary antibodies separately, then irradiated with 6W 365 nm UV light for photocrosslinking using AlphaThera’s LED Photo-Crosslinking Device. The resulting complexes were used in staining. After the INSIHGT protocol, the tissue was further stained with AlexaFluor 647-conjugated anti-His-tag antibodies and AlexaFluor 594-conjugated anti-Flag tag antibodies. The anti-His tag antibodies (Jackson ImmunoResearch 300-005-240) and anti-Flag tag antibodies (DSHB 12C6c) were obtained as unconjugated antibodies, and fluorophore conjugation was performed in-house using NHS ester chemistry.

#### Nb-FKBP precomplexation and chemically induced FKBP domain homodimerization

Purified Nb-FKBP were conjugated to fluorophores using NHS ester chemistry and incubated with the primary antibodies separately at room temperature for 20 minutes to form a pre-complex. Afterward, 100 nM of FK1012 was added to the mixture and incubated for an additional 20 minutes, before mixing the pre-complexed antibodies and INSIHGT buffer for staining.

#### FKBP-Nb-Nb-FRB precomplexation and chemically induced FKBP domain heterodimerization

Purified FKBP-Nb-Nb-FRB was conjugated to fluorophores using NHS ester chemistry and incubated separately with the primary antibodies at room temperature for 20 minutes to form a pre-complex. Afterward, 100 nM of rapamycin was added to the mixture and incubated for an additional 20 minutes, before mixing the pre-complexed antibodies with INSIHGT buffer for staining.

#### FlexAble precomplexation

Primary antibody labeling was performed as directed by the FlexAble 2.0 kit instructions (KFA509 for CoraLite® Plus 594 and KFA503 for CoraLite® Plus 647), except that 1 mg/ml rabbit non-specific IgGs were used in place of the provided quencher solution.

#### FlexAble-HRP fluorophore conjugation and precomplexation

FlexAble-HRP 2.0 protein (KFA005) was concentrated to 2-3 mg/ml and conjugated to AlexaFluor 647 and AlexaFluor 594 using NHS ester chemistry. The fluorophore-conjugated proteins were purified using ultracentrifugal filters, adjusted concentration to 1 mg/ml, and then used as directed by the usual fluorophore-conjugated FlexAble 2.0 kit instructions, except that 1 mg/ml rabbit non-specific IgGs were used in place of the provided quencher solution.

### Same-species multiplex crosstalk image analysis

We extracted the Na^+^/K^+^-ATPase (ch1) and vimentin (ch2) immunostaining channels from a mid-slice of the 3D image stack and combined them into a dual-channel 16-bit TIFF image. The image was denoised using a Gaussian filter with sigma = 1, and pixels in each channel with intensity >256 were analyzed. We obtained the raw absolute Pearson correlation coefficient, |*r*|_raw_, by correlating across all pixels in the mid-stack image. We performed scatter plot analysis by plotting each pixel’s ch1 intensity against its ch2 intensity.

To emulate standard channel-wise linear contrast adjustment, we applied an ImageJ-style brightness and contrast window adjustment independently to each channel, resulting in clipped, linearly rescaled intensities in [0, 1]. A custom-written script scans all combinations of window parameters to obtain the lowest Pearson correlation coefficient, representing the best attempt to de-crosstalk the image by linear contrast adjustment, and the result is reported as |*r*|_best_.

### Synthesis of 1,7,9-trihydroxylated *closo*-dodecaborate

Na_2_B_12_H_12_ (15 g) was dissolved in deionized water (100 mL) in a 500 mL flask. Under ice-bath cooling, 98% H_2_SO_4_ (100 mL) was added slowly. The resulting mixture was stirred at 110 °C for 3 days with the side arm opened.

After cooling to room temperature, the reaction mixture was poured into water (300 mL) and stirred until homogeneous. CaCO_3_ (∼180 g) was added in small portions to neutralize the residual sulfuric acid. The addition rate and stirring speed were carefully controlled to prevent vigorous effervescence and bumping caused by rapid CO_2_ evolution. The suspension was stirred for 30 min until no further gas evolution was observed.

The suspension was centrifuged multiple times, and the precipitates were discarded. The pH of the resulting supernatant was monitored using pH test strips. The solution was then concentrated to 400 mL by heating, followed by the addition of Ba(OH)_2_·8H_2_O (∼3.15 g). After stirring for 15 min, the mixture was centrifuged again to remove the solid residues. Subsequently, Na_2_CO_3_ (∼1.5 g) was added to the solution and stirred for 15 min. The mixture was filtered through a sintered glass funnel to afford a clear filtrate. The final pH was checked and adjusted to neutral (pH = 7) by carefully adding dilute HCl.

The solution was heated to evaporate the solvent until the solids were fully precipitated. After cooling to room temperature, deionized water (5-10 mL) was added, and the mixture was heated to redissolve the majority of the solids. Upon cooling back to room temperature, an excess of cold EtOH was added to achieve an EtOH/H_2_O > 5/1. The resulting suspension was stirred thoroughly and centrifuged to afford Na_2_B_12_H_9_(OH)_3_·xH_2_O (x=0,1,2,3) as a white solid. The product was dried and weighed (∼12 g). To maximize yield, the supernatant obtained after centrifugation can be concentrated to dryness, and the residue can be subjected to multiple re-precipitation steps using EtOH/H_2_O (10/1) to yield another crop of product.

^1^H NMR (500 MHz, DMSO-*d_6_*): δ = 0.54-1.46 (m, 9H, B*H*). ^11^B{^1^H} NMR (160 MHz, DMSO -*d_6_*): δ = 0.88 (3B, *B*OH), -18.49 (3B), -20.84 (3B), -24.95 (3B). HRMS (ESI): Theoretical Mass [M+Na]^+^ 259.16639, Experimental Mass [M+Na]^+^ 259.16641.

### Synthesis of 1-hydroxylated *closo*-dodecaborate and 1,7-dihydroxylated *closo*-dodecaborate

The synthesis was performed similarly to that of the 1,7,9-trihydroxylated derivative, except that the synthetic reaction conditions were modified to 90 °C for 45 minutes for Na_2_B_12_H_11_(OH) (δ = 6.9 ppm, DMSO), and 90 °C for 90 minutes for Na_2_B_12_H_10_(OH)_2_ (δ = 3.4 ppm, DMSO). These ^11^B NMR data match those reported in Hawthorne’s work^40^. Purification was essentially the same as for the trihydroxylated *closo*-dodecaborate.

### DNA and RNA stability test in the presence of decolorization chemicals

λ phage genomic dsDNA and MS2 bacteriophage genomic ssRNA were incubated in 10 mM decolorization chemicals to be screened at room temperature (20-25 °C) for 24 hours, or the INSIHGT+ HUPA formula at 37°C for 24 hours, before proceeding to analysis of integrity by agarose gel electrophoresis, qPCR or RT-qPCR as appropriate.

#### Integrity analysis by agarose gel electrophoresis

Nucleotide integrity was analyzed by 1% agarose gel electrophoresis in 1×TBE buffer, stained with Super GelRedTM, and run at 120V for 30 minutes. Gel images were acquired with a Bio-Rad Gel Doc EZ imager.

#### Integrity analysis by qPCR and RT-qPCR

DNA and RNA integrity were cross-examined by qPCR using TB Green® Premix Ex Taq™ (Tli RNaseH Plus) for DNA samples, or by RT-qPCR using One-Step TB Green® PrimeScript™ RT-PCR Kit II (Perfect Real Time) for RNA samples, according to the manufacturer’s instructions. Briefly, the PCR cycle was programmed as follows: (1) 95°C, 1 minute; (2) 95°C, 5 seconds, 60°C, 30 seconds, for 45 cycles; (3) followed by a melting curve analysis at a 0.1°C/second ramping rate ranging from 50°C to 95°C. A 30-minute incubation at 42 °C was added before PCR initiation for one-step reverse transcription. HUP-treated nucleotide samples were diluted 10-fold in nuclease-free water to avoid chemical inhibition. All reactions were detected, and Ct values were called with the default threshold using the QuantStudio™ 7 Pro Real-Time PCR System (Thermo Fisher Scientific). Primer specificity was verified using NCBI BLAST to avoid non-specific amplification. Information on primers used is listed in **Supp Table 3**.

### Photobleaching test with white light LED

A freshly perfusion-fixed whole adult mouse brain was obtained and bisected into hemispheres. Both hemispheres were dehydrated with a graded methanol series, delipidated with a dichloromethane/methanol mixture, and cleared in BABB. The control hemisphere was kept in BABB at 4 °C in a dark refrigerator. Meanwhile, the hemisphere to be photobleached was placed in fresh BABB in a custom-machined aluminum block, which was then placed on top of crushed ice in a refrigerator. Photobleaching was performed by laying a white light LED array (Fiveray M40 adjustable photography LED light) on top of the aluminum block, and 20 W 5,200 K light was shone onto the sample for 12 hours, with closed-loop temperature monitoring to ensure the temperature stayed below 4 °C at all times and the ice was not completely melted at the end of the photobleaching experiment. The tissues were then retrieved, rehydrated through graded methanol, and total RNA was extracted using a QIAGEN RNeasy Universal kit, and analyzed on an Agilent Bioanalyzer system.

### HUPA solution preparation and tissue decolorization

We prepared HUPA solution by adding 15-crown-5 to methanol to a final concentration of 100 mM, then sequentially adding H_2_O_2_, urea, sodium perborate, and NH_4_OAc to final concentrations of 15 mM, 15 mM, 15 mM, and 10 mM, respectively. Intact tissue decolorization was performed by washing delipidated tissues in methanol three times for 15 minutes each, followed by overnight incubation at 37°C in at least 3× their tissue volume of HUPA solution at 37 °C, with optional gentle agitation, for up to 24 hours or overnight. The decolorized tissues were then washed two times in methanol, two times in 1x PBS at room temperature (3 times for 15 minutes each) and proceeded to INSIHGT+ staining.

### Obtaining human colon mucosa rolls for tissue clearing

A 1 cm x 2 cm human colon tissue was cut, and the mucosa was carefully dissected along the submucosa plane. The mucosa layer (approximately 1-2 mm-thick) was carefully flattened by further dissecting any submucosal tissues that led to mucosal folds, rolled, and compacted inside a microcentrifuge tube. The mucosa was then fixed in 50% methanol for 24 hours at room temperature before proceeding to tissue clearing experiments.

### Tissue clarity quantification from smartphone photography

Cleared tissues were placed in a 1 cm x 1 cm x 1 cm glass container and fully submerged in the refractive index homogenization agent. Under well-lit conditions (4000–6000 lumens), a smartphone (Apple Inc., iPhone 15) was used to capture the tissue laid on top of a 1 mm-line-width black cross grid on a white paper background. Comparing the black-and-white contrast along the cross edge with and without tissue overlay provides the basis for quantitatively assessing tissue clarity.

In detail, the sRGB photographs were manually segmented to identify the usable container (*U*), tissue boundary (*T*), and the edges of the underlying black crosses marked by a polyline (covered or not covered by the cleared tissue). The sRGB image was then converted to linear-light luminance *Y* = 0.2126*R* + 0.7152*G* + 0.0722*B* and analyzed in image pixel units. The baseline control domain was obtained by the set *C* = *U* \ *T*, and both *C* and *T* were eroded by two pixels to avoid fuzzy data at the tissue boundary. At each location *l*, we inferred a black-to-white-directed unit normal *n̂* from exposed edges. Contrast was calculated as 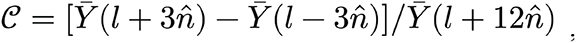, with intensities averaged over -3 to +3 pixels perpendicular to the normals (i.e., along the cross edge) using bilinear interpolation. The non-tissue-covered regions within the domain *C* provide the baseline contrast *C*_baseline_, and those covered by the tissue provide the data assessing tissue clarity *C*_tissue_ over domain *T*. The final normalized clarity at the sample level was obtained as an edge-length-weighted sample mean 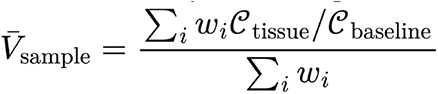 where *w_i_* is the edge length at location index *i*.

### Whole-brain WFA^+^ perineuronal net imaging, registration, and quantification

6 adult male mouse brains (age 36-42 weeks) were obtained by perfusion paraformaldehyde fixation and processed using the INSIHGT+ protocol with added 2mM Galβ(1-4)-Glc-β-MP during WFA staining. Alexa Fluor 647-conjugated WFA was prepared using the above-stated NHS ester chemistry on unconjugated WFA (Vector Laboratories, L-1350-5). The stained and cleared brains were imaged using mesoSPIM v5.1 at 1.6x magnification with a near-isotropic sampling (5.19 µm lateral pixel size and 5 µm axial pixel size).

The images were registered to the 25 µm Allen Mouse Brain Atlas using brainreg, implemented in Windows Subsystem for Linux Ubuntu command-line interface. After all whole mouse brain images were registered, WFA^+^ cells were segmented using ilastik by pixel classification based on sigma = 1.6, 2.5, 5, and 10 features (intensity, edges, and texture). We trained the classifier on one mouse brain’s data and applied it to the other five samples. These WFA^+^ cells were then cross-correlated with the Allen Mouse Brain Atlas annotations to obtain regional cell-count statistics (mean count with standard deviations per region) and mean cell-density (per mm^3^ of registered brain region volume). If a sample region has a registered volume of zero (e.g., due to cut-off during dissection), that region is excluded from analysis to prevent artifactual zero counts.

### TROP2 polarized expression analysis and 3D vs 2D analytical comparison

The raw confocal volume was downsampled and isotropized. We then segmented the 3D image volume for cells using Cellpose-SAM with a custom-trained model, and obtained the stroma mask using a custom-trained U-Net++ neural network with an encoder depth of 7.

After obtaining the cell label masks and stromal mask (∑) on the downsampled image, we defined the base of each cell as the closest point to the stromal mask surface. To define each cell’s basal face, we computed the Euclidean distance transform (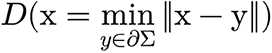) from the stromal boundary, followed by Gaussian smoothing; we then differentiated the distance field to yield an outward unit normal field 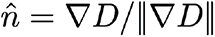 on the stromal surface. The per-cell basal direction *b̂* is the mean of –*n̂* over the cell’s stroma-adjacent membrane. By solving the Laplace equation 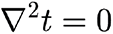 with Dirichlet conditions *t* = 0 on the basal boundary, and *t* = 1 on the apical boundary, we generated a smooth apicobasal coordinate *t* ∈ [0,1] that is robust to local membrane irregularity. We then used the segmented membrane mask, obtained by morphological erosion and subtraction.

To define a basal polarity index (BPI), we quantified polarity as the negative Pearson correlation between the apicobasal coordinate and marker intensity over the cell membrane masks, i.e., *BPI* = – *ρ*(*t*,*I*), so positive values denote basal and negative values apical enrichment. Because BPI is a correlation over many voxels (median shell N = 3,147 from this dataset), it is bounded, dimensionless, and comparable across cells of different sizes and brightness. We repeated the same procedure for WGA as an assumed unpolarized membrane label to serve as the null. We called a cell polarized only if |BPI_TROP2_| > 95th percentile of |BPI_WGA_| (0.636), allowing realistic staining-based calibration on the same dataset.

For 2D sampling, we sampled 10 optical sections at random and performed the above analyses in the 2D analog manner (distance transformation from stromal perimeter, solving the 2D Laplace equation on a 4-neighbor lattice to define the apicobasal axis, and obtaining the membrane shell as a planar annulus. We included only cells passing 3D quality control, and measured only cross-sections above a minimum area. As a cell can appear in several sampled z-slices, the result set 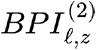 was summarized by per-cell mean and within-cell slice-to-slice SD (for the 323 cells sampled in two sections), allowing sensitivity analysis of slice positioning. The two dimensionalities were compared at the level of the pooled distributions (SD, bootstrap mean and 95% CI, and polarized/basolateral fractions under the shared threshold), per-cell concordance (Pearson ϱ, sign agreement among 3D-polarized cells, and three-way basal/apical/flat class agreement), and within-cell dispersion across slices.

## Authors contributions

Conceived the ideas: HML. Performed the experiments: LCZ, BTYW, BPSP, CH: performed the experiments. Clinical study supervision: JJXL and HML. Supervision and Funding acquisition: HML. Writing: LCZ and HML.

## Acknowledgements

We thank Ms Carmen Chan and Dr Cathy Chan for administrative support in this project. This research is supported by a Croucher Innovation Award by the Croucher Foundation, a Direct Grant for research by the Faculty of Medicine, CUHK, and a Passion for Perfection programme by the Faculty of Medicine.

## References

1. Ueda, H. R. et al. Tissue clearing and its applications in neuroscience. Nat Rev Neurosci 21, 61–79 (2020).

2. Molbay, M., Kolabas, Z. I., Todorov, M. I., Ohn, T. & Ertürk, A. A guidebook for DISCO tissue clearing. Molecular Systems Biology 17, MSB20209807 (2021).

3. Zhan, Y., Wu, H., Liu, L., Lin, J. & Zhang, S. Organic solvent-based tissue clearing techniques and their applications. J Biophotonics 14, e202000413 (2021).

4. Zhao, J., Lai, H. M., Qi, Y., He, D. & Sun, H. Current Status of Tissue Clearing and the Path Forward in Neuroscience. ACS Chem Neurosci 12, 5–29 (2021).

5. Liu, X. et al. Recent progress on the organoids: Techniques, advantages and applications. Biomed Pharmacother 185, 117942 (2025).

6. Makesh, K. Y. et al. A concise review of organoid tissue engineering: Regenerative applications and precision medicine. Organoids 4, 16 (2025).

7. Liu, J. T. C. et al. Harnessing non-destructive 3D pathology. Nat Biomed Eng 5, 203–218 (2021).

8. Jing, D. et al. Tissue clearing of both hard and soft tissue organs with the PEGASOS method. Cell Res 28, 803–818 (2018).

9. Choi, S. W., Guan, W. & Chung, K. Basic principles of hydrogel-based tissue transformation technologies and their applications. Cell 184, 4115–4136 (2021).

10. Richardson, D. S. & Lichtman, J. W. Clarifying Tissue Clearing. Cell 162, 246–257 (2015).

11. Tian, T., Yang, Z. & Li, X. Tissue clearing technique: Recent progress and biomedical applications. J Anat 238, 489–507 (2021).

12. Mai, H. & Lu, D. Tissue clearing and its applications in human tissues: A review. View (Beijing)5, (2024).

13. Yau, C. N. et al. Principles of deep immunohistochemistry for 3D histology. Cell Rep Methods 3, 100458 (2023).

14. Liu, A. K. L., Lai, H. M., Chang, R. C.-C. & Gentleman, S. M. Free of acrylamide sodium dodecyl sulphate (SDS)-based tissue clearing (FASTClear): a novel protocol of tissue clearing for three-dimensional visualization of human brain tissues. Neuropathol Appl Neurobiol 43, 346–351 (2017).

15. HYBRiD: a simple method for clearing and visualizing mammalian bodies. Nat Methods 19, 416–417 (2022).

16. Yun, D. H. et al. Uniform volumetric single-cell processing for organ-scale molecular phenotyping. Nat Biotechnol 43, 2031–2042 (2025).

17. Kim, S.-Y. et al. Stochastic electrotransport selectively enhances the transport of highly electromobile molecules. Proc Natl Acad Sci U S A 112, E6274–83 (2015).

18. Ku, T. et al. Elasticizing tissues for reversible shape transformation and accelerated molecular labeling. Nat. Methods 17, 609–613 (2020).

19. Park, J. et al. Integrated platform for multiscale molecular imaging and phenotyping of the human brain. Science 384, eadh9979 (2024).

20. Yu, T., Zhu, J., Li, D. & Zhu, D. Physical and chemical mechanisms of tissue optical clearing. iScience 24, 102178 (2021).

21. Shariati B K, B., et al. Method for tissue clearing: temporal tissue optical clearing. Biomed Opt Express 13, 4222–4235 (2022).

22. Tuchin, V. V. et al. Light propagation in tissues with controlled optical properties. J Biomed Opt 2, 401–417 (1997).

23. Yau, C. N. et al. INSIHGT: an accessible multi-scale, multi-modal 3D spatial biology platform. Nat Commun 15, 10888 (2024).

24. Wong, B. T. Y. et al. Superchaotropic Stabilization of Monomeric Protein States. Biomacromolecules 27, 1138–1149 (2026).

25. Susaki, E. A. et al. Versatile whole-organ/body staining and imaging based on electrolyte-gel properties of biological tissues. Nat Commun 11, 1982 (2020).

26. Yagisawa, S., Tanimori, H. & Kitagawa, T. Determination of an antibody-antigen binding constant by enzyme immunoassay and a theory for analysis of competitive binding of two ligands to heterogeneous receptor. J Biochem 99, 793–802 (1986).

27. Zhuang, G., Katakura, Y., Omasa, T., Kishimoto, M. & Suga, K. Measurement of association rate constant of antibody-antigen interaction in solution based on enzyme-linked immunosorbent assay. J Biosci Bioeng 92, 330–336 (2001).

28. Lin, S., Shih-Yuan Lee, A., Lin, C.-C. & Lee, C.-K. Determination of binding constant and stoichiometry for antibody-antigen interaction with surface plasmon resonance. Curr. Proteomics 3, 271–282 (2006).

29. Grover, R. K. et al. A structurally distinct human mycoplasma protein that generically blocks antigen-antibody union. Science 343, 656–661 (2014).

30. Hui, J. Z., Tamsen, S., Song, Y. & Tsourkas, A. LASIC: Light Activated Site-Specific Conjugation of Native IgGs. Bioconjug Chem 26, 1456–1460 (2015).

31. Li, J., et al. Multivalent linkers used for antibody labeling. World Patent (2024).

32. Kley, N. Chemical dimerizers and three-hybrid systems: scanning the proteome for targets of organic small molecules. Chem Biol 11, 599–608 (2004).

33. Wong, A. Y. H., et al. Volumetric Cyclic Immunofluorescence for 3D Spatial Profiling of Immune Structures in Human FFPE Tissue. bioRxiv (2026) doi:10.64898/2026.05.17.725158.

34. Sheng, K., et al. High-plex protein imaging across thick tissue by synchronized amplification. bioRxiv (2026) doi:10.64898/2026.10.12.757405.

35. Brooks, S. A. Lectin Histochemistry: Historical Perspectives, State of the Art, and Future Directions. Methods Mol Biol 2566, 65–84 (2023).

36. Chow, N. K. N., et al. COLOR-3D: a versatile tool for revealing novel 3D histological features. bioRxiv (2026) doi:10.64898/2026.05.24.725631.

37. Barba-Bon, A. et al. Carba-closo-dodecaborates as Superchaotropic Anions. Chemistry 32, (2026).

38. Nelson, Y. A. et al. Vertex Differentiation Strategy for Tuning the Physical Properties of -Dodecaborate Weakly Coordinating Anions. Inorg Chem 62, 15084–15093 (2023).

39. Wang, Y. et al. Vertex Engineering of the Dodecaborate-Based Broadband Membrane Carriers. Inorg Chem 64, 20560–20566 (2025).

40. Peymann, T., Knobler, C. B. & Hawthorne, M. F. A study of the sequential acid-catalyzed hydroxylation of dodecahydro-closo-dodecaborate(2-). Inorg Chem 39, 1163–1170 (2000).

41. Tainaka, K. et al. Chemical Landscape for Tissue Clearing Based on Hydrophilic Reagents. Cell Rep 24, 2196–2210.e9 (2018).

42. Tainaka, K. et al. Whole-body imaging with single-cell resolution by tissue decolorization. Cell 159, 911–924 (2014).

43. Zhao, S. et al. Cellular and Molecular Probing of Intact Human Organs. Cell 180, 796–812.e19 (2020).

44. Pende, M. et al. A versatile depigmentation, clearing, and labeling method for exploring nervous system diversity. Sci Adv 6, eaba0365 (2020).

45. Murakami, T. C. et al. An open-source photobleacher for fluorescence imaging of large pigment-rich tissues. Proc Natl Acad Sci U S A 122, e2426628122 (2025).

46. Renier, N. et al. iDISCO: a simple, rapid method to immunolabel large tissue samples for volume imaging. Cell 159, 896–910 (2014).

47. Llorente, V., et al. White and clearing: New Optical tissue clearing method. bioRxiv (2025) doi:10.1101/2025.01.30.635653.

48. Yang, B. et al. Single-cell phenotyping within transparent intact tissue through whole-body clearing. Cell 158, 945–958 (2014).

49. Hildebrand, S. et al. hFRUIT: An optimized agent for optical clearing of DiI-stained adult human brain tissue. Sci Rep 10, 9950 (2020).

50. He, D., Li, T., Yang, X., Xu, Y. & Sun, H. Sudan Black B treatment for reducing autofluorescence in human glioma tissue and improving fluorescent signals of bacterial LPS staining. J Biophotonics 16, e202200357 (2023).

51. Treweek, J. B. et al. Whole-body tissue stabilization and selective extractions via tissue-hydrogel hybrids for high-resolution intact circuit mapping and phenotyping. Nat Protoc 10, 1860–1896 (2015).

52. Sturgess, V. E. et al. Immersion-Based Clearing and Autofluorescence Quenching in Myocardial Tissue. Microcirculation 32, e70034 (2025).

53. Pesce, L. et al. 3D molecular phenotyping of cleared human brain tissues with light-sheet fluorescence microscopy. Commun Biol 5, 447 (2022).

54. Jordà-Siquier, T., et al. CleLight: A scalable 3D histology pipeline for mapping neurodegenerative and psychiatric pathology in archival human brains. bioRxiv (2025) doi:10.64898/2025.12.10.693496.

55. Hwang, W. et al. Quantitative investigation of photobleaching-based autofluorescence suppression in formalin-fixed paraffin-embedded human tissue. Biomed Opt Express 16, 553–565 (2025).

56. Oakes-Klein, J. et al. pathoDISCO-HE: Towards light sheet microscopy enabled volumetric histopathology of human gliomas. Research Square (2025) doi:10.21203/rs.3.rs-5996603/v1.

57. Dai, Y., et al. Chemical dehydration-induced ultrafast clearing method for human tissues. View (Beijing) 7, (2026).

58. Smith, O. G., Anene, J. C. & Wheeler, S. Diacylated 1,10-diaza-18-crown-6 as an Alternative Template for Fluorescent Sensors of Calcium Ions. Anal Sci Adv 5, e202400034 (2024).

59. Usacheva, T. R., Krutova, O. N., Kuranova, N. N., Kushnir, R. A. & Kashina, O. V. Enthalpy characteristics of solvation of 1-Aza-18-crown-6 in water–ethanol and water–dimethyl sulfoxide solvents. Russ. J. Phys. Chem. 99, 186–190 (2025).

60. Schurhammer, R., Vayssière, P. & Wipff, G. 18-crown-6 and its hydrates: Bridging but versatile hydrogen bonding. A theoretical study of static and dynamic properties. J. Phys. Chem. A 107, 11128–11138 (2003).

61. Atwood, J. L., Bott, S. G., Junk, P. C. & May, M. T. Liquid clathrate media containing transition metal halocarbonyl anions; formation and crystal structures of [K+ · 18-crown-6][Cr(CO)5Cl], [H3O+ · 18-crown-6][W(CO)5Cl], [H3O+ · 18-crown-6][W(CO)4Cl3], and [H2O · bis-aza-18-crown-6 · (H+)2][W(CO)4Cl3]2. J. Organomet. Chem. 487, 7–15 (1995).

62. Basok, S. S. et al. Synthesis, Biological Evaluation, and Molecular Modeling of Aza-Crown Ethers. Molecules 26, (2021).

63. Gokel, G. W. et al. Lariat ethers: from cation complexation to supramolecular assemblies. Pure Appl. Chem. 60, 461–465 (1988).

64. Härtig, W., Meinicke, A., Michalski, D., Schob, S. & Jäger, C. Update on Perineuronal Net Staining With Agglutinin (WFA). Front Integr Neurosci 16, 851988 (2022).

65. Fader, S. M., Imaizumi, K., Yanagawa, Y. & Lee, C. C. Wisteria Floribunda Agglutinin-Labeled Perineuronal Nets in the Mouse Inferior Colliculus, Thalamic Reticular Nucleus and Auditory Cortex. Brain Sci 6, (2016).

66. Lupori, L. et al. A comprehensive atlas of perineuronal net distribution and colocalization with parvalbumin in the adult mouse brain. Cell Rep 42, 112788 (2023).

67. Ye, Q. & Miao, Q.-L. Experience-dependent development of perineuronal nets and chondroitin sulfate proteoglycan receptors in mouse visual cortex. Matrix Biol 32, 352–363 (2013).

68. Ackerman, J. M., Ford, T. J. L., Kattewar, S. S. & Kim, W.-Y. Perineuronal nets in the developing brain: implications for neurodevelopmental disorders. Mol Brain 18, 88 (2025).

69. Negwer, M. et al. EHMT1 regulates Parvalbumin-positive interneuron development and GABAergic input in sensory cortical areas. Brain Struct Funct 225, 2701–2716 (2020).

70. Lau, B. Y. B. et al. Lateralized Expression of Cortical Perineuronal Nets during Maternal Experience is Dependent on MECP2. eNeuro 7, (2020).

71. Zhang, L., et al. REZCUE: 3D spatial multi-omics profiling from archived FFPE tissue. bioRxiv (2026) doi:10.64898/2026.10.06.757132.

72. Vladimirov, N. et al. Benchtop mesoSPIM: a next-generation open-source light-sheet microscope for cleared samples. Nat Commun 15, 2679 (2024).

73. Voigt, F. F. et al. The mesoSPIM initiative: open-source light-sheet microscopes for imaging cleared tissue. Nat Methods 16, 1105–1108 (2019).

74. Zwanzig, R. Memory effects in irreversible thermodynamics. Phys. Rev. 124, 983–992 (1961).

75. Mori, H. Transport, Collective Motion, and Brownian Motion. Prog. Theor. Phys. 33, 423–455 (1965).

