## Supplementary Material for "INSIHGT+: a chemical toolbox for deep volumetric histochemistry with physics-driven design"

### Supplementary Materials

Supplementary Figures 1 - 18

Supplementary Tables 1 - 4

Supplementary Video 1 - 4 captions

### Supplementary Figures

#### Protein M cloning and purification

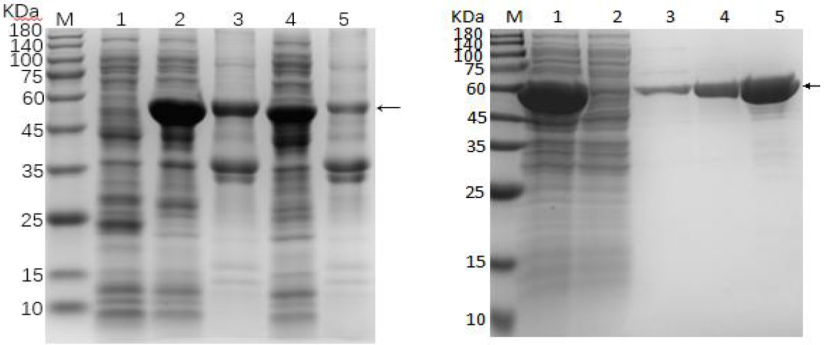

SDS-PAGE, induction
1. Total protein
2. Soluble fraction at 20ºC
3. Insoluble fraction at 20ºC
4. Soluble fraction at 37ºC
5. Insoluble fraction at 37ºC

SDS-PAGE, purification
1. Cell lysate soluble fraction
2. Ni-NTA column flow-through
3. $1^{st}$ 50mM imidazole wash flow-through
4. $2^{nd}$ 50mM imidazole wash flow-through
5. Eluted fraction

**Supplementary Figure 1.** His-tagged protein M expression induction and purification. Left: SDS-PAGE analysis of post-induction total proteins in soluble and insoluble fractions at different temperatures of induction. Right: SDS-PAGE analysis of protein fractions at different stages of purification. Arrow indicates the expected product molecular weight (~50 kDa).

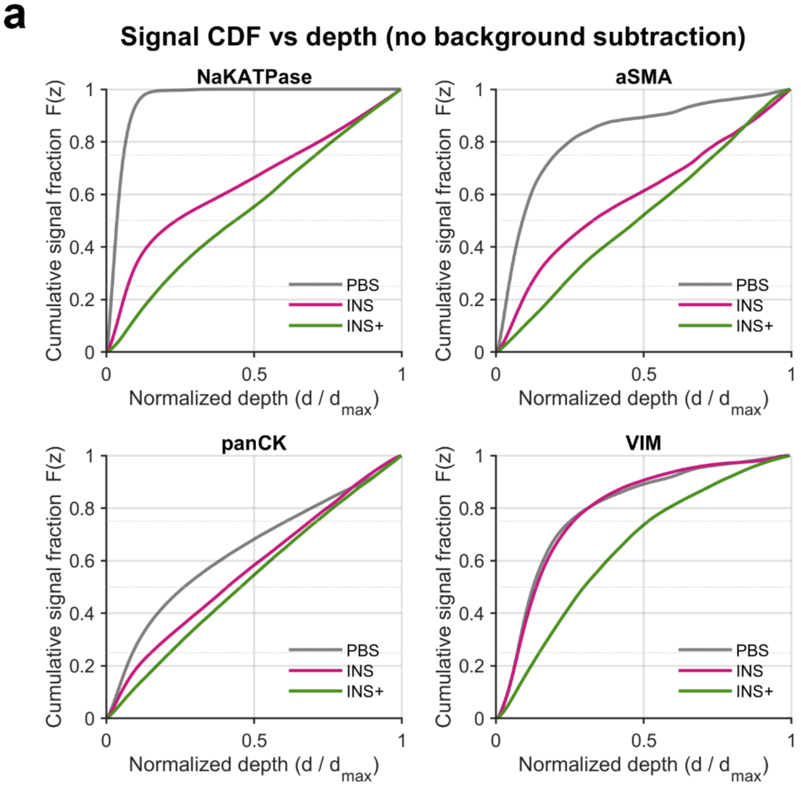

**Supplementary Figure 2.** Additional penetration metrics for the images shown in **Figure 2c**, stained with various methods and antibodies, exemplifying enhanced penetration depth and uniformity with INSIHGT+pM (INS+, in green) compared with control (PBS, in grey) and INSIHGT (INS, in magenta) alone. The mathematical description of the metrics was provided in **Methods. a**. Plots of immunostaining signal cumulative distribution function (CDF, F(z)) against penetration depth from the nearest tissue surface. No background subtraction was applied in this analysis to avoid misrepresented results.

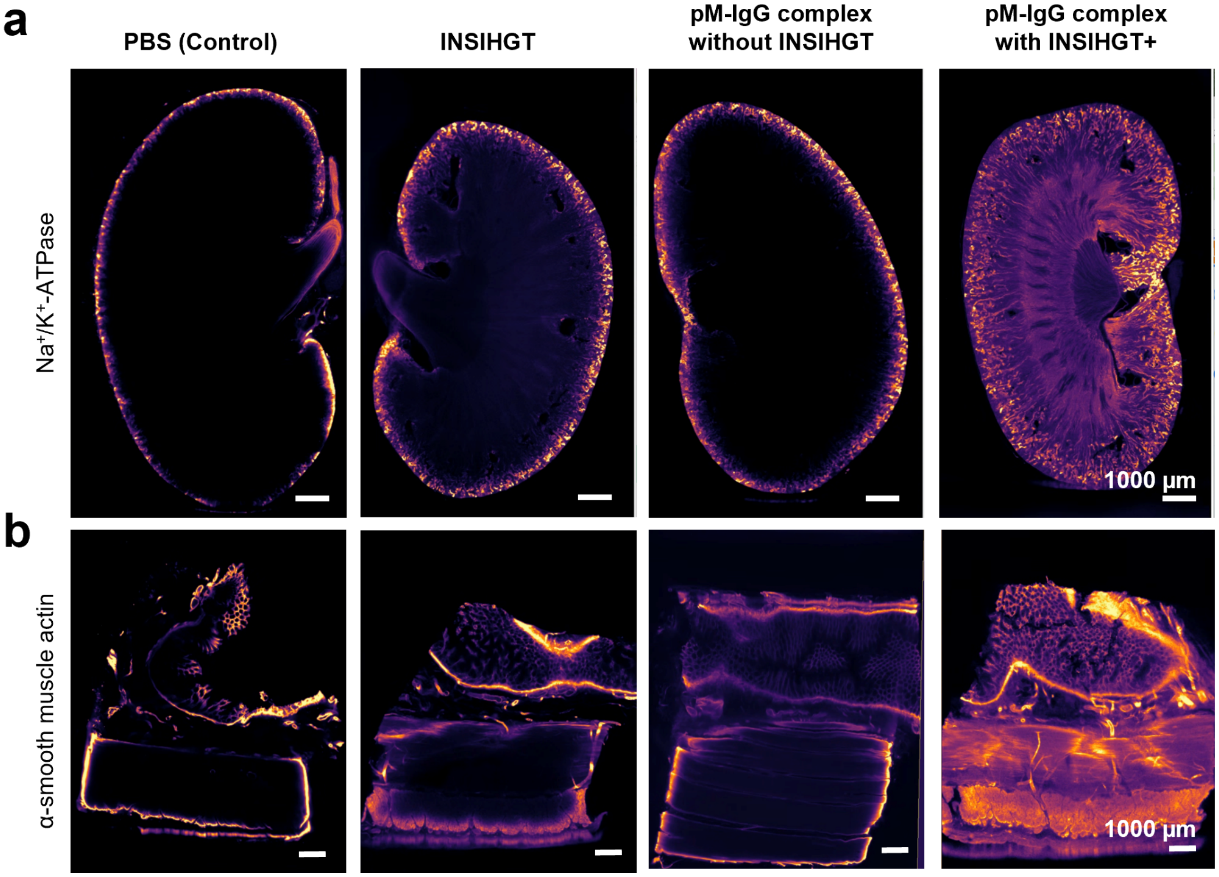

**Supplementary Figure 3.** Additional experiment using pM-blocked whole-IgG primary antibodies without the use of INSIHGT $[B_{12}H_{12}]^{2-}$/2HPγCD chemistry (3rd image column from the left), displayed alongside results from **Figure 2c** for comparison. The result suggests combined $[B_{12}H_{12}]^{2-}$/2HPγCD in situ host guest chemistry (INSIHGT) and pM-blocking is necessary to achieve the best results. **a**. Whole mouse kidney stained for Na+/K+-ATPase. **b.** 5 mm-thick human colon tissue stained for αSMA.

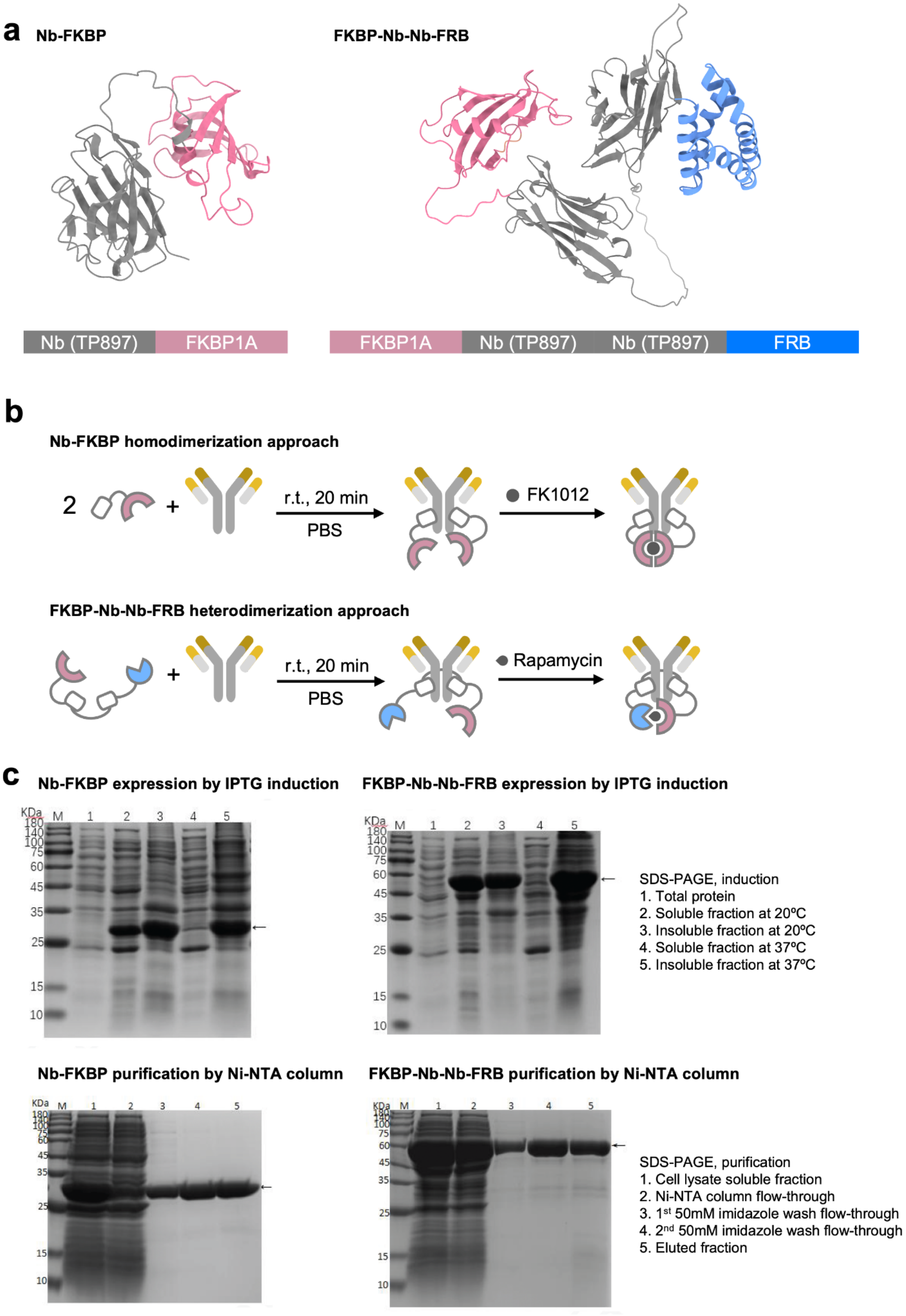

**Supplementary Figure 4.** Design of two nanobody fusion proteins that can be chemically induced to dimerize after binding to a rabbit primary antibody. **a**. AlphaFold3-predicted structure renderings of the designed constructs and the protein domain schematics. The nanobody (Nb) domain was obtained from TP897, a nanobody targeting the Fc region of rabbit IgGs. FKBP1A: FK506 binding protein 1A, 12kDa; FRB: FKBP12-rapamycin binding domain. The full sequences are listed in **Supplementary Table 2. b.** Schematic of the designed on-antibody chemically induced dimerization for same-species multiplexed 3D immunostaining. The nanobody fusion proteins first binds to the Fc regions of the antibody, after which the appropriate small molecule (FK1012 for Nb-FKBP, and rapamycin for FKBP1A-Nb-Nb-FRB) was added to induce the formation of tighter complex. **c.** SDS-PAGE analyses of the induced total proteins in soluble and insoluble fractions (upper image) and purification fractions during Ni-NTA column chromatography. The arrows indicate the expected molecular weight of the protein product.

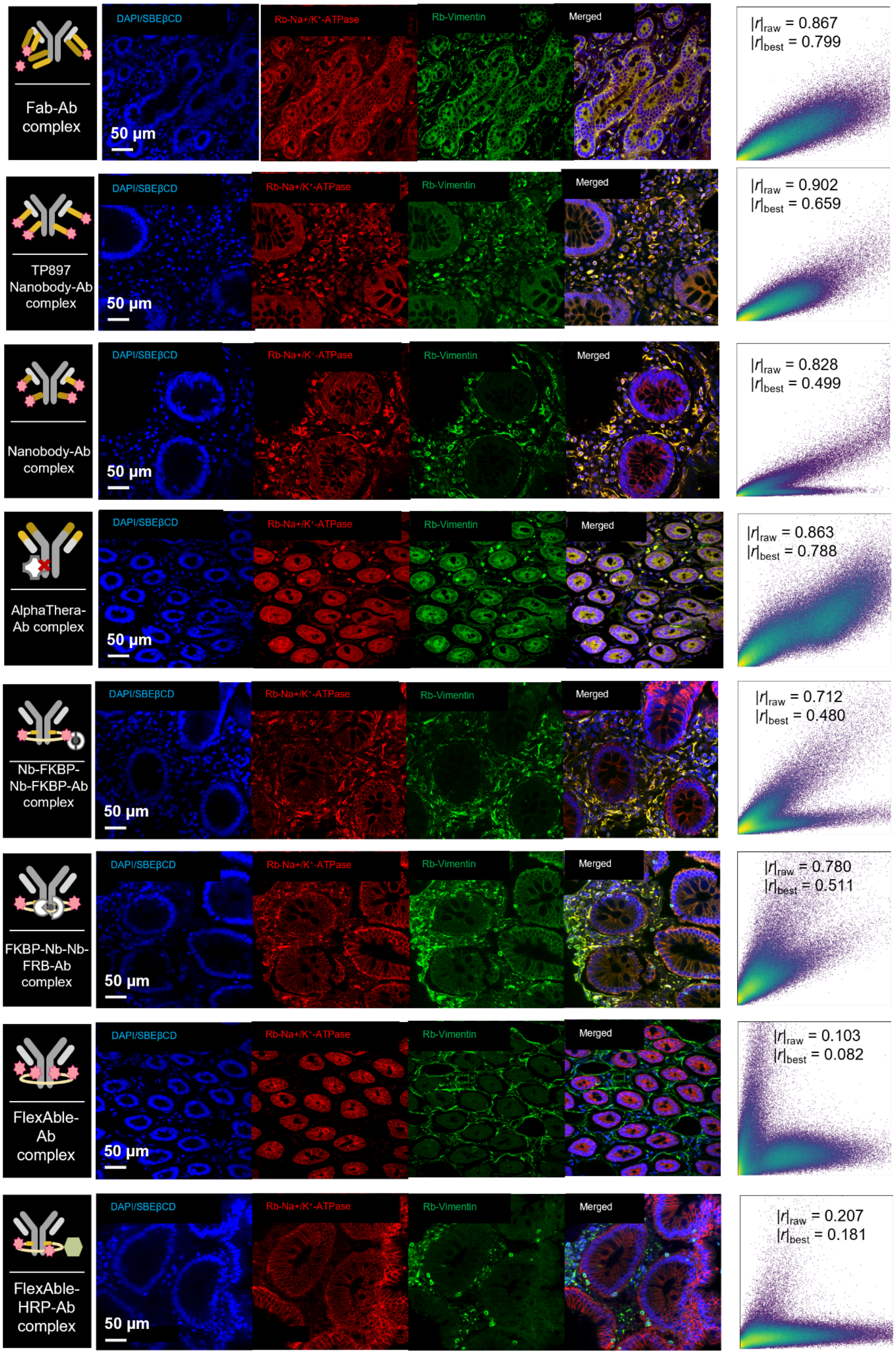

**Supplementary Figure 5.** Results of screening 8 strategies for same-species multiplexed 3D immunostaining under the INSIHGT conditions. All screening used colon tissues and rabbit anti-$Na^+/K^+$-ATPase antibodies (red, labels epithelial cells) and anti-Vim antibodies (green, labels mesenchymal cells) with DAPI/SBEβCD counterstain (blue). The right-column scatter plots show pixel intensities from the two immunostaining channels, sampled at 0.125µm per pixel. The two antibodies should have minimal crosstalk if same-species multiplexing is successful. $|r|_{\text{raw}}$ and $|r|_{\text{best}}$: Pearson correlation coefficient between the two channels before and after linear brightness and contrast adjustments, respectively; a lower value indicates less crosstalk.

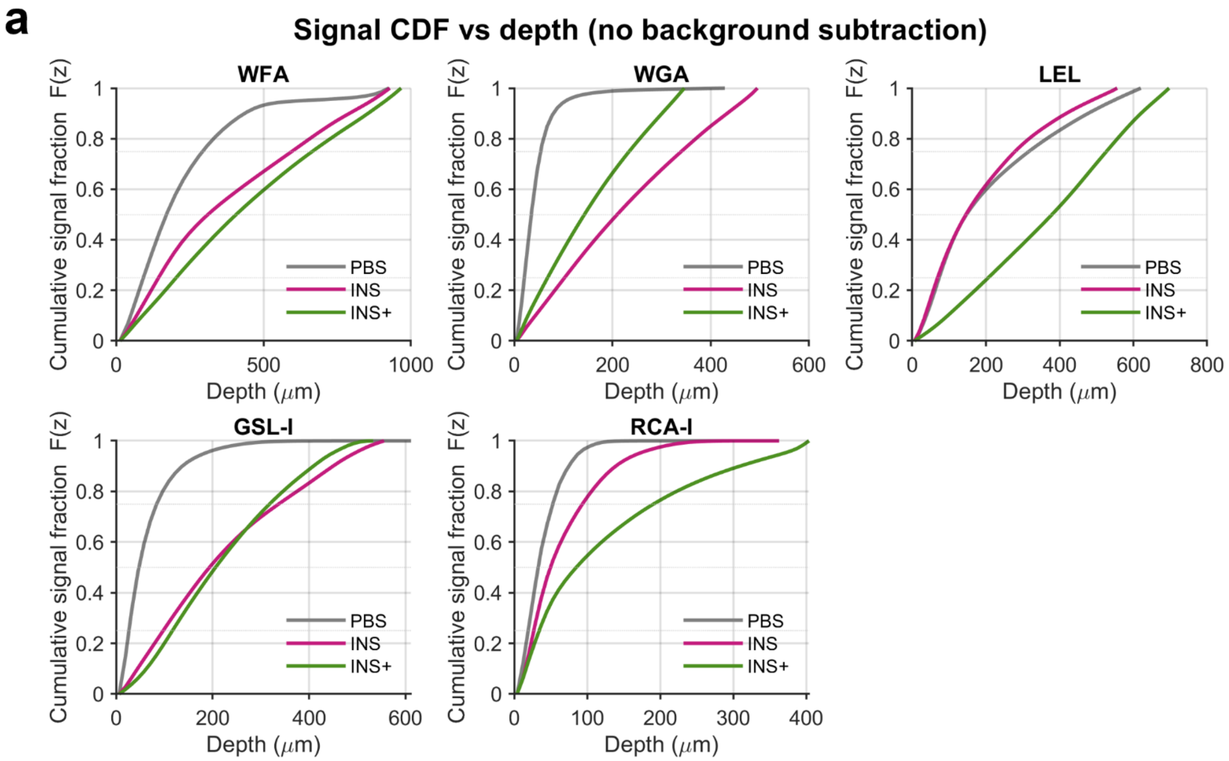

**Supplementary Figure 6.** Additional penetration metrics for the images shown in **Figure 4c**, stained with various methods and lectins, exemplifying enhanced penetration depth and uniformity with INSIHGT+sugar (INS+, in green) compared to control (PBS, in grey) and INSIHGT (INS, in magenta) alone. The mathematical description of the metrics was provided in **Methods. a**. Plots of immunostaining signal cumulative distribution function (CDF, $F(z)$) against penetration depth from the nearest tissue surface. No background subtraction was applied in this analysis to avoid misrepresented results.

### *Lycopersicon esculentum* lectin, INSIHGT+ with 2mM GlcNAcβ(1-4)-GlcNAc

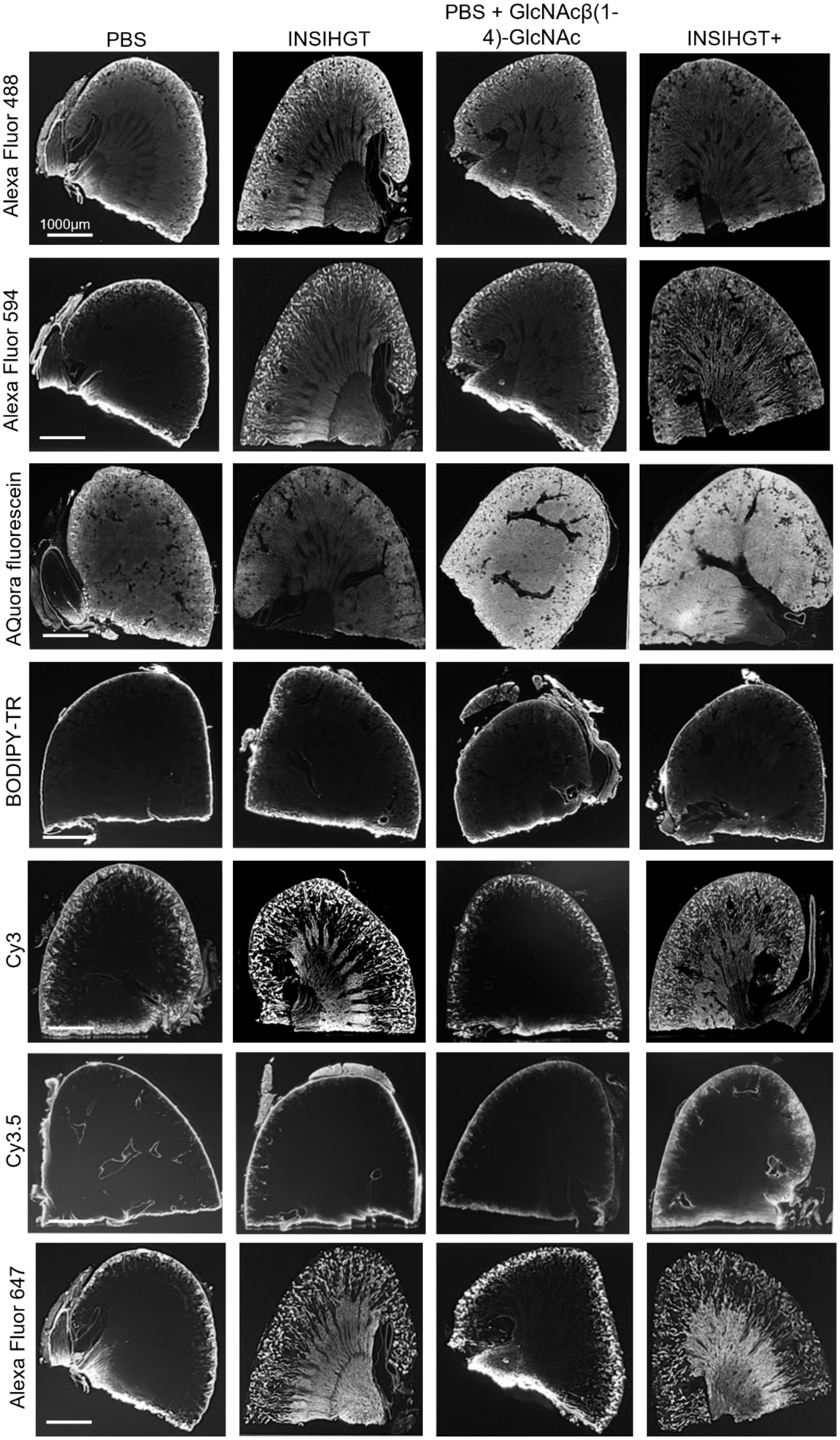

**Supplementary Figure 7.** Additional experiment using half mouse kidneys stained with Lycopersicon esculentum lectin (LEL, also known as tomato lectin) conjugated with various fluorescence dyes, with or without the use of INSIHGT $[B_{12}H_{12}]^{2-}$/2HPγCD chemistry and with or without the use of blocking sugar derivative (GlcNAcβ-(1-4)-GlcNAc). The experiments indicate the staining quality depended strongly on the fluorophore conjugated on the tomato lectin.

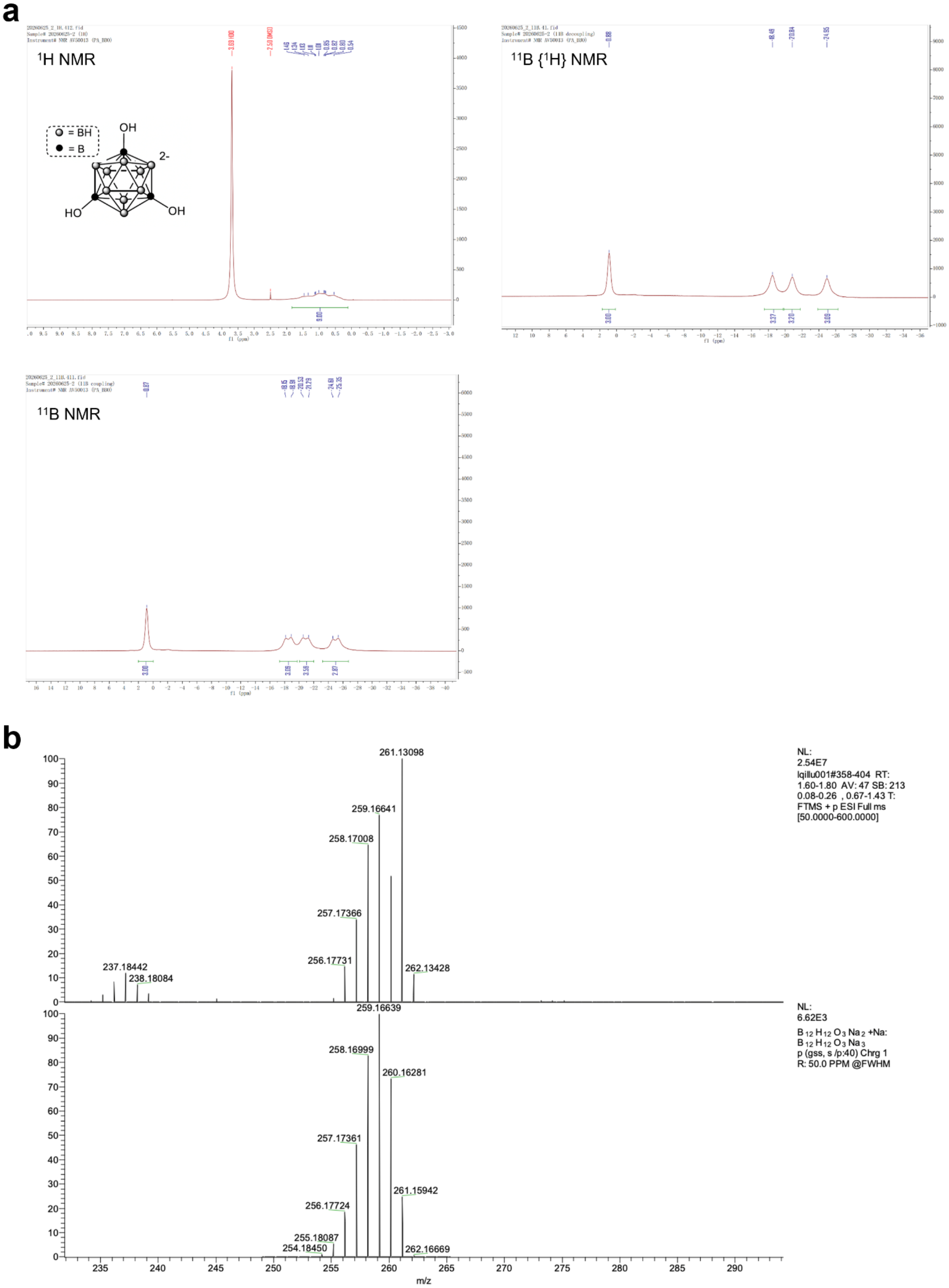

**Supplementary Figure 8.** Analytical data for $Na_2[1,7,9\text{-}B_{12}H_9(OH)_3]$. **a**. $^{1}H$, $^{11}B$ and $^{11}B\{^{1}H\}$ (proton-decoupled $^{11}B$) nuclear magnetic resonance spectra. **b**. High-resolution ESI-MS.

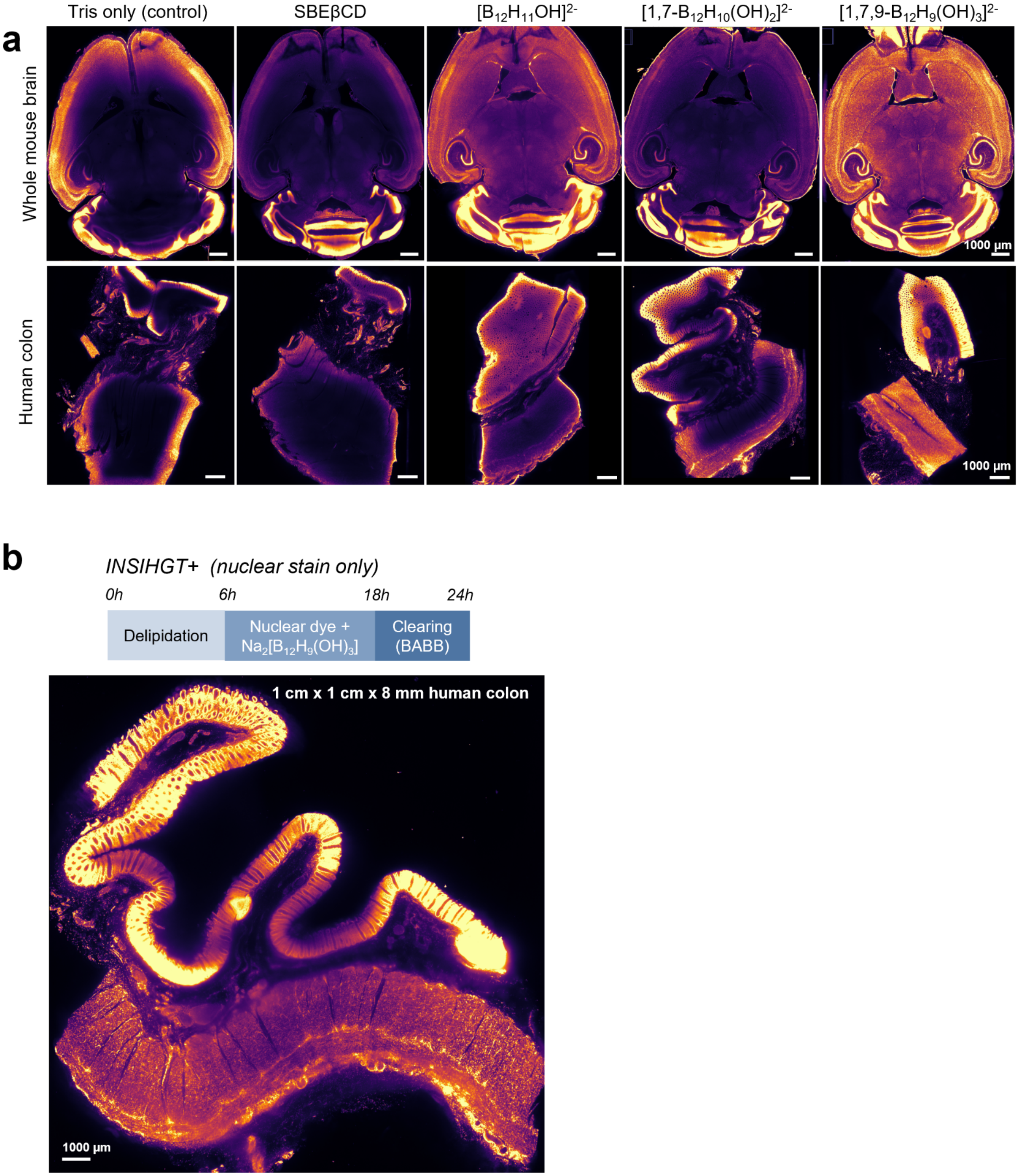

**Supplementary Figure 9. a.** Performance of various boron cluster derivatives in deep 3D nuclear staining, tested on whole adult mouse brains (upper row) and 5 mm-thick human colon tissues (lower row). **b**. Expedited protocol for staining centimeter-scale human colon tissue using INSIHGT+TriBO. The schematic shows the protocol used for this sample.

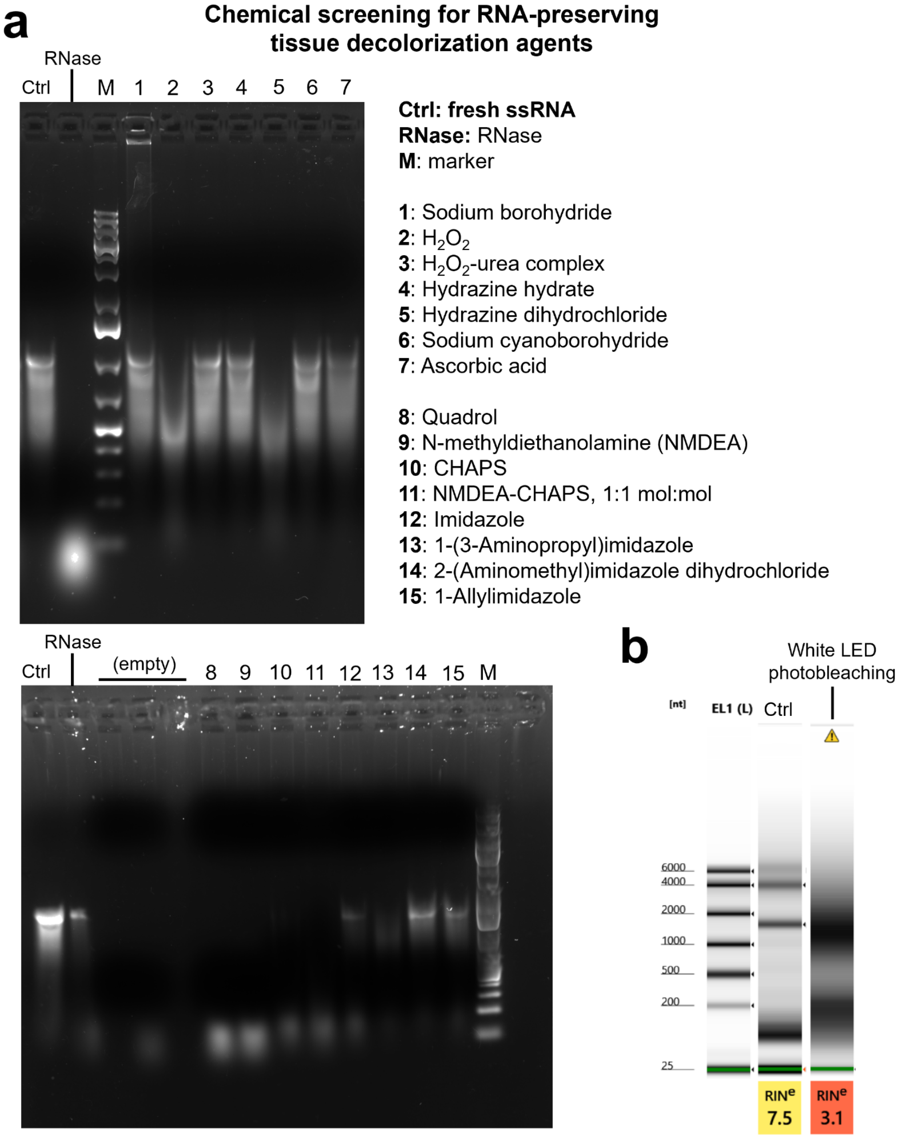

**Supplementary Figure 10.** Screening strategies for RNA-preserving tissue decolorization. **a**. Agarose gel electrophoresis analysis of MS2 phage ssRNA integrity after being treated with various chemicals (at 10 mM concentration in methanol, 37ºC, overnight). An RNase-digested control is included. **b**. Bioanalyzer analysis of extracted tissue total RNA from a mouse brain sample without (Ctrl) and with LED photobleaching in BABB at 4ºC overnight. RIN: RNA integrity number.

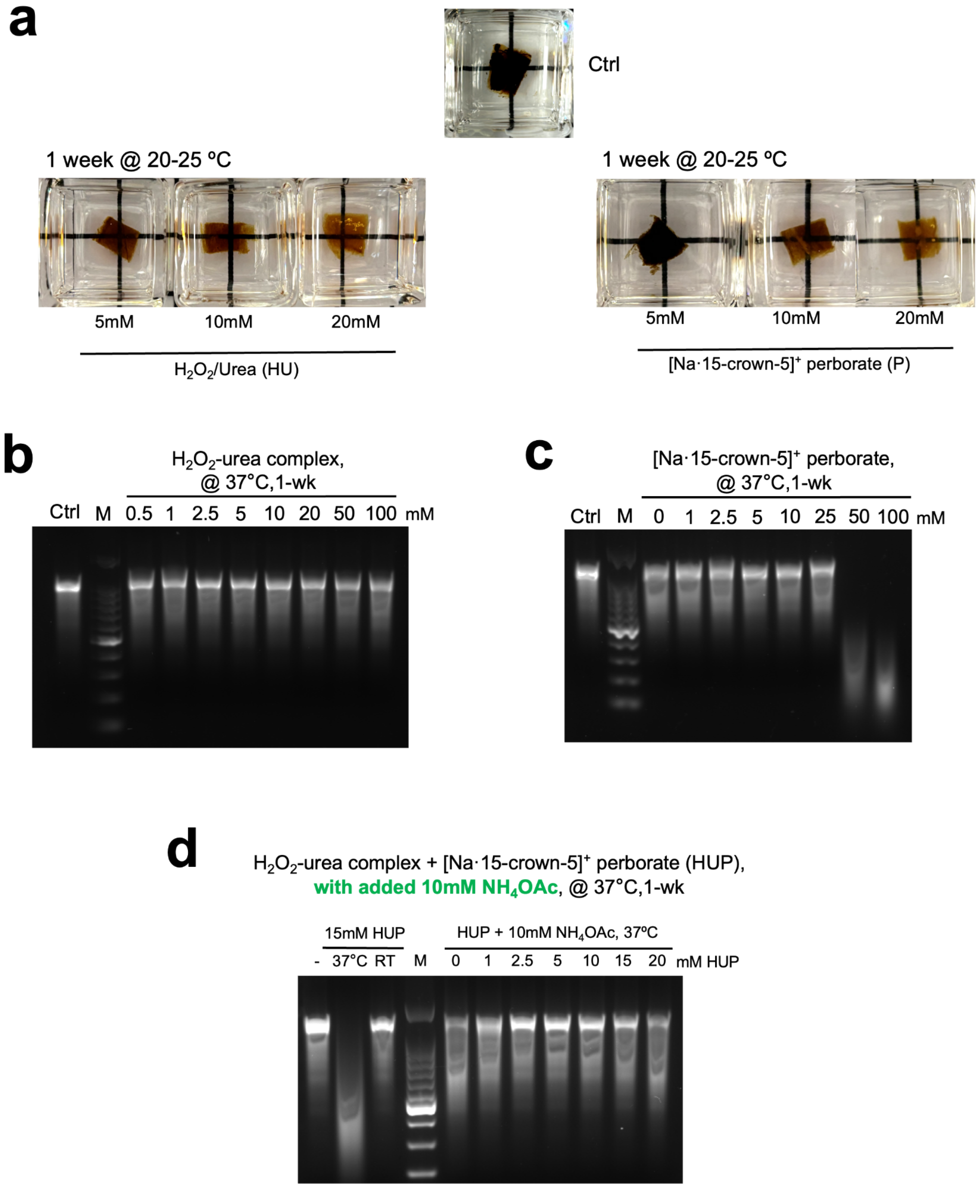

**Supplementary Figure 11. a.** Photographs of 1 $cm^3$ human placenta cleared in BABB after decolorized in methanol separately with $H_2O_2$-urea complex (HU) or 15-crown-5-solubilized sodium perborate (P). **b.** Agarose gel electrophoresis analysis of MS2-ssRNA integrity treated in methanol with varying concentration of HU at 37ºC for 1 week. **c**. Agarose gel electrophoresis analysis of MS2-ssRNA integrity treated in methanol with varying concentration of P at 37ºC for 1 week. **d**. Agarose gel electrophoresis analysis of MS2-ssRNA integrity after treatment with an equimolar mixture of 15 mM HU and P in the absence or presence of 10mM $NH_4OAc$. HUP degrades RNA at 37ºC but not at room temperature (RT) for 1 week, and the degradation can be mitigated by adding 10 mM $NH_4OAc$.

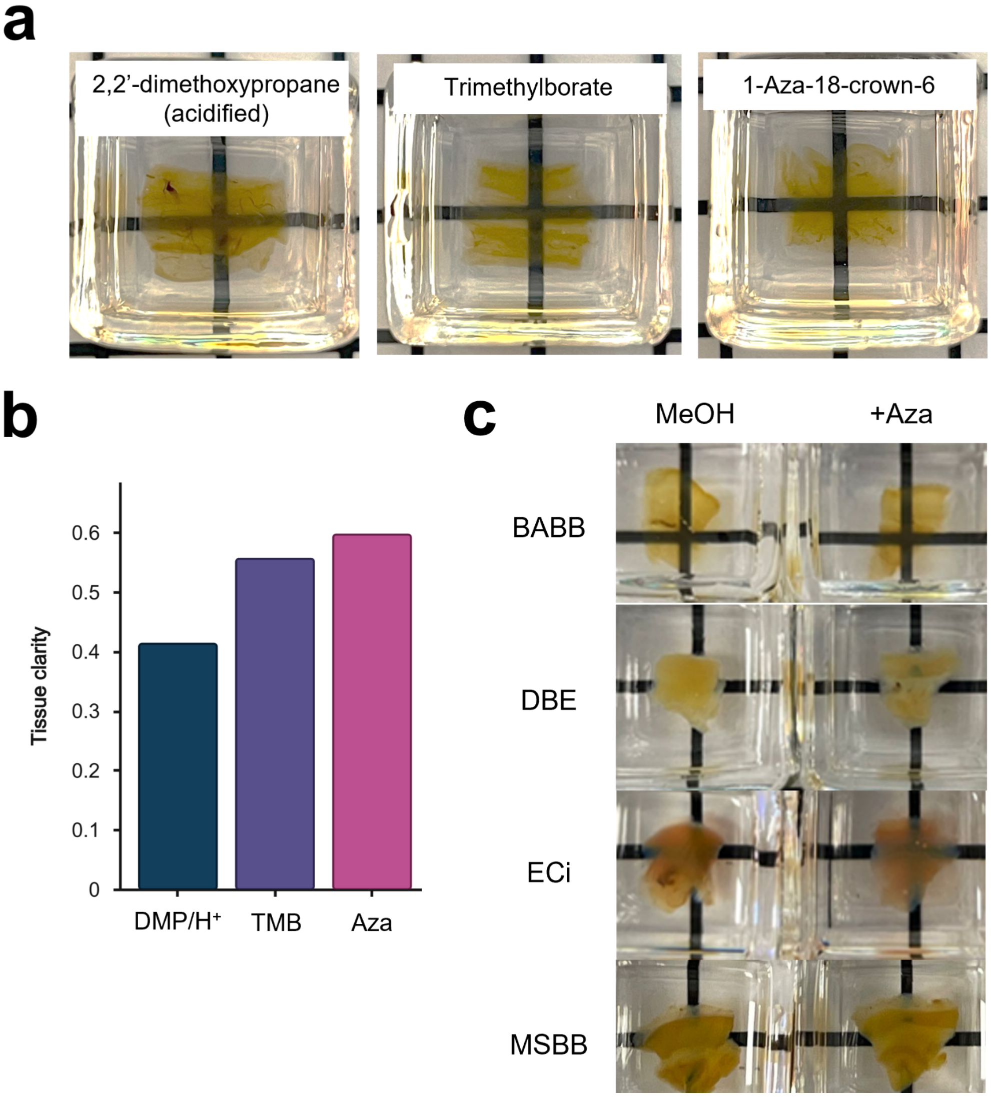

**Supplementary Figure 12. a**. Comparison of 5 mm-thick human colon tissue actively dehydrated with acidified 2,2’-dimethoxypropane (DMP/$H^+$), trimethylborate in methanol (TMB) and 1-Aza-18-crown-6 in methanol. **b**. Quantified tissue clarity from the data in **a**. The quantification method has been described in **Methods**. **c**. Applying Aza-based active dehydration to other solvent-based tissue clearing, including DBE (dibenzyl ether), ECi (ethyl cinnamate) and MSBB (Spalteholtz’s clear, 5:3 v/v Methyl salicylate:benzyl benzoate).

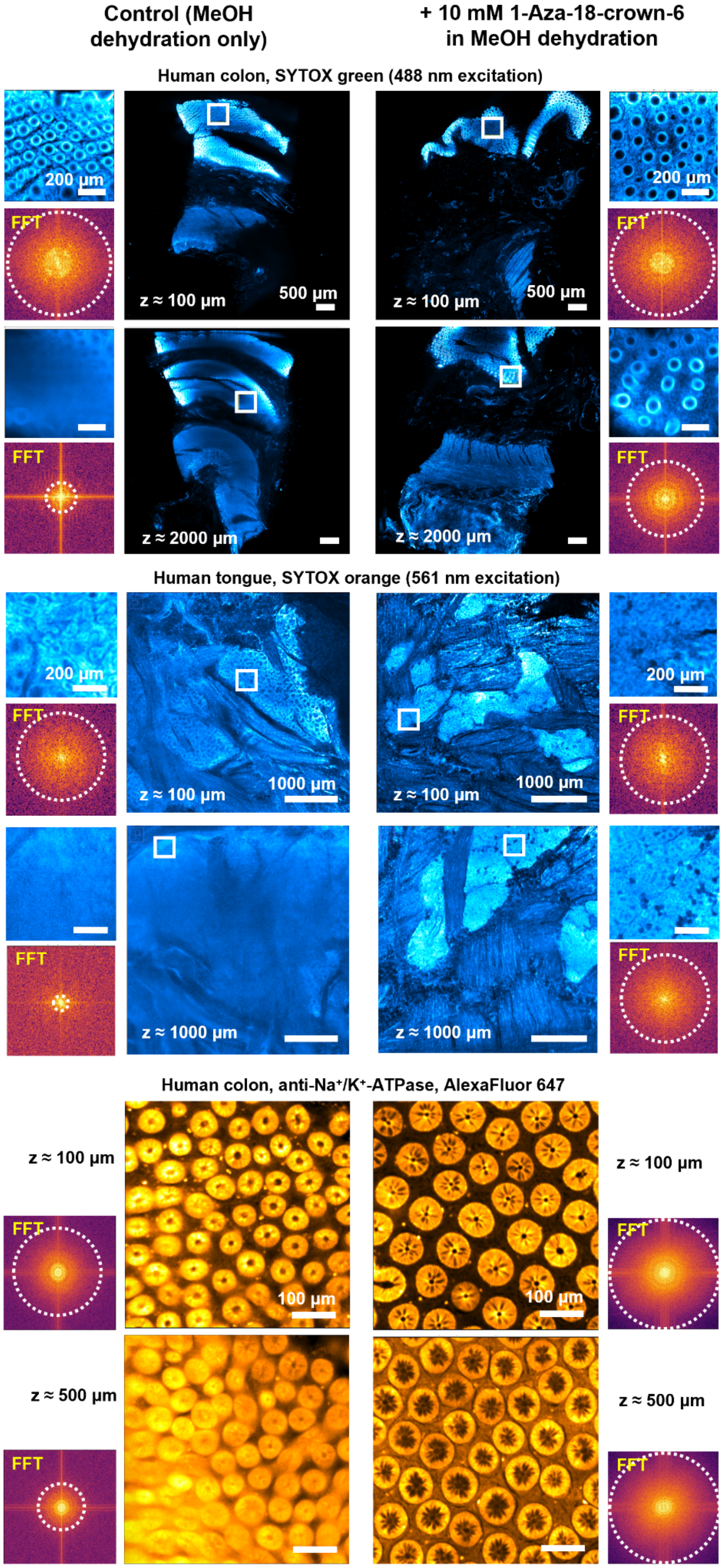

Control (MeOH dehydration only)
+ 10 mM 1-Aza-18-crown-6 in MeOH dehydration
Human colon, SYTOX green (488 nm excitation)
200 µm
FFT
z ≈ 100 µm
500 µm
z ≈ 100 µm
500 µm
200 µm
FFT
FFT
z ≈ 2000 µm
z ≈ 2000 µm
FFT
Human tongue, SYTOX orange (561 nm excitation)
200 µm
FFT
z ≈ 100 µm
1000 µm
z ≈ 100 µm
1000 µm
200 µm
FFT
FFT
z ≈ 1000 µm
z ≈ 1000 µm
FFT
Human colon, anti-$Na^+$/$K^+$-ATPase, AlexaFluor 647
z ≈ 100 µm
FFT
100 µm
100 µm
z ≈ 100 µm
FFT
z ≈ 500 µm
FFT
z ≈ 500 µm
FFT

**Supplementary Figure 13.** Light-sheet microscopy images of tissue dehydrated without (left column) and with (right column) Aza active dehydration in methanol. The stained tissue types were labeled. Overview images are shown in the middle at the indicated imaging z-depth. Inset images show the enlarged views. FFT panels: 2D fast Fourier transform of the zoomed-in microscopy images; the dotted circle outline indicates the spatial frequency cutoff defined by the radially averaged power spectrum (RAPS) noise-floor intersection, where a larger radius indicates higher spatial resolution.

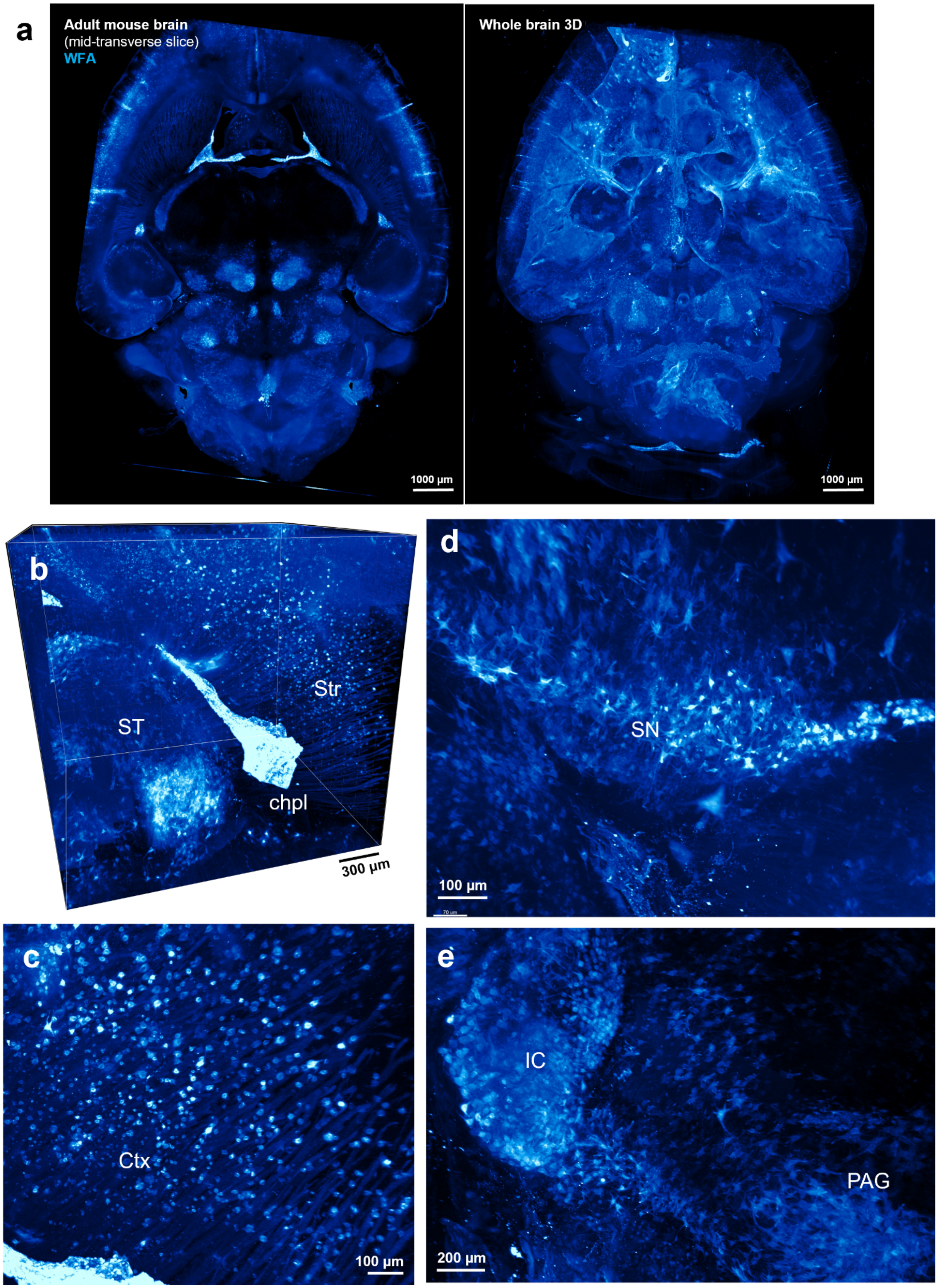

a
Adult mouse brain
(mid-transverse slice)
WFA
1000 µm
Whole brain 3D
1000 µm
b
ST
Str
chpl
300 µm
d
SN
100 µm
70 um
c
Ctx
100 µm
e
IC
PAG
200 µm

**Supplementary Figure 14.** Whole mouse brain WFA staining with INSIHGT+sugar derivative and zoomed-in 3D renderings of selected regions. **a.** Left: mid-transverse slice of the light-sheet microscopy image; right: 3D rendering. **b**. Basal ganglia region. ST: subthalamic nucleus, chpl: choroid plexus, Str: striatum. **c**. Cortex (Ctx). **d**. Substantia nigra (SN). **e**. Brainstem. IC: inferior colliculus, PAG: periaqueductal grey.

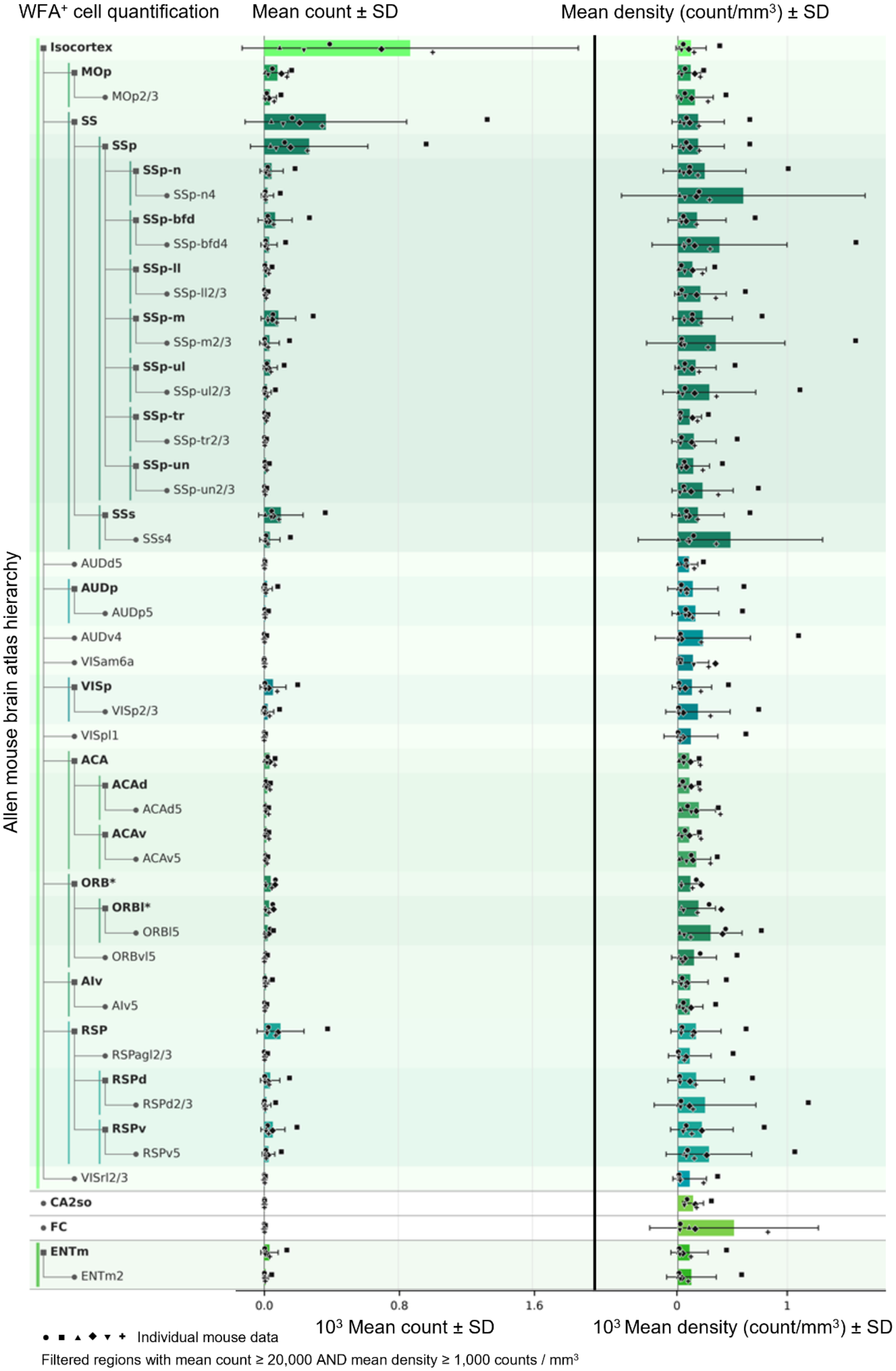

WFA$^{+}$ cell quantification
Mean count ± SD
Mean density (count/mm$^{3}$) ± SD
Allen mouse brain atlas hierarchy
Isocortex
MOp
MOp2/3
SS
SSp
SSp-n
SSp-n4
SSp-bfd
SSp-bfd4
SSp-ll
SSp-ll2/3
SSp-m
SSp-m2/3
SSp-ul
SSp-ul2/3
SSp-tr
SSp-tr2/3
SSp-un
SSp-un2/3
SSs
SSs4
AUDd5
AUDp
AUDp5
AUDv4
VISam6a
VISp
VISp2/3
VISpl1
ACA
ACAd
ACAd5
ACAv
ACAv5
ORB*
ORBl*
ORBl5
ORBvl5
AIv
AIv5
RSP
RSPagl2/3
RSPd
RSPd2/3
RSPv
RSPv5
VISrl2/3
CA2so
FC
ENTm
ENTm2
0.0 0.8 1.6
$10^{3}$ Mean count ± SD
0 1
$10^{3}$ Mean density (count/mm$^{3}$) ± SD
● ■ ▲ ◆ ▼ + Individual mouse data
Filtered regions with mean count ≥ 20,000 AND mean density ≥ 1,000 counts / mm$^{3}$

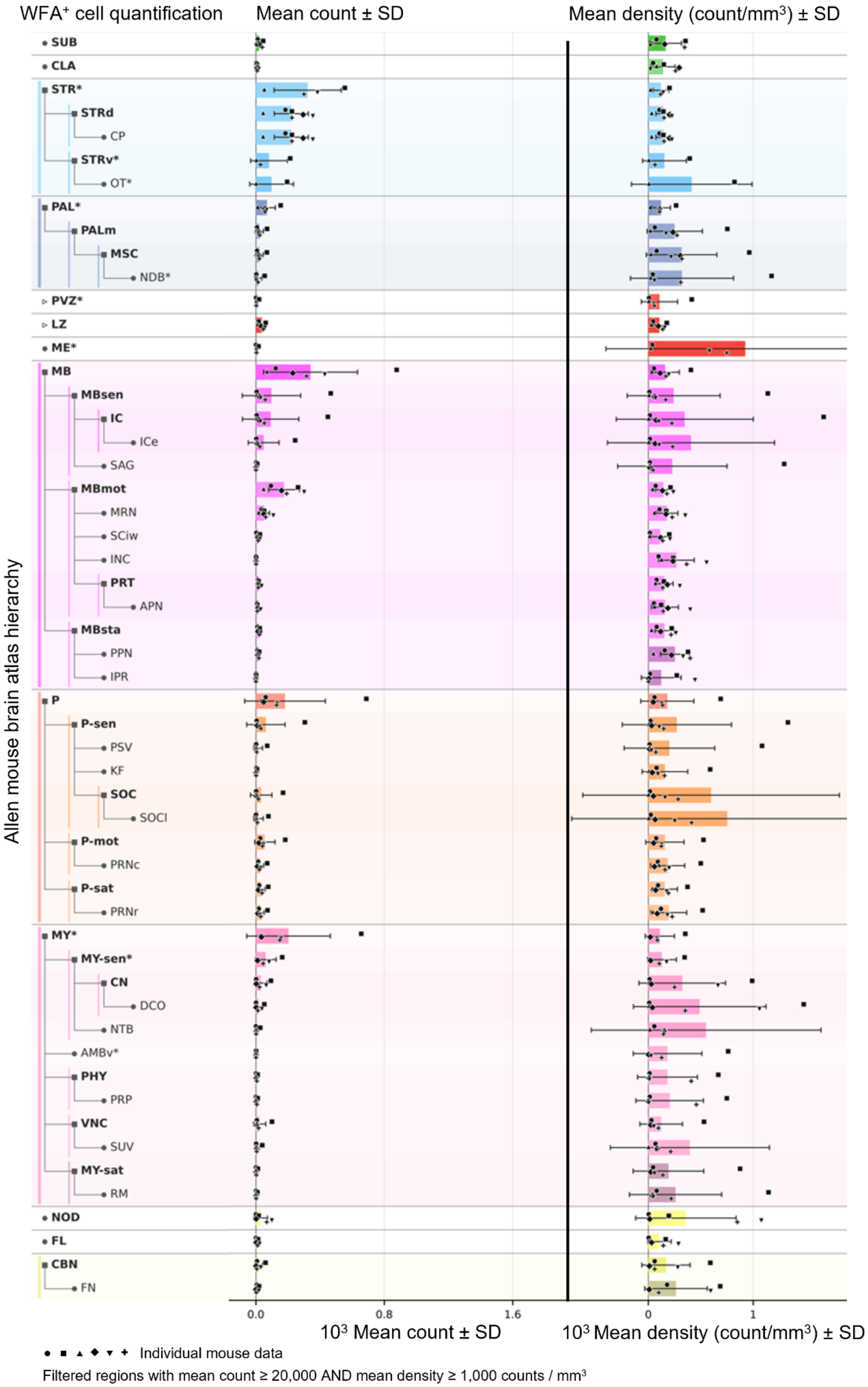

WFA$^+$ cell quantification
Mean count ± SD
Mean density (count/mm$^3$) ± SD
Allen mouse brain atlas hierarchy
SUB
CLA
STR*
STRd
CP
STRv*
OT*
PAL*
PALm
MSC
NDB*
PVZ*
LZ
ME*
MB
MBsen
IC
ICe
SAG
MBmot
MRN
SCiw
INC
PRT
APN
MBsta
PPN
IPR
P
P-sen
PSV
KF
SOC
SOCl
P-mot
PRNc
P-sat
PRNr
MY*
MY-sen*
CN
DCO
NTB
AMBv*
PHY
PRP
VNC
SUV
MY-sat
RM
NOD
FL
CBN
FN
0.0 0.8 1.6
$10^3$ Mean count ± SD
0 1
$10^3$ Mean density (count/mm$^3$) ± SD
● ■ ▲ ◆ ▼ + Individual mouse data
Filtered regions with mean count ≥ 20,000 AND mean density ≥ 1,000 counts / mm$^3$

**Supplementary Figure 15. Quantified WFA+ cell counts and cell density per $mm^3$ across 6 whole mouse brains.** Mean ± S.D.s were plotted for regions with mean count $\geq$ 20,000 AND mean density $\geq$ 1,000 counts/$mm^3$. We used the standard Allen Mouse Brain Atlas hierarchy, acronyms, and RGB color codes for the left panel and for coloring.

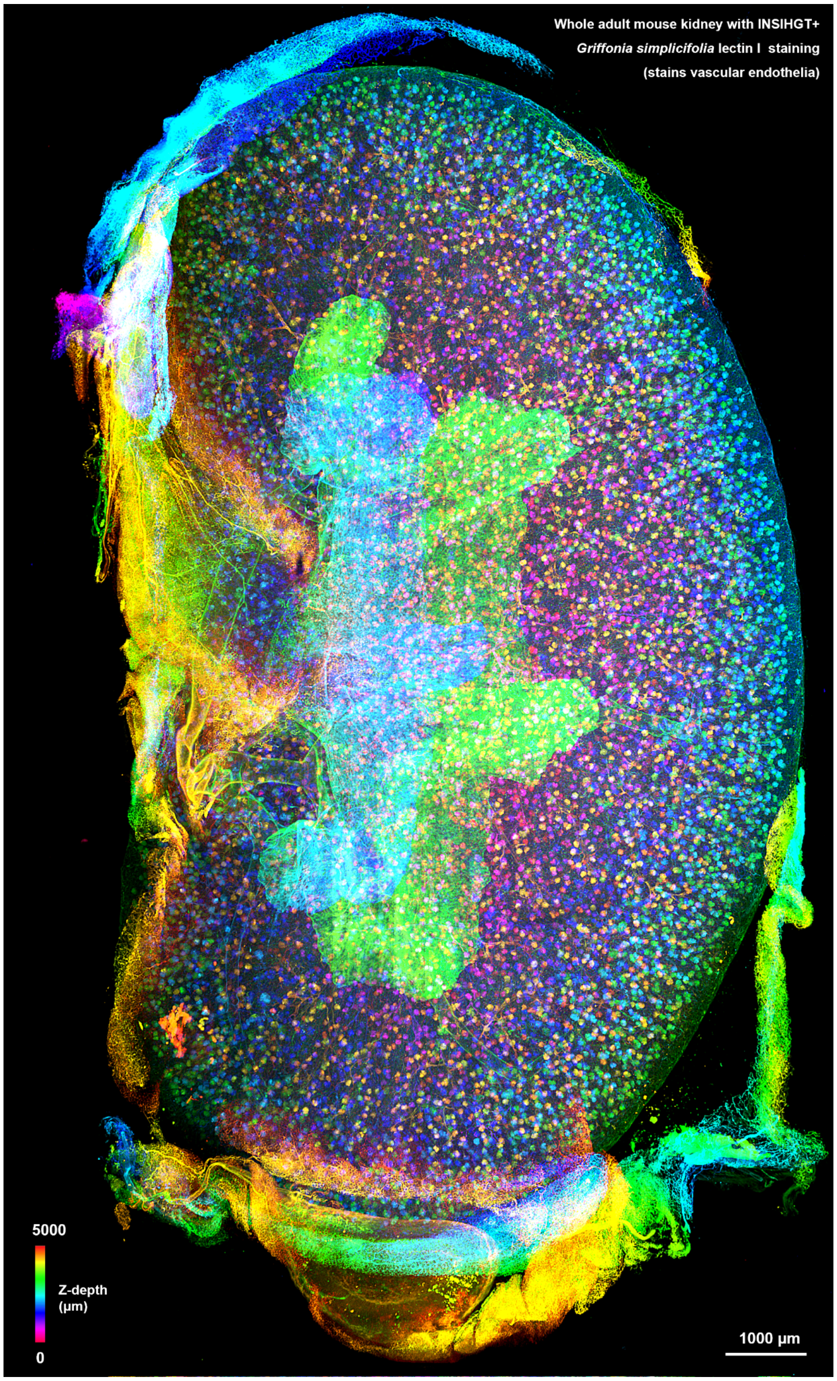

**Supplementary Figure 16.** Whole adult mouse kidney stained with INSIHGT+sugar using GSL-I lectin, which specifically labels vascular endothelial cells. The fluorescence signals were Z-depth color-coded, as indicated in the color bar.

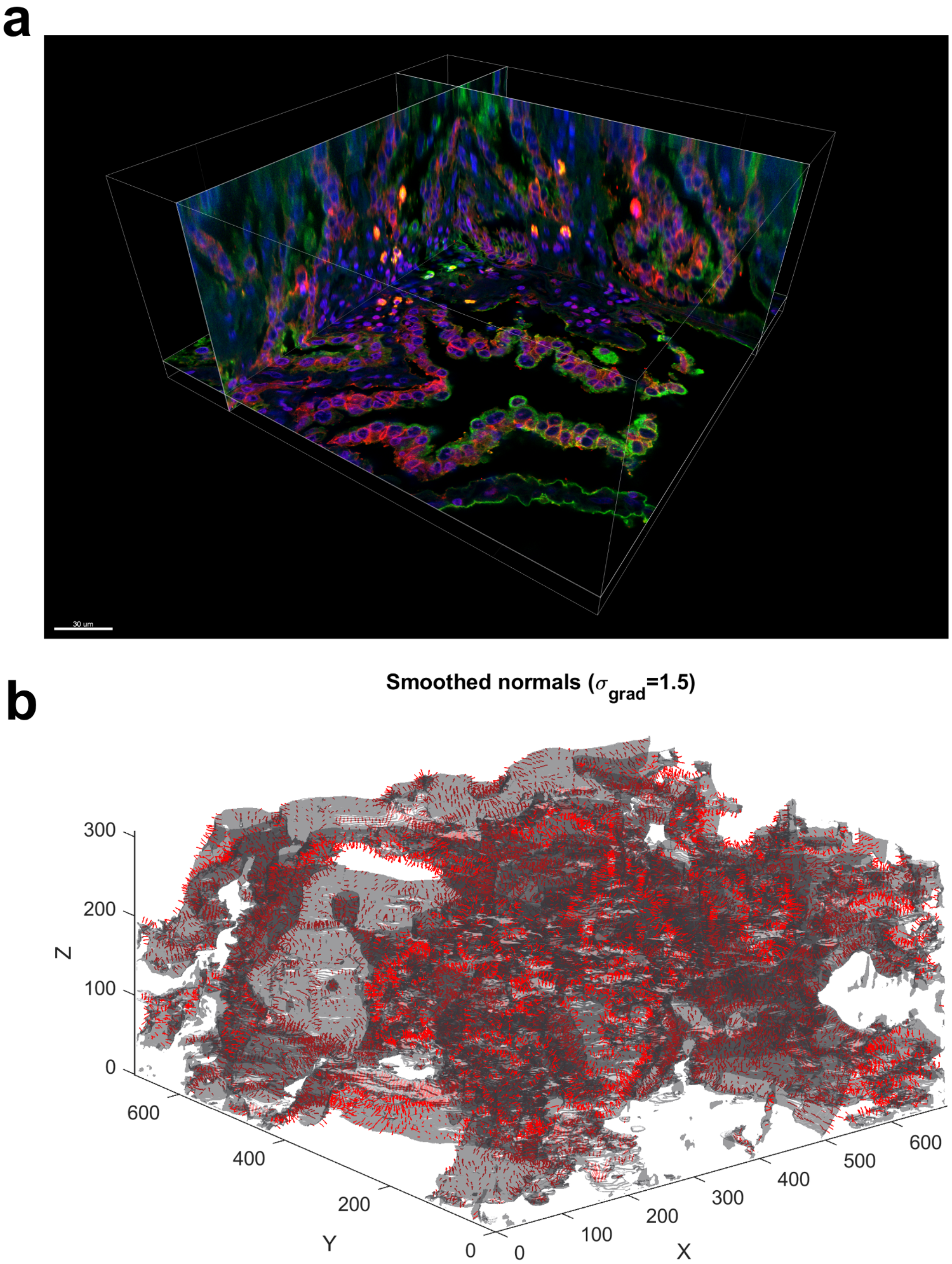

**Supplementary Figure 17. a.** 3D orthogonal slicing view of the FFPE human lung biopsy retrieved and processed with INSIHGT+sugar+TriBO. WGA staining in green, TROP2 immunostaining in red, SYTOX green in blue. **b.** Segmented tissue stroma (in grey) and smoothed normal vectors of the stroma (at sigma = 1.5 voxels) used to define the anatomical apico-basal axis for the segmented cells locally.

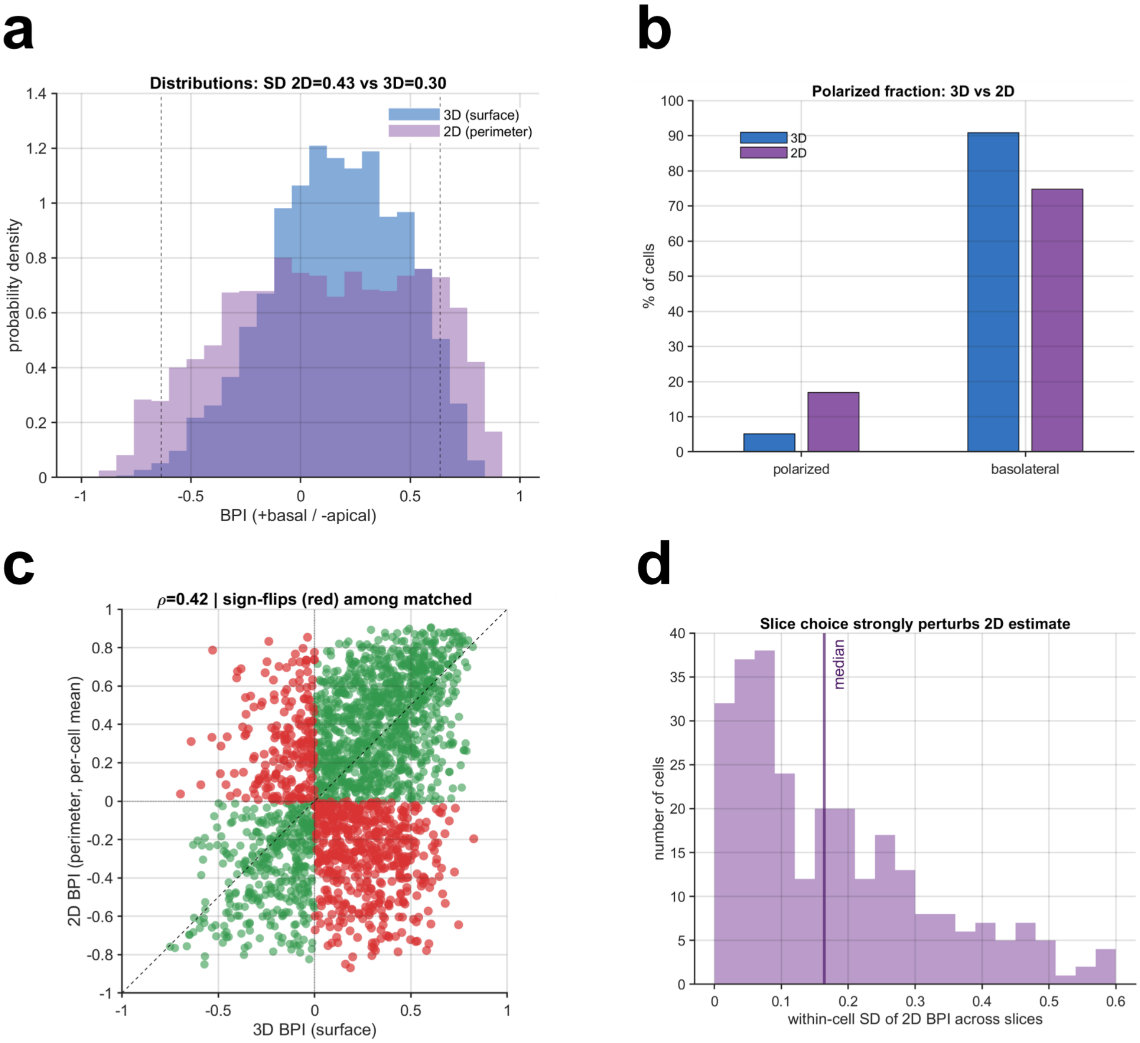

**Supplementary Figure 18.** Comparing statistics obtained from 3D versus 2D analysis of TROP2 expression polarization in the human lung cancer biopsy processed with INSIHGT+. We used *in silico* serial 5 µm sections to obtain the 2D results. **a.** Probability density distribution of TROP2 expression polarization in terms of the Basal polarization index (BPI). A positive BPI up to +1.0 indicates basolateral-polarized TROP2 expression, while a negative BPI up to -1.0 indicates apical-polarized TROP2 expression. SD: standard deviation of the probability density distribution. **b.** Comparison of the percentage of cells classified as polarized (left bars) and the directionality of polarization (right bars). **c**. Per-cell BPI comparison between 3D versus 2D analyses. Each dot is a segmented cell. Green dots indicate concordant classification of apical- versus basolateral-polarized TROP2 expression between 2D and 3D analyses, while red dots indicate discordant cells. Spearman’s rho = 0.42. **d**. Per-cell BPI standard deviations when sampled in different 2D slices, shown as a histogram. Median: 0.164, indicating that slice positioning during 2D sectioning can significantly change TROP2 polarization results for individual cells.

### Supplementary video captions

**Supplementary Video 1.** 1 cm x 1 cm x 8 mm human tissue stained with SYTOX Orange using INSIHGT+TriBO method, in 24 hours from fixed tissue to stained and cleared tissue ready for imaging.

**Supplementary Video 2.** 3D rendering of multiplex stained organoids using INSIHGT+SSM+TriBO with multiplexed immunostaining, as appeared in **Figure 8a-c**.

**Supplementary Video 3.** 3D rendering of multiplex stained organoids using INSIHGT+SSM+TriBO with multiplexed immunostaining, as appeared in **Figure 8d**.

**Supplementary Video 4.** 3D rendering of the FFPE human lung sample retrieved with REZCUE and stained with INSIHGT+sugar+TriBO.

### Supplementary Tables

**Supplementary Table 1.** Dyes compatible with $[B_{12}H_9(OH)_3]^{2-}$-promoted deep staining in INSIHGT+TriBO.

| Dye name | Compatible? | Excitation/emission peak (nm) |
| --- | --- | --- |
| SYTOX Green | Yes | 504/523 |
| SYTOX Orange | Yes | 547/570 |
| SYTOX Red | Yes | 640/658 |
| SYBR Gold | Yes | 495/537 |
| DAPI | Yes | 360/460 |
| LDS 751 | No | 543/712 |
| 7-Aminoactinomycin D | No | 546/647 |
| BO-PRO-3 | No | 575/599 |
| TO-PRO-3 | No | 642/661 |
| TOTO-1 | No | 514/533 |
| Hoechst 33342 | No | 350/461 |
| Propidium iodide | No | 535/617 |
| Syto 16 | No | 494/525 (RNA); 488/518 (DNA) |

**Supplementary Table 2.** Custom-made protein sequences expressed and utilized in this study.

| Protein name | Gene sequence | Protein sequence |
| --- | --- | --- |
| Protein M | CACCACCATCACCACCACAGCTC<br>TGGCCTGGTTCCGCGTGGTAGCC<br>ACATGACCAACCTGGT<br>GAACCAGTCTGGTTACGCGCTGG<br>TTGCTTCCGGTCGTTCCGGTAAC<br>CTGGGTTTCAAACTGTT<br>CTCTACCCAGAGCCCGAGCGCGG<br>AAGTTAAACTGAAAAGCCTGTCT<br>CTGAACGACGGCAGCT<br>ACCAGTCTGAAATCGACCTGAGC<br>GGTGGTGCGAACTTCCGTGAAA<br>AATTCCGTAACTTTGCAA<br>ACGAACTGAGCGAAGCGATTACC<br>AACAGCCCGAAAGGCCTGGATC<br>GTCCGGTTCCGAAAACC<br>GAAATCTCCGGCCTGATTAAAAC<br>CGGTGATAACTTCATCACCCCGT<br>CCTTCAAAGCGGGCTATT<br>ACGATCATGTTGCGTCCGATGGC<br>TCTCTGCTGAGCTATTACCAGTCC<br>ACCGAATACTTCAACAA<br>CCGCGTTCTGATGCCGATCCTGC<br>AGACCACCAACGGTACCCTGATG<br>GCTAACAACCGCGGCTA<br>CGACGATGTTTTCCGTCAGGTTC<br>CGAGCTTCTCGGGTTGGAGCAAC<br>ACCAAAGCAACCACCGT<br>TTCCACCAGCAACAACCTGACCT<br>ACGATAAATGGACCTATTTCGCG<br>GCTAAAGGCTCTCCGCTG<br>TATGACTCTTACCCGAACCACTTT<br>TTCGAAGATGTGAAAACCCTGGC<br>GATTGATGCGAAAGATAT<br>CTCTGCGCTGAAAACCACCATTG<br>ATTCTGAAAAACCGACCTACCTG<br>ATCATTCGTGGCCTGAGC<br>GGTAACGGTTCTCAGCTGAATGA<br>ACTGCAGCTGCCGGAAAGCGTTA<br>AAAAAGTTAGCCTGTAC<br>GGTGATTATACCGGCGTTAACGTT<br>GCGAAACAGATTTTCGCAAACGT<br>TGTGGAACTGGAATTCT | M<br>HHHHHHSSGLVPRGSHMTNLV<br>NQSGYALVASGRSGNLGFKLFS<br>TQSPSAEVKLKSLSLNDGSYQS<br>EIDLSGGANFREKFRNFANELS<br>EAITNSPKGLDRPVPKTEISGLI<br>KTGDNFITPSFKAGYYDHVAS<br>DG<br>SLLSYYQSTEYFNNRVLMPILQ<br>TTNGTLMANNRGYDDVFRQV<br>PSFSGWSNTKATTVSTSNNLTY<br>D<br>KWTYFAAKGSPLYDSYPNHFF<br>EDVKTLAIDAKDISALKTTIDS<br>EKPTYLIIRGLSGNGSQLNELQ<br>LPE<br>SVKKVSLYGDYTGVNVAKQIF<br>ANVVELEFYSTSKANSFGFNPL<br>VLGSKTNVIYDLFASKPFTHID<br>LTQ<br>VTLQNSDNSAIDANKLKQAVG<br>DIYNYRRFERQFQGYFAGGYI<br>DKYLVKNVNTNKDSDDDLVY<br>RSLK<br>ELNLHLEEAYREGDNTYYRVN<br>ENYYPGASIYENERASRDSEFQ<br>NEILKRAEQNGVTFDENIKRIT<br>AS<br>GKYSVQFQKLENDTDSSLERM<br>TKAVEGLVTVIGEEKFETVDIT<br>GVSSDTNEVKSLAKELKTNAL<br>GVK<br>LKLGSGHHHHHHHH |

| | | |
|---|---|---|
| | ACAGCACTAGCAAAGCGAACTC<br>CTTCGGTTTCAACCCGCTGGTGC<br>TGGGCTCTAAAACCAACG<br>TAATCTACGATCTCTTTGCGTCTA<br>AACCGTTTACCCACATCGATCTG<br>ACCCAGGTGACCCTGCA<br>GAACTCCGATAACTCTGCGATCG<br>ATGCTAACAAACTGAAACAGGCG<br>GTGGGCGATATCTACAAC<br>TATCGCCGCTTTGAACGTCAGTT<br>CCAGGGCTACTTCGCAGGCGGCT<br>ACATCGATAAATACCTGG<br>TGAAAAACGTAAACACCAACAA<br>AGATTCTGATGATGATCTGGTGTA<br>CCGTTCCCTGAAAGAACT<br>GAACCTGCACCTGGAAGAAGCT<br>TACCGTGAAGGTGATAACACCTA<br>CTATCGCGTTAACGAAAAC<br>TATTATCCGGGCGCTAGCATTTAC<br>GAAAACGAACGTGCAAGCCGCG<br>ATAGCGAATTCCAGAACG<br>AAATCCTGAAACGTGCGGAACA<br>GAACGGTGTTACCTTTGACGAAA<br>ACATCAAACGTATTACCGC<br>GAGCGGTAAATACTCTGTTCAGT<br>TCCAGAAACTGGAAAACGATACC<br>GATAGCTCCCTGGAACGT<br>ATGACCAAAGCGGTTGAAGGTCT<br>GGTTACCGTTATCGGTGAAGAAA<br>AATTCGAAACCGTGGATATCACC<br>GGCGTTAGCAGCGATACCAACGA<br>AGTTAAAAGCCTGGCAAAAGAA<br>CTGAAAACCAACG<br>CGCTGGGCGTTAAACTGAAACTG<br>GGTAGCGGCCACCACCACCACCA<br>TCACCACCACTAA | |
| FKBP-Nb-Nb-FRB | CATATGGGCGTTCAGGTTGAAAC<br>CATTTCTCCGGGTGATGGCCGTA<br>CCTTCCCGAAACGTGGTCA<br>GACCTGCGTTGTTCACTACACCG<br>GCATGCTGGAAGATGGTAAAAAA<br>TTCGATTCTAGCCGTGATCGTAAC<br>AAACCGTTTAAATTCATGCTGGG<br>TAAACAGGAAGTTATTCGTGGTT | MGVQVETISPGDGRTFPKRGQ<br>TCVVHYTGMLEDGKKFDSSR<br>DRNKPFKFMLGKQEVIRGWEE<br>GV<br>AQMSVGQRAKLTISPDYAYGA<br>TGHPGIIPPHATLVFDVELLKLE<br>GSGGSKGSSETGGSQVQLVES<br>GGGLV |

| | | |
|---|---|---|
| | GGGAAGAAGGCGTTGCACA<br>GATGAGCGTTGGTCAGCGTGCTA<br>AACTGACCATTAGCCCGGATTAC<br>GCATACGGTGCGACCGGTCA<br>CCCAGGTATTATCCCGCCGCACG<br>CGACCCTGGTTTTCGATGTTGAA<br>CTGCTGAAACTGGAAGGCAG<br>CGGTGGTAGCAAAGGCTCTTCTG<br>AAACCGGTGGCAGCCAGGTTCA<br>GCTGGTAGAATCTGGTGGTG<br>GTCTGGTTCAGGCTGGCGATAGC<br>CTGCGTCTGAGCTGCGTTGCGAG<br>CGGCCGTAGCCTGGACGGC<br>GCTACCATGCGTTGGTACCGTCA<br>GGCGCCGGGTAAAGAACGTGAA<br>TTCGTTGCGGGTATTTTCTGG<br>GATGAAATTGGTACCGAATATGCT<br>GATACCGCGAAAGGCCGTTTCAC<br>CATTTCTCGTGATAACGCGAA<br>AAACACCATTTACCTGCAGATGA<br>CCAACCTGCGTAGCGAAGATACC<br>GCGATGTACTACTGCAACGGT<br>CTGGTTTTCGGTGGCGAATACTG<br>GGGCCAGGGTACTCAGGTTACCG<br>TTTCTAGCGGCAGCGGTGGC<br>AGCAAAGGTTCCAGCGAAACCG<br>GTGGTTCTAAAGGCGGTGAAGGC<br>ACCAGCGGCGGTAAAGGTAG<br>CGGCCAGGTTCAGCTTGTTGAAT<br>CTGGTGGTGGTCTGGTGCAGGCT<br>GGTGATTCTCTGCGTCTGTC<br>TTGCGTTGCATCTGGCCGCTCTCT<br>GGATGGTGCGACCATGCGTTGGT<br>ATCGTCAGGCTCCGGGCAA<br>AGAACGTGAATTCGTTGCGGGTA<br>TCTTCTGGGATGAAATAGGTACT<br>GAATACGCGGATACTGCTAAAG<br>GCCGCTTCACCATTAGCCGTGAT<br>AACGCGAAAAACACCATTTATCT<br>GCAGATGACCAACCTGCGTAG<br>CGAGGACACCGCTATGTACTACT<br>GCAACGGCCTGGTTTTCGGTGGT<br>GAATACTGGGGCCAGGGTAC<br>CCAGGTTACCGTTAGCTCTAAAG<br>GTGGTGAAGGTACCTCTGGTGGT<br>AAAGGTAGCGGTTCTATTCTG | QAGDSLRLSCVASGRSLDGAT<br>MRWYRQAPGKEREFVAGIFW<br>DEIGTEYADTAKGRFTISRDNA<br>KNTIYL<br>QMTNLRSEDTAMYYCNGLVF<br>GGEYWGQGTQVTVSSGSGGS<br>KGSSETGGSKGGEGTSGGKGS<br>GQVQ<br>LVESGGGLVQAGDSLRLSCVAS<br>GRSLDGATMRWYRQAPGKER<br>EFVAGIFWDEIGTEYADTAKGR<br>FTISR<br>DNAKNTIYLQMTNLRSEDTAM<br>YYCNGLVFGGEYWGQGTQVT<br>VSSKGGEGTSGGKGSGSILWH<br>EMWHE<br>GLEEASRLYFGERNVKGMFEV<br>LEPLHAMMERGPQTLKETSFN<br>QAYGRDLMEAQEWCRKYMKS<br>GNVKD<br>LTQAWDLYYHVFRRISGSGHH<br>HHHHHH |

| | | |
|---|---|---|
| | TGGCACGAAATGTGGCACGAAG<br>GTTTGGAAGAAGCGAGCCGTCT<br>GTATTTCGGTGAACGTAACGTT<br>AAAGGTATGTTCGAAGTTCTGGA<br>ACCGCTGCACGCGATGATGGAAC<br>GTGGTCCGCAGACCCTGAAA<br>GAAACCTCTTTCAACCAGGCGTA<br>CGGTCGTGATCTGATGGAAGCGC<br>AGGAATGGTGCCGTAAATACA<br>TGAAAAGCGGTAACGTTAAAGAT<br>CTGACCCAGGCGTGGGATCTGTA<br>CTACCACGTTTTCCGTCGTATT<br>AGCGGTAGCGGCCATCACCACCA<br>TCACCACCACCACTAACTCGAG | |
| Nb-FKBP | CATATGCAGGTTCAGCTGGTTGA<br>AAGCGGTGGTGGCCTGGTTCAG<br>GCGGGTGATTCTCTGCGTCT<br>GTCTTGTGTTGCTTCTGGTCGTAG<br>CCTGGATGGTGCGACCATGCGTT<br>GGTACCGTCAGGCACCGGG<br>TAAAGAACGTGAATTCGTTGCTG<br>GTATCTTCTGGGATGAAATCGGTA<br>CCGAATACGCGGACACCGCG<br>AAAGGCCGTTTCACCATTAGCCG<br>TGATAACGCAAAAAACACCATCT<br>ACCTGCAGATGACCAACCTGC<br>GTAGCGAAGATACCGCGATGTAC<br>TACTGCAACGGCCTGGTTTTCGG<br>CGGTGAATACTGGGGTCAGG<br>GCACCCAGGTTACCGTTAGCTCT<br>GGCAGCGGTGGCAGCAAAGGCT<br>CTAGCGAAACCGGCGGCTCT<br>AAGGGCGGTGAAGGCACCAGCG<br>GTGGTAAAGGCAGCGGTGGTGTT<br>CAGGTTGAAACCATCTCTCC<br>GGGCGATGGCCGTACCTTCCCGA<br>AACGTGGCCAGACCTGCGTTGTT<br>CACTACACCGGTATGTTAGA<br>GGACGGTAAAAAATTTGATAGTA<br>GCCGTGATCGTAACAAACCGTTC<br>AAATTCATGCTGGGTAAACAGG<br>AAGTTATCCGTGGCTGGGAAGAA<br>GGTGTTGCGCAGATGAGCGTTGG<br>TCAGCGTGCGAAACTGACCA<br>TCAGCCCGGACTACGCGTACGGC | MQVQLVESGGGLVQAGDSLRL<br>SCVASGRSLDGATMRWYRQAP<br>GKEREFVAGIFWDEIGTEYADT<br>AK<br>GRFTISRDNAKNTIYLQMTNLR<br>SEDTAMYYCNGLVFGGEYWG<br>QGTQVTVSSGSGGSKGSSETG<br>GSKG<br>GEGTSGGKGSGGVQVETISPG<br>DGRTFPKRGQTCVVHYTGMLE<br>DGKKFDSSRDRNKPFKFMLGK<br>QEVI<br>RGWEEGVAQMSVGQRAKLTIS<br>PDYAYGATGHPGIIPPHATLVFD<br>VELLKLEGSGHHHHHHHH |

| | |
|---|---|
| | GCGACCGGCCATCCGGGCATCAT<br>CCCGCCACACGCTACCCTG<br>GTGTTCGACGTTGAACTGCTGAA<br>ACTGGAAGGTAGCGGCCATCACC<br>ACCATCACCACCACCACTAACTC<br>GAG |

**Supplementary Table 3**. Primer sequences used in this study

| # | Purpose | Strand | Sequence<br>(5’ → 3’) | Amplicon size (bp) | Accession no. |
|---|---|---|---|---|---|
| 1 | Detects lambda DNA in human plasma | Forward | GCAAGTATCGTTTCCACCGT | 100 | LC730321.1 |
| 2 | | Reverse | TTATAAGTCTAATGAAGACAA<br>ATCCC | | |
| 3 | Detects bacteriophage MS2 in human plasma | Forward | CGGCTGCTCGCGGATA | 65 | LC710217.1 |
| 4 | | Reverse | AACTTGCGTTCTCGAGCGAT | | |

**Supplementary Table 4.** INSIHGT+ and modules used to produce images shown in this study.

| | INSIHGT+ modules used / tested | | | | | |
|---|---|---|---|---|---|---|
| **Figure** | **pM** | **SSM** | **sugar** | **TriBO** | **HUPA** | **Aza** |
| 2c | Yes | | | | | |
| 3b-c, f, h | | Yes | | | | |
| 4c | | | Yes | | | |
| 5d-e | | | | Yes | | |
| 6f | | | | | Yes | |
| 7e | | | | Yes | | Yes |
| 7f | | | Yes | Yes | | Yes |
| 8a-d | | Yes | | Yes | | Yes |
| 8e-h | | | Yes | | | |

| | | | | | | |
|---|---|---|---|---|---|---|
| 8i | | | Yes | Yes | | Yes |
| Supp Fig 3 | Yes | | | | | |
| Supp Fig 7 | | | Yes | | | |
| Supp Fig 9 | | | | Yes | | |
| Supp Fig 13 | | | | Yes | | Yes |
| Supp Fig 14 | | | Yes | | | |
| Supp Fig 16 | | | Yes | | | |
| Supp Fig 17 | | | Yes | Yes | | Yes |
